# Allele-Selective Targeting of OXA1L Exploits Collateral Allelic Imbalance in Cancer

**DOI:** 10.64898/2026.12.18.775375

**Authors:** Om Patel, Jenny Vu, Wissarut Wijitrmektong, Adebola Akinrinade, Noelle Dagdagan, Zeyad Ameen, Junichiro Takaya, Jarrett R. Remsberg, J. C. Ducom, Christopher M. Joslyn, Scott C. Henderson, Kathryn R. Spencer, Enrique Saez, Kenji Sasaki, Christopher G. Parker, Benjamin F. Cravatt, Thomas W. Hanigan

## Abstract

Copy-number alterations at chr14q11–13 occur in over 15% of human cancers, resulting in collateral loss of heterozygosity or allelic imbalance of the essential mitochondrial insertase OXA1L. Using a common OXA1L polymorphism encoding a C-terminal serine repeat expansion (4S→5S), we demonstrate that allele-specific disruption exploits this imbalance to selectively kill cancer cells lacking the alternative allele while sparing diploid heterozygous cells. To translate this vulnerability, we identified allele-selective OXA1L (ASO) inhibitors that preferentially induce proteolysis of the 5S isoform, depleting select respiratory proteins and partially inhibiting oxidative phosphorylation. This residual respiration supports electron transport chain-coupled dihydroorotate dehydrogenase (DHODH) activity and enhanced de novo pyrimidine biosynthesis in 5S-expressing cells, a requirement for ASO-induced toxicity that results in disproportionate pyrimidine pool expansion, nuclear DNA damage and cell death. Conversely, increased reliance on pyrimidine salvage creates a reciprocal vulnerability to pyrimidine antimetabolites in both 4S-expressing cells and cells with acquired ASO resistance through amplification of the 4S allele. This extends to patient tumors, where 4S enrichment is associated with improved survival following pyrimidine antimetabolite treatment relative to other therapeutic classes. Together, these findings establish OXA1L as a pharmacologically actionable collateral vulnerability and suggest a precision therapeutic strategy for cancers harboring chr14q alterations.

## Main

*OXA1L* encodes an essential mitochondrial inner-membrane insertase that facilitates the assembly of oxidative phosphorylation complexes by inserting mitochondrially encoded proteins into the inner membrane^1,2^. Consistent with its role in mitochondrial function, biallelic loss-of-function mutations in OXA1L cause severe recessive mitochondrial disease, and large-scale CRISPR screens establish that OXA1L is conditionally essential for cancer cell fitness in the presence of pyruvate^3–5^. The OXA1L gene is located on the long arm of chromosome 14 (14q11), within a recurrently altered region of the cancer genome (**Fig. 1a**, **Supplementary Table 1**). Copy-number alterations spanning this locus occur in approximately 21% of tumors from The Cancer Genome Atlas (TCGA)^6^, and encompass established cancer drivers, including *NKX2-1* and *HIF1A*, as well as the candidate tumor suppressor *MIPOL1*^7-9^. In addition, the adjacent 14q11.2 region harbors the T-cell receptor α/δ (TCRα/δ) locus, which undergoes programmed recombination during T-cell development^10^ and is frequently involved in oncogenic rearrangements in T-cell malignancies^11^. Given its location within this recurrently altered chromosomal region, OXA1L undergoes collateral loss of heterozygosity (LOH) and allelic imbalance through deletion or amplification, without complete gene loss (**Fig. 1b,c**, **Supplementary Table 1**).

**Figure 1.**
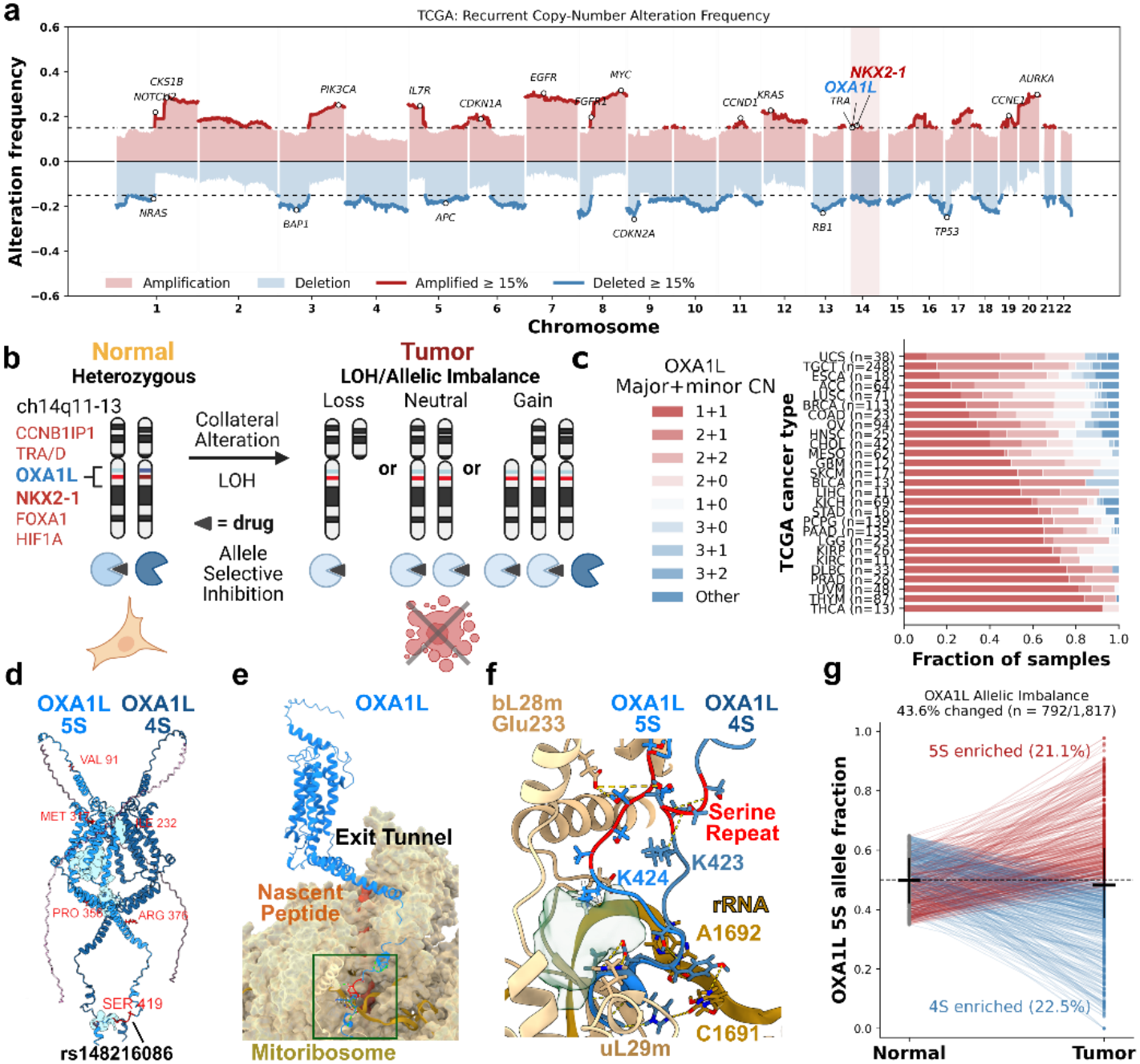
Collateral loss of heterozygosity at OXA1L creates an allele-specific cancer vulnerability. Analysis of cancer-associated copy-number alterations and structural differences between OXA1L isoforms identifies allelic imbalance as a potential vulnerability for selective therapeutic targeting. **a,** Recurrent copy-number alterations across TCGA cancer types identified using GISTIC analysis. Genomic loci altered in >15% of cancers are indicated. OXA1L is located on chromosome 14q11 adjacent to the oncogene NKX2-1. **b,** Schematic depicting collateral alteration of OXA1L with a neighboring cancer driver and the resulting allele-selective therapeutic strategy. Preferential targeting of the retained OXA1L allele reduces functional OXA1L below the threshold required for cancer-cell fitness while preserving OXA1L activity in heterozygous normal tissues. **c,** Fraction of tumors exhibiting the indicated OXA1L major- and minor-allele copy-number states across TCGA cancer types. **d,** AlphaFold-predicted OXA1L dimer containing the 4S (steel blue) and 5S (dodger blue) isoforms. Common coding single-nucleotide polymorphisms (SNPs) with potential therapeutic relevance are indicated. and predicted druggable clefts are highlighted in teal. **e,** Structure of OXA1L bound to the mitochondrial ribosome, highlighting the C-terminal serine repeat (red) and the region examined in greater detail in **f**. **f,** Close-up view of the OXA1L 4S and 5S conformations derived from molecular-dynamics simulations initiated from the cryo-EM structure. Serine-repeat region is shown in red and the adjacent cleft in green. The C-terminal helix (CTH) and neighboring interactions with bL28m, uL29m and mitochondrial rRNA are indicated. **g,** OXA1L 5S allele fraction in matched normal/tumor samples from TCGA. The proportions of tumors exhibiting 4S or 5S enrichment are indicated.

### A Common OXA1L Polymorphism Creates a Druggable Allelic Vulnerability

OXA1L harbors several common coding polymorphisms distributed throughout the protein (**Fig. 1d, Supplementary Table 2**), including an insertion/deletion (indel) polymorphism (rs148216086) within an AGC repeat that generates isoforms containing either four (4S) or five (5S) consecutive serine residues starting at Ser419 in the C-terminal tail (CTT), with a global population allele frequency (AF) of approximately 33% for the 5S variant^12^. Recent cryo-EM structures of 4S OXA1L bound to the mitoribosome (PDB 9S7D/E and 6ZM5)^13,14^ position OXA1L adjacent to the polypeptide exit tunnel and reveal extensive interactions between the CTT and the mitoribosome (**Fig. 1e**). The CTT contains well resolved (local resolution <4 Å) α-helical elements spanning residues 374–412 and a C-terminal helix (CTH; residues 425–433), separated by an unresolved linker containing the polymorphic serine repeat (residues 419–422 in the 4S isoform). Both the upstream α-helical elements and CTH form conserved interactions with ul24m, bL28m, uL29m and 16S mitochondrial rRNA, including polar contacts of Tyr428 and His431 with rRNA nucleotide C1691, Asp432 with bL28m Arg23, and Lys425 with uL29m Glu161. Together, these interactions form an extensive network that constrains the positioning of the CTT relative to the mitoribosome and places the polymorphic serine-repeat region adjacent to a predicted druggable cleft formed at the interface of the ribosome-bound CTH and bl28m (**Fig. 1f**, green).

We reasoned that expansion of this repeat could therefore alter the local conformational landscape adjacent to the cleft, generating structural distinctions that could enable the development of allele-selective small molecules. To test this, we generated matched 4S and 5S structural ensembles where the unresolved linker was reconstructed and conformationally sampled by molecular dynamics (**Fig. 1f**, **Extended Data Fig. 1a-c**, **Supplementary Table 2**). Unbiased analysis revealed that insertion of the fifth serine altered interactions between the CTT and mitoribosome, including contacts with bL28m residues Ile229 and Glu233 and the interaction between Lys424 (5S; Lys423 in 4S) and uL29m Glu161. Together, these changes produced distinct 4S- and 5S-dependent geometries within the adjacent predicted druggable cleft formed by the OXA1L CTT linker, CTH and mitoribosome (**Fig. 1f**, green). To assess the potential relevance of this structural alteration in cancer, we analyzed 5,175 matched tumor–normal patient pairs, focusing on those heterozygous for the OXA1L S419 indel in normal tissue, and identified substantial changes in allelic balance (|ΔAF| ≥ 0.10) in 43.6% of 1,817 heterozygous cases, with enrichment of the 4S and 5S alleles in 22.5% and 21.1%, respectively (**Fig. 1g**). This bidirectional loss of allelic balance creates a potential therapeutic window for selectively targeting the enriched *OXA1L* allele in tumors while preserving function of the untargeted allele in heterozygous normal cells (**Fig. 1b**).

### Allele-Selective OXA1L Disruption Exploits Loss of Heterozygosity in Cancer Cells

To determine whether allele-selective disruption of OXA1L preferentially eliminates cancer cells with allelic imbalance at the S419 indel, we developed an allele-specific CRISPR–Cas9 competition assay (**Fig. 2**; **Extended Data Fig. 2a–f**). Taking advantage of two protospacer-adjacent motifs (PAMs) immediately upstream of the S419 indel, we designed gRNAs spanning either four or five AGC repeats to selectively target the OXA1L 4S or 5S allele, respectively (**Fig. 2a**, Allele specific). As controls, gRNAs initiating upstream and spanning fewer than four AGC repeats were designed to target both alleles (Biallelic), intergenic gRNAs targeting a noncoding region upstream of OXA1L controlled for chr14 copy number-dependent effects^15^ while gRNAs targeting PCNA and AAVS1 served as pan-essential and non-essential controls, respectively. We first validated allele-selective editing in a heterozygous 4S/5S cell line using a neighboring single-nucleotide variant in phase with the S419 indel (**Extended Data Fig. 2a,b**), allowing edited reads to be assigned to either allele. After three days, biallelic gRNAs produced comparable editing of both alleles (∼12% of total reads each), whereas 4S- and 5S-specific gRNAs selectively edited their respective target alleles (∼23% of total reads), with minimal editing of the opposite allele (**Fig. 2b,c**). Consistent with this selectivity, immunoblotting after extended antibiotic selection with an antibody recognizing both OXA1L isoforms detected two bands in control cells, whereas the 4S- and 5S-specific gRNAs selectively depleted the upper and lower bands, respectively (**Fig. 2d**, **Extended Data Fig. 2b-d**). We then assessed the fitness consequences of allele-selective OXA1L disruption by co-transducing Cas9-expressing 4S/4S, 4S/5S, and 5S/5S cell lines with individual experimental gRNAs expressing GFP and the intergenic control gRNA expressing mCherry (**Fig. 2e**). Cells were monitored by fluorescence imaging for 15 days (**Fig. 2f**, **Extended Data Fig. 2e**), and relative fitness was quantified as the area under the curve (AUC) of the GFP/mCherry ratio normalized to day 3 post-transduction (**Fig. 2g**).

**Figure 2.**
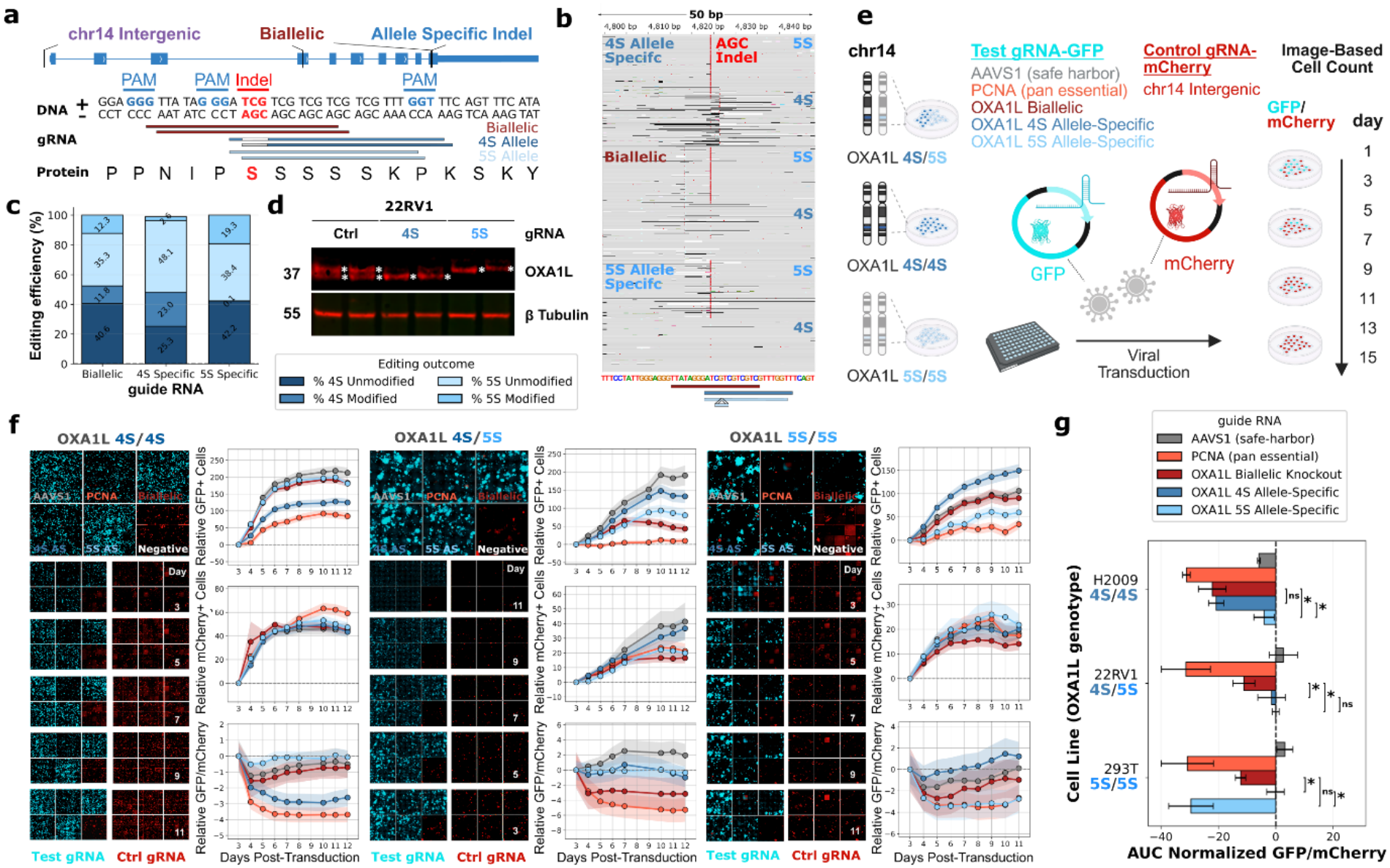
Allele-selective OXA1L knockout validates collateral genetic vulnerability in cancer. Allele-selective CRISPR–Cas9 editing and competitive fitness assays demonstrate that OXA1L allelic composition determines susceptibility to genetic disruption. **a**, Design of biallelic and allele-selective OXA1L gRNAs targeting the polymorphic C-terminal AGC repeat. Allele-selective gRNAs span four (4S) or five (5S) repeats, whereas biallelic gRNAs target shared sequences. **b**, Amplicon sequencing three days after transduction with biallelic, 4S-selective or 5S-selective gRNAs. Alleles were assigned using a neighboring phased single-nucleotide variant. **c**, Quantification of allele-specific editing from amplicon sequencing. **d**, Representative OXA1L immunoblot following control or allele-selective gRNA transduction, showing selective depletion of the lower (4S) or upper (5S) band. **e**, Competitive fitness assay schematic. Cas9-expressing cells received experimental GFP-labelled and intergenic control mCherry-labelled gRNAs; PCNA and AAVS1 served as essential and non-essential controls, respectively. **f**, Representative longitudinal fluorescence images of GFP- and mCherry-expressing populations. **g**, Relative fitness across OXA1L 4S/4S, 4S/5S, and 5S/5S genotypes. GFP/mCherry ratios were normalized to day 3 post-transduction and monitored for 14 days; relative fitness was quantified as the area under the curve (AUC). Data are shown as mean ± SD from three independent biological experiments. Statistical significance was assessed using two-sided Welch’s t-tests for pairwise comparisons among biallelic, 4S-selective, and 5S-selective OXA1L gRNAs within each cell line. ****P < 0.0001, ***P < 0.001, **P < 0.01, *P < 0.05; ns, P ≥ 0.05

As expected, PCNA disruption was strongly toxic across all cell lines, whereas AAVS1 targeting had little effect. Biallelic OXA1L disruption reduced fitness across genotypes, although to a lesser extent than PCNA. In contrast, cells lacking the targeted allele or retaining a balanced, diploid heterozygous OXA1L genotype were largely insensitive to the corresponding allele-selective gRNA, demonstrating that selective loss of fitness depends on the absence of a functional alternative allele. Together, these results establish that OXA1L allelic imbalance creates a vulnerability that can be exploited through selective disruption of the enriched allele.

### Identification of Small Molecules Targeting OXA1L Through Isoform Specific Proteolysis

To translate this vulnerability into a pharmacologically tractable strategy, we evaluated a library of 260 fully functionalized small molecule probes comprised of a drug-like fragment appended with a photoreactive diazirine for UV-induced covalent crosslinking and an alkyne handle for click chemistry-enabled enrichment and target identification^16–20^. Based on its preferential reduction of viability in the NSCLC cell lines H2122 (*OXA1L* 5S AF = 0.50) over H1975 (4S-homozygous) following treatment with 10 µM compound for 12 h (**Extended Data Fig. 3a,b**), we selected BMT174819 (hereafter ASO1; **Fig. 3a**) for further investigation. When rescreened alongside two additional active probes, ASO1 retained 5S-selective growth-rate inhibition across five cell lines in an orthogonal 72-h cell-count assay (mean IC₅₀, 325.5 nM; **Extended Data Fig. 3c**; **Supplementary Table 3**). We subsequently conducted a mass spectrometry based chemical proteomic analysis of its direct targets in H460 cells (*OXA1L* 5S AF = 0.77) in comparison to three structurally diverse inactive controls (≤5% change in viability across cell lines; **Extended Data Fig. 3a-c, Supplementary Table 4**)^16^. Of 2,516 identified proteins, OXA1L was among 59 selectively enriched by ASO1 (1 µM, P < 0.0169; **Fig. 3b**), with enrichment detectable at concentrations as low as 100 nM (**Extended Data Fig. 3d-e**). Gel-based visualization of ASO1-labeled proteins confirmed concentration-dependent labeling of ∼48- and ∼40-kDa bands, consistent with the molecular weights of full-length and mature mitochondrial OXA1L, respectively, beginning near the cellular IC₅₀, which were lost following CRISPR–Cas9-mediated biallelic OXA1L knockout (**Fig. 3c, Extended Data Fig. 2d, Extended Data Fig. 3f-j**). Building on the ASO1 scaffold, we optimized potency, allele selectivity and physiochemical properties (**Extended Data Fig. 3f,g, Supplementary Table 3**). Rescreening for growth-rate inhibition across 4S- and 5S-expressing cell lines identified the potent, 5S-selective ASO2 (H460 GC₅₀ = 34.3 nM; 292-fold selectivity over H2009), inactive control ASO3 (H460 GC₅₀ = 18.5 µM), and non-selective ASO4 (H460 GC₅₀ = 37.4 nM; 2.2-fold selectivity; **Fig. 3a, Extended Data Fig. 3g**). Photolabeling experiments confirmed OXA1L engagement by ASO2, which dose-dependently competed the 48-kDa ASO1 labeled band while concomitantly increasing labeling of the 37-kDa species, effects not observed with inactive analogues (**Extended Data Fig. 3i**). Further analysis of ASO1 labeling in H460 cells ectopically expressing 4S, 5S, or control OXA1L constructs established preferential engagement of the 5S isoform by ASO2 (**Extended Data Fig. 3i–j**, **Extended Data Fig. 4a**), consistent with ensemble docking predictions of favorable ASO2 binding to a conformation observed exclusively in 5S molecular dynamics simulations (**Extended Data Fig. 1j**).

**Figure 3.**
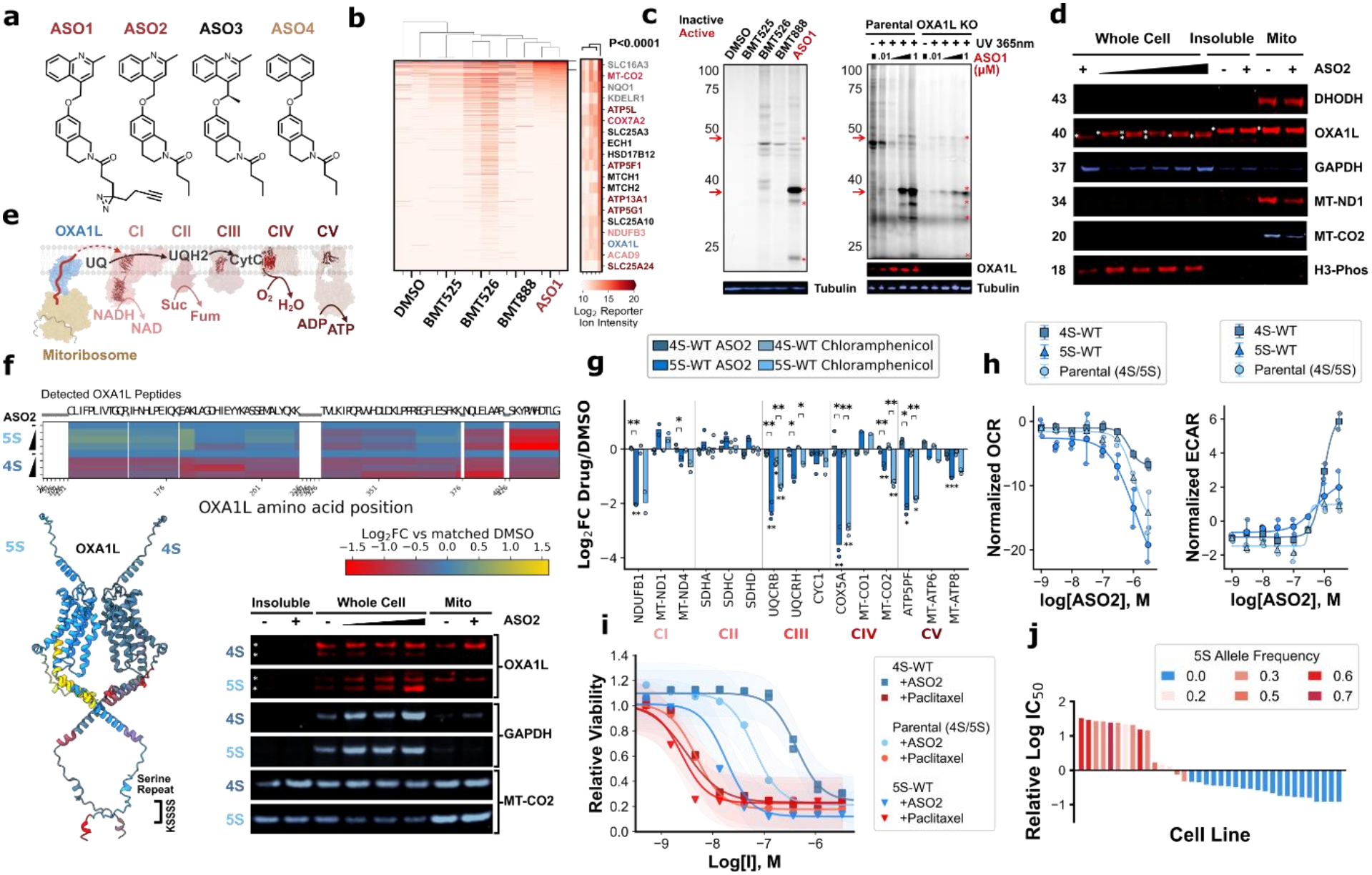
Small molecules targeting OXA1L induce allele selective proteolysis. Small-molecule targeting of OXA1L induces allele-selective proteolysis, impairs mitochondrial respiration and preferentially reduces viability in 5S-expressing cancer cells. **a,** Structures of the photoreactive OXA1L probe ASO1 (BMT-819), active analogue ASO2 and inactive control analogues. **b,** Heatmap of TMT-based quantitative proteomic analysis of proteins enriched by ASO1 relative to inactive control probes. Significantly enriched proteins (P < 0.0001) are indicated. **c,** Representative in-gel fluorescence analysis of H460 cells photolabelled with ASO1 or inactive probes (1 µM), ASO1 concentrations (0.04–10 µM), or ASO1 in parental and OXA1L-KO cells (n = 4–6 biological replicates). Red arrows indicate ASO1-specific, dose-dependent labeling. **d,** Subcellular fractionation and immunoblot analysis following ASO2 treatment (0.05–1 µM, 1 h). Asterisks indicate OXA1L proteolytic products. **e,** Schematic of OXA1L-mediated insertion of mitochondrially encoded OXPHOS subunits. **f,** Peptide-resolved OXA1L proteolysis following ASO2 treatment (0.05–1 µM, 1 h), mapped onto the OXA1L structure, with corresponding immunoblots of indicated subcellular fractions. **g,** Respiratory-chain protein abundance in 4S-WT and 5S-WT cells following ASO2 and chloramphenicol treatment. **h,** ASO2 dose-dependent changes in oxygen consumption rate (OCR) and extracellular acidification rate (ECAR), normalized to DMSO controls. **i,** ASO2 and paclitaxel dose–response curves in isogenic and parental cells. **j,** ASO2 logIC50 across cancer cell lines, colored by OXA1L 5S allele abundance. Unless indicated otherwise, n ≥ 3 independent biological replicates. Statistical significance: *P < 0.05, **P < 0.01, ***P < 0.001, ****P < 0.0001; ns P>0.05.

To investigate the molecular consequences of ASO2 engagement, we analyzed OXA1L and its substrates in whole-cell lysates and enriched mitochondria from H460 cells treated with ASO2 (**Fig. 3d,e**). Using antibodies recognizing both isoforms, we observed dose-dependent OXA1L proteolysis, characterized by accumulation of a lower-molecular-weight species that was suppressed by the metalloprotease inhibitor 1,10-phenanthroline. This processing coincided with depletion of mitochondrial OXA1L and the respiratory-chain proteins MT-CO2 and MT-ND1, accompanied by increased GAPDH and phosphorylated histone H3 levels (**Fig. 3d**; **Extended Data Fig. 4c**). To establish whether ASO-induced OXA1L proteolysis was selective for the 4S or 5S isoform, we generated isogenic H460 OXA1L knockout cells complemented with either isoform (4S-WT and 5S-WT), alongside additional controls incorporating common missense polymorphisms or variants lacking the C-terminal tail (**Extended Data Fig. 2c,d, Extended Data Fig. 4a–c**). Peptide-resolved mass spectrometry revealed distinct responses between the engineered cell lines following ASO2 treatment (**Fig. 3f, Supplementary Table 5**). Mapping these changes onto structural models of the two OXA1L variants localized the differential response to the C-terminal region immediately following the polymorphic serine repeat, where peptide abundance decreased 2.3-fold more in 5S-WT cells than in 4S-WT cells. These findings were corroborated by immunoblotting, which revealed dose-dependent and phenanthroline-sensitive proteolytic processing of OXA1L in 5S-WT but not 4S-WT cells (**Fig. 3f, Extended data Fig. 4c**). Together, these experiments demonstrate that ASO2 engagement preferentially induces C-terminal proteolysis of the OXA1L 5S isoform.

To determine how OXA1L proteolysis impacts OXA1L-dependent protein biogenesis, we profiled transcript and protein abundance in 4S-WT and 5S-WT cells following treatment with ASO2 or the mitochondrial ribosome inhibitor chloramphenicol^21,22^. ASO2 induced a dose-dependent reduction in mitochondrially encoded transcripts and selectively depleted a subset of respiratory-chain proteins from complexes I, III, IV and V, including the established OXA1L substrates MT-CO2 and MT-ATP8, in 5S-WT but not 4S-WT cells, to an extent comparable to chloramphenicol (**Fig. 3g; Extended Data Fig. 4d–f, Supplementary Table 5**). In addition to depleting mitochondrial proteins, ASO2 acutely inhibited respiration, dose-dependently reducing OCR by 45% in 5S-WT cells (IC₅₀ = 0.324 µM) while minimally affecting 4S-WT cells, with compensatory increases in glycolysis observed in both cell lines (**Fig. 3h; Extended Data Fig. 4g,h**). Biochemical analysis of individual respiratory complexes in purified mitochondria from 5S-WT cells confirmed that ASO2 reduced the activity of complexes I and IV, while increasing complex III activity without affecting complex II (**Extended Data Fig. 4i**). Despite inhibition of mitochondrial respiration, membrane potential was maintained following ASO2 treatment, with TMRE fluorescence increasing 1.2-fold in 5S-WT cells (**Extended Data Fig. 4g**).

### OXA1L Allelic Balance Determines ASO2 Sensitivity and Acquired Resistance

To establish the relationship between allele-selective OXA1L inhibition and ASO2 sensitivity, we compared growth inhibition and cell viability in the isogenic 4S-WT and 5S-WT H460 cells. Relative to parental cells, 5S-WT cells exhibited a fivefold increase in ASO2 potency, whereas 4S-WT cells exhibited a comparable decrease, with no corresponding differences in sensitivity to the non-selective cytotoxic microtubule inhibitor paclitaxel (**Fig. 3i, Supplementary Table 3**). To determine whether this differential sensitivity extended beyond the isogenic models, we profiled ASO2 across 47 cancer cell lines from lung, breast, prostate and colorectal tissues using ATP-based viability and growth-rate measurements (**Fig. 3j; Extended Data Fig. 5a, Supplementary Table 3**). Similar to the isogenic models, ASO2 potency correlated strongly with OXA1L 5S allelic fraction (Pearson r = −0.67, P = 1.73 × 10⁻⁷, n = 36) and 5S peptide abundance (r = −0.78, P = 0.0094, n = 10), but not total OXA1L protein or RNA (n = 10, **Extended Data Fig. 5b–g**), whereas paclitaxel sensitivity showed no association (P = 0.952; **Extended Data Fig. 5h**). Importantly, the correlation persisted after excluding 5S-negative cell lines (r = −0.73, P = 0.000854, n = 17), supporting a quantitative relationship between 5S allele fraction and potency rather than presence of the 5S allele alone. In addition, maximal ASO2 efficacy also correlated with 5S allele fraction among 5S-positive cell lines (GRmax; r = −0.67, P = 0.00323, n = 17), with 5S-enriched cells (AF >0.5) exhibiting net cell loss (GR = −0.25) at approximately 206 nM ASO2, whereas cells with AF ≤0.5 maintained positive growth rates (GR >0) at concentrations up to 10 µM (Mann–Whitney P = 0.00438), providing a >48-fold functional selectivity window. Together, these findings identify OXA1L allelic balance as a determinant of ASO2 sensitivity, highlighting a potential therapeutic window for selectively targeting the 21.1% of OXA1L-heterozygous cancers exhibiting tumor-specific 5S allelic enrichment.

Having established that enrichment of the 5S OXA1L allele determines ASO2 sensitivity, we next investigated whether shifts in allelic balance could confer acquired resistance. To test this hypothesis, we barcoded three sensitive cell lines, continuously exposed them to 150 nM ASO2, and isolated 10-40 resistant clones from each population (**Extended Data Fig. 6a,b**). Resistance was specific to ASO2 rather than paclitaxel and was greatest in H460 cells (mean IC_50_, 0.44 µM versus 0.035 µM parental, **Extended Data Fig. 6b**). Whole-genome sequencing of ten independently derived H460 clones revealed recurrent genetic alterations associated with resistance. Seven clones acquired increased copy number at the *OXA1L* locus (mean log2 copy-number change, 0.551), validated by fluorescence *in situ* hybridization, with amplification selectively increasing the 4S allele relative to the ASO2-sensitive 5S allele (**Extended Data Fig. 6c-e; Supplementary Table 4**). Analysis of repeat-spanning sequencing reads revealed an average 2.48-fold enrichment of the 4S allele relative to the 5S allele in nine of the resistant clones compared with those derived from parental H460 cells, with five clones remaining significant after multiple-testing correction (Benjamini–Hochberg FDR < 0.05). Resistant clones lacking this alteration instead recurrently acquired a T31M substitution in the OXA1L substrate MT-CO1^1^, affecting a conserved threonine within the hydrogen-bonding network of the D proton-conducting channel interacting with heme *a₃* (**Extended Data Fig. 6e**)^23^. Notably, neither MT-CO1 nor any other proteins harboring recurrent coding mutations across resistant clones were identified in ASO1 enrichment experiments. (**Supplementary Table 4**). Thus, acquired ASO2 resistance converged on enrichment of the *OXA1L* 4S allele or mutation of the OXA1L substrate MT-CO1, providing independent genetic support for the allele-selective mechanism of ASO2.

### Residual Respiration Drives Allele-Selective OXA1L Cytotoxicity

After demonstrating that OXA1L allelic balance determines ASO2 sensitivity and acquired resistance, we next investigated how ASO2-induced mitochondrial dysfunction contributes to cytotoxicity. Given that ASO2 reduced but did not abolish respiration, we examined the metabolic substrates supporting residual respiratory activity and found that ASO2 preferentially reduced glutamine-dependent respiration, whereas approximately 80% of baseline OCR was maintained in the presence of pyruvate (**Fig. 4a,b; Extended Data Fig. 4j**). As ASO2 inhibited glutamine but not pyruvate oxidation, we next tested whether residual respiratory activity was required for toxicity. Consistent with toxicity arising from partial rather than complete respiratory inhibition, pyruvate supplementation significantly enhanced the loss of fitness following allele-selective OXA1L disruption and increased ASO2 efficacy approximately twofold in 5S-WT cells (**Extended Data Fig. 7a,b**). Given the requirement for residual respiratory activity, we next examined metabolic pathways coupled to mitochondrial electron transport. *De novo* pyrimidine biosynthesis through dihydroorotate dehydrogenase (DHODH) transfers electrons to the respiratory chain in the inner mitochondrial membrane through ubiquinone during oxidation of dihydroorotate (DHO)^24^. Because glutamine serves as a substrate for CAD-mediated DHO synthesis, inhibition of glutamine oxidation could redirect glutamine toward *de novo* pyrimidine biosynthesis (**Fig. 4a**)^25^. In line with reduced *de novo* pyrimidine biosynthesis in 4S-WT cells, DHODH and subunits of respiratory complexes III and IV, but not complex I, were downregulated relative to 5S-WT cells (**Extended Data Fig. 4j**).

**Figure 4.**
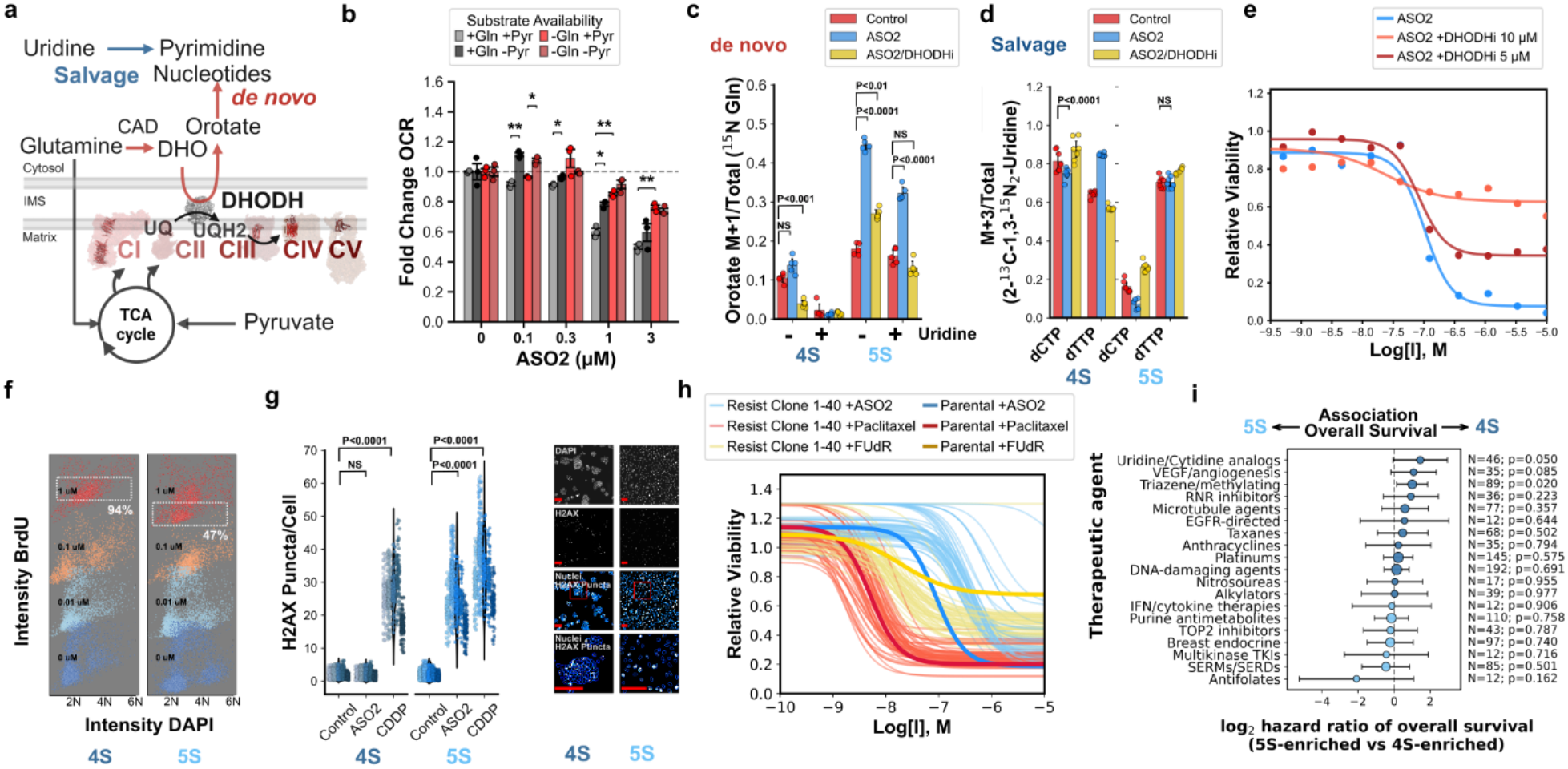
OXA1L loss of heterozygosity exposes a reciprocal vulnerability in pyrimidine metabolism. Allele-dependent differences in pyrimidine metabolism underlie reciprocal sensitivity to OXA1L inhibition and pyrimidine-directed therapies. **a,** Schematic of glutamine oxidation, de novo pyrimidine biosynthesis, DHODH coupling to mitochondrial respiration and uridine salvage. **b,** changes in ECAR 10 min after treatment with the indicated concentrations of ASO2 or control in H460 cells cultured in the presence or absence of glutamine and pyruvate. Values are expressed relative to basal mitochondrial OCR or basal ECAR and show three technical replicates from n = 6 biological replicates per cell line. Individual cell lines are separated along the x axis and distinguished by color. **d,** Pyrimidine salvage assessed by incorporation of 2-¹³C-1,3-¹⁵N₂-uridine into downstream metabolites following the indicated treatments. **e,** ASO2 dose–response curves in H460 cells with or without DHODHi. **f,** Cell-cycle analysis by BrdU incorporation and DAPI intensity following ASO2 treatment. Percentages of BrdU-positive S-phase cells are indicated (n = 6 biological replicates). **g,** Representative images and quantification of γH2AX puncta per cell following ASO2 or CDDP treatment. **h**, Viability of ASO2-resistant clones following 72-h treatment with ASO2 (blue), FUdR (gold) or paclitaxel (red). Bold lines indicate parental H460 dose–response curves. **i,** Association of OXA1L allelic imbalance with overall survival across treatment families in TCGA. Families are ordered by log₂ hazard ratio comparing 4S- and 5S-enriched tumors; patient numbers and log-rank P values are indicated. Unless stated otherwise, n ≥ 3 independent biological replicates. Experimental comparisons used Student’s t-test or one-way ANOVA with Tukey’s multiple-comparisons test. Statistical significance: *P < 0.05, **P < 0.01, ***P < 0.001, ****P < 0.0001; ns P>0.05.

To assess DHODH-dependent pyrimidine synthesis, we performed isotope tracing with ¹⁵N-glutamine and found that steady-state incorporation of glutamine-derived amide nitrogen into orotate was approximately twofold higher in cell lines expressing the 5S versus 4S OXA1L isoform (**Fig. 4c; Extended Data Fig. 7e; Supplementary Table 6**). ASO2 further increased glutamine-labeled orotate within 3 h, an effect prevented by DHODH inhibition. Strikingly, this increase persisted despite supplementation with exogenous uridine, which normally suppresses *de novo* pyrimidine biosynthesis through UTP-mediated feedback inhibition of CAD^26^, and ASO2 treatment led to a selective expansion in the total abundance of pyrimidine triphosphates across OXA1L 5S expressing cell lines in the presence of exogenous uridine (**Supplementary Table 6**). Importantly, pyrimidine expansion occurred without a consequent increase in purine abundance, leading to an imbalance in the pyrimidine to purine nucleotide ratio conducive of genomic instability (**Extended Data Fig. 7f)**^27^. Contrastingly, uridine supplementation decreased the relative abundance of glutamine labeled orotate (M+1) across OXA1L 4S expressing cell lines (**Fig. 4c**). To quantify the rate of pyrimidine salvage relative to *de novo* biosynthesis, we followed the incorporation of 2-^13^C-1,3-^15^N_2_-uridine into pyrimidine nucleotides under the same conditions (**Fig. 4d**, **Supplementary Table 6**). As opposed to 5S expressing cell lines, ASO2 treatment selectively increased the relative M+3 isotopologue abundance of pyrimidine triphosphates relative to the total pool in cells expressing the 4S isoform. Taken together, these experiments demonstrate that ASO2 treatment leads to an expansion of pyrimidine nucleotides through DHODH, and selective imbalance in pyrimidine to purine nucleotide pools in 5S expressing cell lines, while 4S cells preferentially increase pyrimidine salvage.

In line with the functional requirement for the *de novo* pathway in ASO2-dependent toxicity, pharmacological inhibition of DHODH rescued ASO2-induced loss of viability across the ASO2 dose-response range (**Fig. 4e**). As nucleotide pool imbalance can compromise DNA replication fidelity, we examined cell cycle progression and DNA damage after ASO2 treatment. In 4S-expressing cell lines, ASO2 induced G1 accumulation at lower concentrations and late S-phase arrest at intermediate concentrations (**Fig. 4f**). Despite S-phase arrest, these cells maintained incorporation of the thymidine analogue 5-bromo-2′-deoxyuridine (BrdU), consistent with continued DNA synthesis through pyrimidine salvage. In contrast, approximately 50% of 5S-expressing cells accumulated in S phase with markedly reduced BrdU incorporation (**Fig. 4f**). To determine whether the alterations in nucleotide metabolism and S-phase progression were accompanied by DNA damage, we quantified γH2AX puncta following ASO2 treatment^28^. ASO2 selectively increased γH2AX puncta in 5S-expressing cells after 12–24 h, whereas cisplatin induced comparable increases in γH2AX puncta in both 4S- and 5S-expressing cells (**Fig. 4g**), demonstrating that the allele-dependent DNA damage response was specific to OXA1L inhibition. ASO2-induced de novo pyrimidine biosynthesis therefore reduces viability in 5S-expressing cells by promoting nucleotide pool imbalance, accompanied by S-phase accumulation and increased DNA damage.

### Allele-Selective OXA1L Inhibition Exposes a Reciprocal Pyrimidine Vulnerability

Based on the differences in pyrimidine metabolism associated with OXA1L 4S/5S allelic enrichment, we next investigated whether acquired resistance to ASO2 creates a reciprocal vulnerability to pyrimidine antimetabolites. Among cells with acquired ASO2 resistance, 37 of 50 clones exhibited collateral sensitivity to floxuridine (FUdR, **Fig. 4h**). This differential sensitivity was recapitulated in isogenic cells, where FUdR reduced viability by 70% in 4S-WT cells compared with 30% in 5S-WT cells (**Extended Data Fig. 7c**). Moreover, ASO2 and FUdR potencies were inversely correlated across the broader panel of 47 cancer cell lines (Pearson r = −0.69, P = 3 × 10⁻⁶), whereas ASO2 and paclitaxel potencies showed no association (r = 0.006, P = 0.97; **Extended Data Fig. 7d; Supplementary Table 3**). Together, these findings establish reciprocal sensitivity to OXA1L inhibition and pyrimidine antimetabolites across isogenic models, acquired resistance clones and genetically diverse cancer cell lines. To determine whether this reciprocal vulnerability extends to patients, we compared overall survival in TCGA patient cohorts stratified by tumor *OXA1L* allelic enrichment following treatment with different therapeutic drug families. Kaplan–Meier analysis revealed opposing treatment-associated survival outcomes, with 4S-enriched tumors exhibiting improved survival following treatment with uridine/cytidine antimetabolites and DNA-methylating agents, whereas SERMs/SERDs and antifolates were associated with improved survival in patients with 5S-enriched tumors (**Fig. 4i; Extended Data Fig. 7i–k; Supplementary Table 7**). In contrast, taxane- and platinum-based therapies showed no significant survival differences between allelic groups, consistent with the non-selective responses to paclitaxel and cisplatin observed in cancer cell models (**Fig. 4g,h**). These clinical associations reinforce the reciprocal therapeutic vulnerabilities identified in cancer cell models and support *OXA1L* allelic imbalance as a potential predictive biomarker of treatment response.

Collectively, this work establishes OXA1L allelic imbalance as a therapeutically actionable vulnerability that can be exploited through allele-selective inhibition or pyrimidine-antimetabolites. Importantly, ASO compounds preferentially suppress glutamine-supported respiration while preserving residual mitochondrial function and DHODH-dependent *de novo* pyrimidine biosynthesis, potentially avoiding the toxicity associated with complete OXPHOS inhibition observed in clinical trials^29,30^. In 5S-expressing cells, increased glutamine-derived nitrogen incorporation into pyrimidines and reduced uridine salvage contribute to nucleotide pool imbalance, S-phase accumulation and DNA damage, whereas 4S-expressing cells preferentially increase pyrimidine salvage and restrict cell-cycle progression. These divergent metabolic responses create reciprocal therapeutic vulnerabilities, with 5S-enriched cells sensitive to OXA1L inhibition and 4S-enriched cells preferentially sensitive to pyrimidine antimetabolites. The collateral sensitivity of ASO2-resistant cells to pyrimidine-directed therapies further highlights opportunities to overcome acquired resistance.

## Data availability

Controlled-access whole-genome and whole-exome sequencing data from The Cancer Genome Atlas (TCGA) were obtained through the NIH database of Genotypes and Phenotypes (dbGaP; accession phs000178.v11.p8). These data are subject to controlled-access restrictions and are not publicly redistributed. Qualified researchers may request access through dbGaP in accordance with NIH data access procedures and applicable data use limitations. The raw mass spectrometry data generated in this study have been deposited in the MassIVE repository under accession number MSV000089626 (https://massive.ucsd.edu). Sequencing data have been deposited in the NCBI Sequence Read Archive (SRA) under BioProject accession numbers PRJNA722279 and PRJNA847958 (https://www.ncbi.nlm.nih.gov/bioproject/). All underlying data supporting the figures presented in this study, including raw imaging data, are publicly available through the Hanigan Lab GitHub repository (https://github.com/hanigan-lab/Data-and-Code-for-Allele-Selective-Targeting-of-OXA1L-2026). All other data supporting the findings of this study are available within the Article, Extended Data and Supplementary Information, or from the corresponding author upon reasonable request.

## Ethics Statement

Analysis of human genomic data was conducted using previously collected, controlled-access TCGA sequencing data obtained through dbGaP. The study was reviewed by the University of Houston Institutional Review Board (protocol BL2-015-24) and conducted in accordance with applicable institutional requirements and NIH Genomic Data Sharing policies.

## Code availability

Custom code and data used for processing, statistical analysis and figure generation is publicly available through the Hanigan Lab GitHub repositories (https://github.com/hanigan-lab/Data-and-Code-for-Allele-Selective-Targeting-of-OXA1L-2026).

## Funding

This work was supported by the University of Houston National Research University Fund (NRUF) through a Seed Grant awarded to T.W.H. (Award No. 000192006).

## Acknowledgements

We thank Verena Albert for providing training and technical assistance with Seahorse extracellular flux analysis and for contributing to the optimization of mitochondrial respiration assays across cell lines with varying levels of OXA1L expression during the early stages of this study.

## Author contributions

T.W.H. and B.F.C. conceived the study. T.W.H. designed and supervised the research, performed experiments, analyzed data and wrote the manuscript. O.P., J.V., W.W., N.D. and Z.A. performed experiments and analyzed data. N.D., J.T., H.L., J.R.R., V.A., J.C.D., C.M.J., S.C.H., K.S.S., S.B., M.A.D., K.M., E.S., K.S. and C.G.P. contributed to experimental research, methodology or data analysis. All authors reviewed and approved the manuscript.

## Competing interests

B.F.C. and C.G.P. are named inventors on a patent covering the fully functionalized fragment (FFF) probe technology used in this study. The remaining authors declare no competing interests.

**Correspondence and requests for materials** should be addressed to Thomas W. Hanigan.

---

**Extended Data Figure 1.**
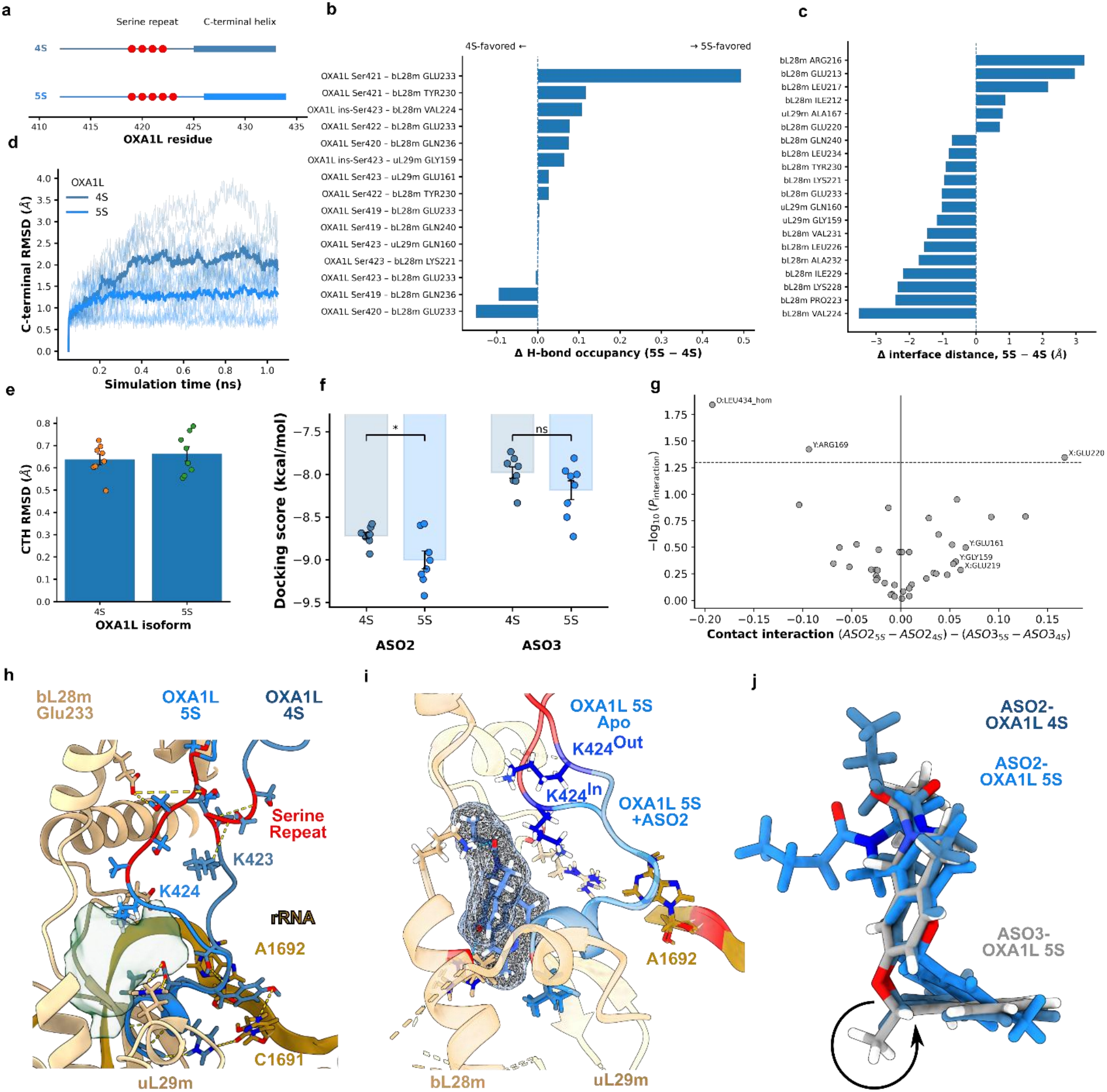
Molecular dynamics and ensemble docking reveal isoform-dependent remodeling of the OXA1L–mitoribosome interface and ASO2-binding cleft. a, Structural models of the OXA1L 4S and 5S isoforms highlighting the polymorphic C-terminal serine repeat and adjacent C-terminal helix (CTH). The additional serine in the 5S isoform alters the register of residues connecting the serine repeat to the CTH. **b,** Difference in hydrogen-bond occupancy between the 5S and 4S OXA1L molecular-dynamics (MD) ensembles (Δ occupancy, 5S − 4S) for interactions involving residues within the OXA1L C-terminal region and adjacent mitoribosomal proteins. Positive values indicate interactions preferentially occupied in the 5S ensemble and negative values indicate interactions preferentially occupied in the 4S ensemble. Remodeling of the serine-repeat interaction with bL28m Glu233 includes loss of the 4S Ser420–Glu233 interaction and formation of a 5S Ser421–Glu233 interaction. **c,** Differences in OXA1L–mitoribosome interface distances between the 5S and 4S MD ensembles (Δ distance, 5S − 4S), revealing isoform-dependent rearrangement of contacts between the OXA1L C-terminal region and the mitoribosome. **d,** Root-mean-square deviation (RMSD) of the OXA1L C-terminal tail during MD simulations of the 4S and 5S OXA1L–mitoribosome complexes, plotted as a function of simulation time. **e,** RMSD of the OXA1L C-terminal helix (CTH) during MD simulations of the 4S and 5S isoforms, demonstrating structural stability of the helix in both isoforms. **f,** Ensemble-docking scores for the active compound ASO2 and inactive analogue ASO3 docked to independent receptor conformations sampled from the 4S and 5S MD ensembles. Each receptor conformation was treated as the independent unit for statistical analysis; docking poses and seeds represent technical sampling within each receptor ensemble. Statistical significance is indicated by asterisks as shown. **g,** Volcano plot of compound-by-allele differences in ligand–protein contact probability calculated across independent receptor conformations. The interaction effect was calculated for each homologous contact as (ASO2*_5S_−ASO2*_4S_)−(ASO3*_5S_−ASO3*_4S_); positive values therefore identify contacts preferentially gained by active ASO2 in the 5S relative to 4S ensemble compared with inactive ASO3. *P* values were calculated using two-sided Welch’s *t*-tests at the receptor-conformation level. Selected OXA1L and mitoribosomal residues are labelled. **h,** Structural comparison of energy-minimized apo 4S and 5S OXA1L–mitoribosome complexes at the predicted small-molecule-binding cleft (green) formed at the interface of OXA1L with bL28m and uL29m. The polymorphic serine repeat is shown in red. OXA1L Lys424, bL28m Glu233 and adjacent mitochondrial rRNA nucleotides C1691 and A1692 are highlighted, illustrating remodeling of the binding cleft produced by insertion of the additional serine in the 5S isoform. **i,** Highest-scoring ASO2-bound 5S MD receptor conformation compared with the corresponding apo 5S OXA1L–mitoribosome structure. ASO2 binding is associated with reorientation of OXA1L Lys424 from the apo inward-facing state to an outward-facing conformation within the ligand-binding interface. **j,** Comparison of the highest-scoring ASO2-bound 4S and 5S receptor conformations with the inactive analogue ASO3 bound to the 5S ensemble. The relative orientations of the methylquinoline, ether linkage and tetrahydroisoquinoline moieties are indicated, illustrating the distinct binding geometry adopted by active ASO2 within the remodeled 5S OXA1L–mitoribosome cleft.

**Extended Data Figure 2:**
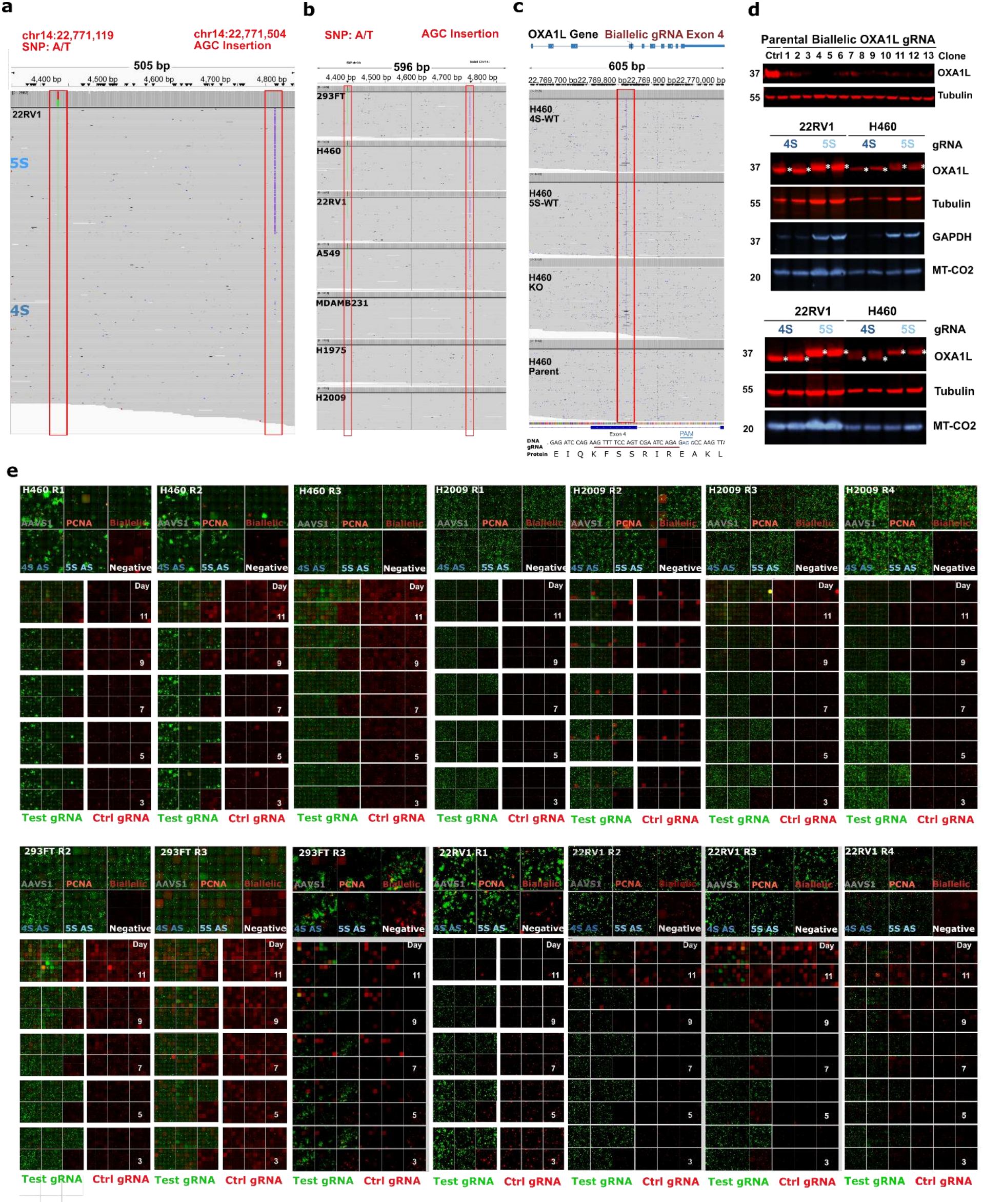
Validation of biallelic and allele-selective OXA1L CRISPR–Cas9 editing. **a**, Long-read amplicon sequencing of the OXA1L S419 locus in heterozygous cells, showing reads corresponding to the 4S and 5S alleles containing four or five AGC repeats, respectively. The additional AGC repeat defining the 5S allele is indicated in purple. A phased A/T single-nucleotide variant and the polymorphic serine-repeat region are highlighted by red boxes. **b**, Amplicon sequencing of the *OXA1L* S419 locus across cell lines used in the CRISPR competition screen, showing the phased A/T variant and four- or five-AGC repeat alleles. **c**, Validation of *OXA1L*-knockout (KO) cells complemented with 4S or 5S OXA1L. Amplicon sequencing of the biallelic gRNA target site is shown for parental, OXA1L-KO and complemented cells. Indels within the targeted region are indicated in purple and highlighted by the red box; the gRNA sequence and target position are shown below. **d,** Immunoblot validation of biallelic and allele-selective OXA1L disruption. Top, OXA1L expression in parental H460 cells and independently derived clonal biallelic OXA1L-KO cell lines, demonstrating loss of OXA1L following CRISPR–Cas9 editing. Middle and bottom, independent replicate immunoblots of allele-selective OXA1L disruption in 22RV1 and H460 cells following transduction with the indicated OXA1L-targeting gRNAs. The middle and bottom blots represent biological replicates 2 and 3, respectively; biological replicate 1 is shown in Fig. 2. **e**, Representative longitudinal fluorescence imaging of GFP- and mCherry-expressing cell populations following gRNA transduction. Selected time points from the complete longitudinal competition assay are shown.

**Extended Data Figure 3.**
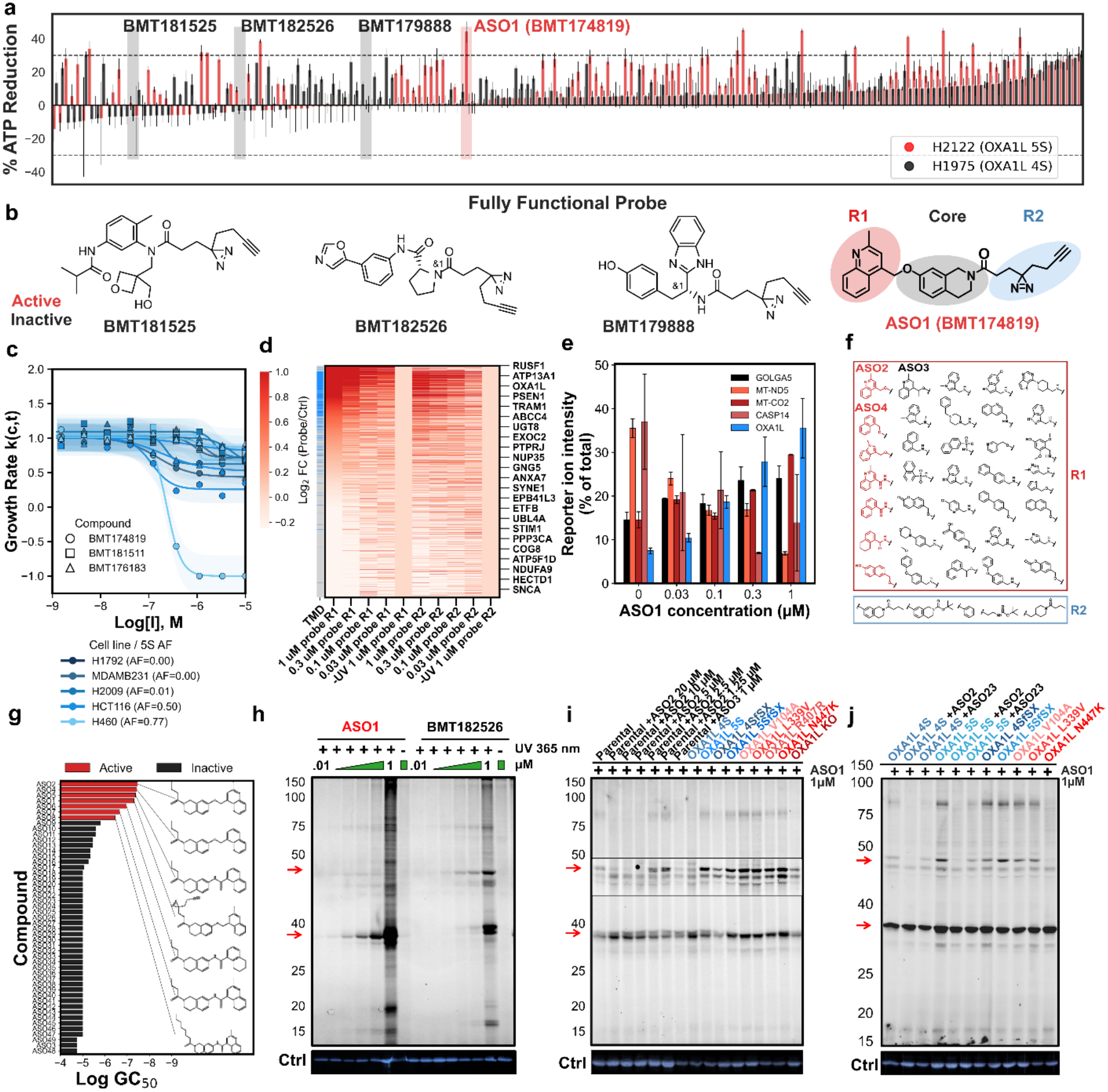
Identification and characterization of OXA1L-directed chemical probes. **a**, Percent reduction in viability following 12-h treatment of H2122 (*OXA1L 5S* AF = 0.5, red) or H1975 (*OXA1L 5S* AF = 0.01, blue) cells with 10 µM members of a diazirine- and alkyne-functionalized fragment library. Data represent the mean of three biological replicates relative to aggregated vehicle controls included for every eight compounds on each plate. **b**, Chemical structures of representative active and inactive control compounds identified in the NSCLC viability screen. **c**, Counter-screening of active probes across a five-cell-line panel using growth-rate inhibition metrics. Cell lines are colored by OXA1L 5S allele fraction. **d**, Heatmap of proteins enriched by ASO1 and identified by mass spectrometry in H460 cells. Two biological replicates are shown with and without UV irradiation. **e**, Dose-dependent enrichment of OXA1L, but not other ASO1-enriched proteins harboring recurrent missense mutations in OXA1L inhibitor-resistant clones, by ASO1 in H460 cells. **f,** Chemical structures of an ASO1-focused small-molecule library. **g**, Waterfall plot of growth-rate inhibition in H460 cells following 72-h treatment with an ASO1-focused small-molecule library, showing log₁₀GC₅₀ values for each compound. Compounds that failed to achieve 50% growth-rate inhibition at the highest concentration tested (10⁻⁵ M) were assigned a log₁₀GC₅₀ value of −5. **h**, Representative gel-based analysis of H460 cells labeled in situ with 0.01–1 µM ASO1 or the inactive control BMT182526, followed by UV photocrosslinking and click conjugation to rhodamine azide (n = 4–6 biological replicates). Cells treated with ASO1 without UV irradiation (−UV) served as control. Red arrows indicate concentration-dependent protein labeling selectively observed with ASO1. Loading control is shown below. **i**, Representative gel-based competition analysis of parental H460 cells or H460 cells ectopically expressing the indicated OXA1L constructs. Cells were labeled in situ with 1 µM ASO1 alone or in combination with active or inactive competitors at the indicated concentrations, followed by UV photocrosslinking and click conjugation to rhodamine azide (n = 4–6 biological replicates). **j**, Representative gel-based photoaffinity labeling analysis of parental H460 cells and H460 cells expressing the indicated OXA1L constructs or lacking OXA1L (KO). Cells were labeled in situ with 1 µM ASO1, followed by UV photocrosslinking and click conjugation to rhodamine azide, as described in **i**. OXA1L-dependent labeling was assessed across the indicated genetic backgrounds.

**Extended Data Fig. 4.**
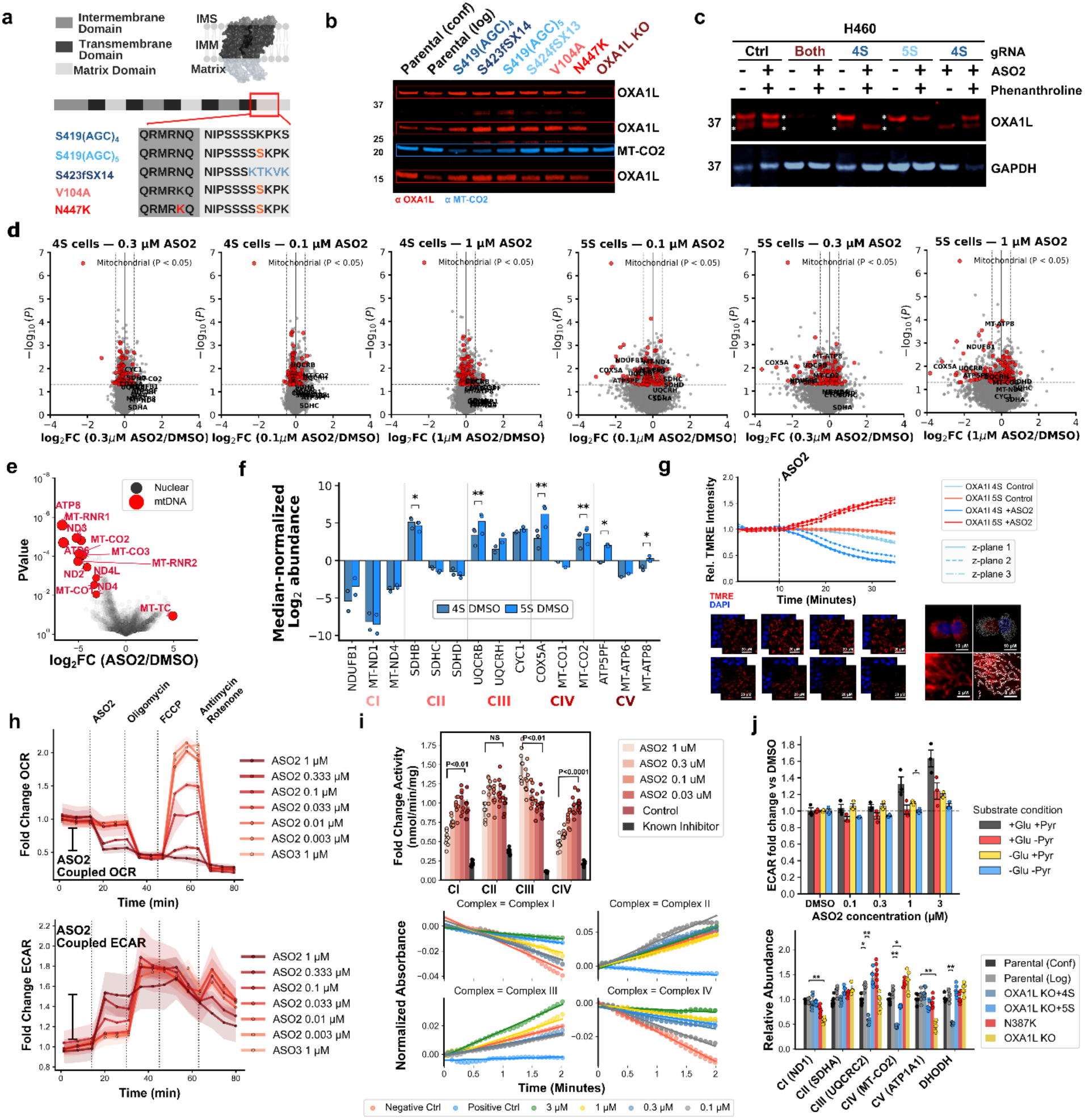
Characterization of OXA1L processing and mitochondrial responses to ASO2. a, Schematic of OXA1L constructs used for complementation of OXA1L-knockout (KO) cells, indicating the 4S and 5S isoforms and additional OXA1L variants examined. **b,** Immunoblot analysis of parental, OXA1L-KO and OXA1L-KO cells complemented with the indicated OXA1L constructs separated on a 12% acrylamide gel. Parental cells treated with the metalloprotease inhibitor 1,10-phenanthroline are shown for comparison. Full-length OXA1L and lower-molecular-weight proteolytic OXA1L species are shown; MT-CO2 is included as a mitochondrial control. **c,** Immunoblot analysis of parental, OXA1L-KO and OXA1L-KO cells complemented with 4S or 5S OXA1L following vehicle treatment, ASO2 treatment or ASO2 treatment in combination with 1,10-phenanthroline. OXA1L and GAPDH are shown. Data are representative of three biological replicates. **d,** Volcano plots of proteomic changes in H460 OXA1L-KO cells complemented with 4S or 5S OXA1L following treatment with the indicated concentrations of ASO2 relative to DMSO. Mitochondrial proteins are shown in red; representative proteins from respiratory-chain complexes I–V shown in Fig. 3 are labelled. **e,** Volcano plot of differential gene expression determined by RNA-seq following ASO2 treatment relative to DMSO. Mitochondrially encoded transcripts are shown in red and labelled. **f,** Basal abundance of respiratory-chain complex I–V components in H460 OXA1L-KO cells complemented with 4S or 5S OXA1L. Data are from three biological replicates. Statistical significance was assessed using a two-sided unpaired Student’s *t*-test; *P* < 0.05, P < 0.01, *P* < 0.001 and P < 0.0001. **g,** Time course of TMRE fluorescence before and after ASO2 treatment. Fluorescence intensity was quantified across three z-planes per time point. Data are representative of three biological replicates. **h,** Representative changes in oxygen consumption rate (OCR; top) and extracellular acidification rate (ECAR; bottom) in H460 cells measured by Seahorse XF Mito Stress Test following acute treatment with the indicated concentrations of ASO2 or the inactive control ASO3. Oligomycin, FCCP and rotenone/antimycin A were subsequently added at the indicated times. Data show three biological replicates from an experiment representative of ≥10 independent experiments. **i,** Activity of individual oxidative phosphorylation (OXPHOS) complexes in mitochondria isolated from H460 cells treated with ASO2 or inactive control (top). Established inhibitors of each respiratory complex were included as positive controls. Representative kinetic absorbance traces used to calculate enzymatic activity are shown below. Data represent n = 8 biological replicates. **j,** Top, changes in ECAR 10 min after treatment with the indicated concentrations of ASO2 or control in H460 cells cultured in the presence or absence of glutamine and pyruvate. Values are expressed relative to basal mitochondrial OCR or basal ECAR and show three technical replicates from n = 6 biological replicates per cell line. Individual cell lines are separated along the x axis and distinguished by color. Statistical significance was assessed using one-way ANOVA followed by Tukey’s multiple-comparisons test; *P* < 0.05, P < 0.01, *P* < 0.001 and P < 0.0001. Bottom, relative abundance of respiratory complexes I–V and DHODH in isogenic 4S-WT and 5S-WT cells. c, Fractional incorporation of ¹⁵N from ¹⁵N-glutamine into orotate (M+1) following ASO2 and/or DHODH inhibitor (DHODHi) treatment.

**Extended Data Figure 5.**
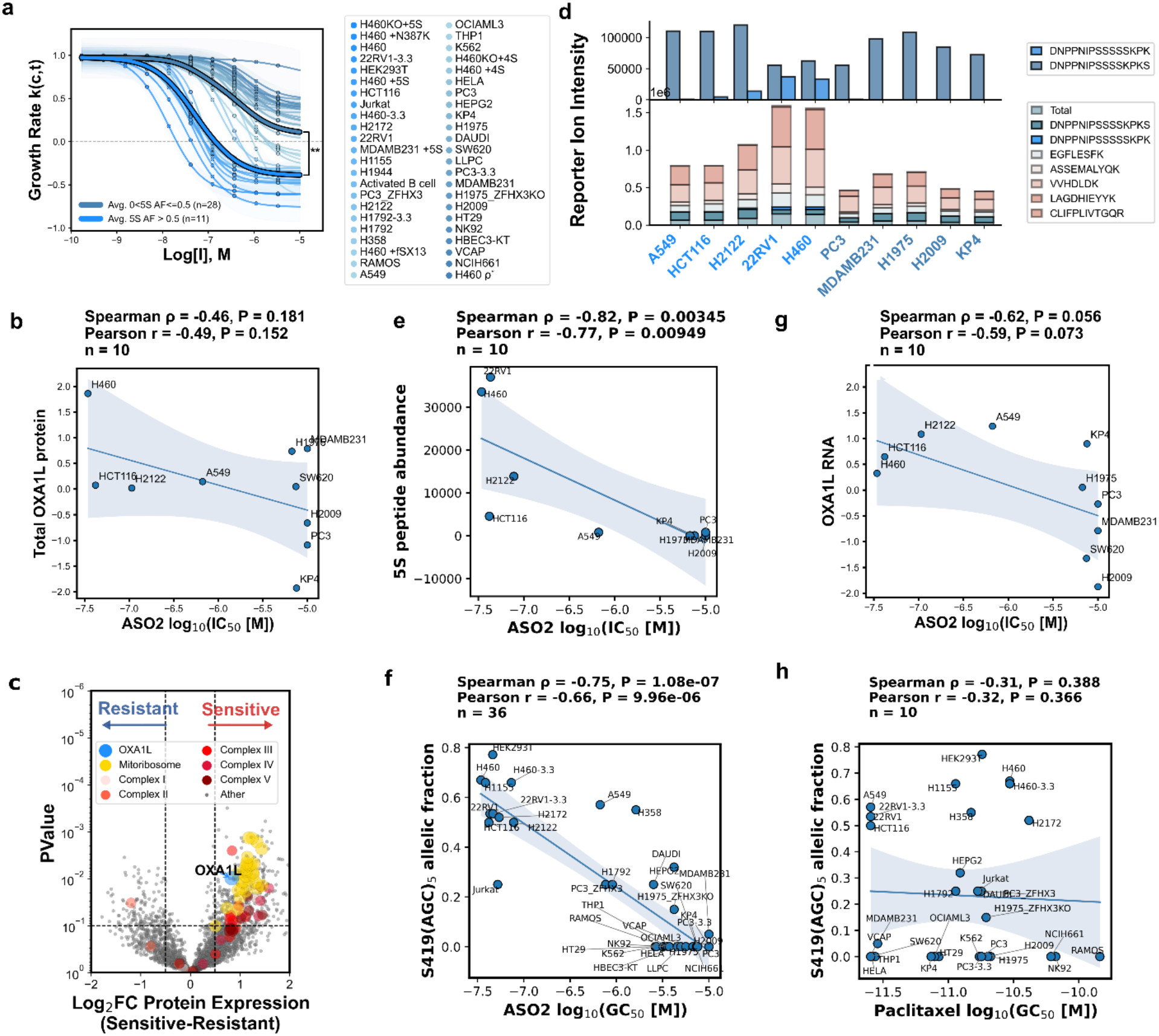
OXA1L 5S abundance and allelic fraction are associated with sensitivity to ASO2. a, Twelve-point dose–response curves showing growth-rate inhibition following 72 h of ASO2 treatment across 47 cancer cell lines. Individual curves are colored according to OXA1L 5S allele fraction. Thick lines represent the mean dose–response curves for cell lines with OXA1L 5S allele fractions ≤0.5 or >0.5. Statistical significance was determined using a two-sided Mann–Whitney U test comparing fitted maximal growth-rate inhibition (GRmax) values between groups (n = 3 biological replicates per cell line, ***P < 0.001, **P < 0.01, *P < 0.05; ns, P ≥ 0.05). **b,** Correlation between total OXA1L protein abundance and ASO2 logIC50 across ten cell lines with variable sensitivity to ASO2. Total OXA1L abundance was quantified by TMT-based mass spectrometry (n = 3 biological replicates per cell line). **c,** Volcano plot comparing protein abundance between five ASO2-sensitive and five ASO2-resistant cell lines, as determined by TMT-based proteomics. Data represent the mean of n = 3 biological replicates per cell line. The x axis shows log2 fold change in protein abundance (sensitive − resistant), and *P* values were calculated using a two-sided unpaired Student’s *t*-test. Components of oxidative phosphorylation (OXPHOS) complexes I–V are highlighted in red, mitoribosomal proteins in gold and OXA1L in blue. **d,** TMT reporter-ion intensities for OXA1L-derived peptides detected across ten cell lines with variable sensitivity to ASO2. The isoform-specific peptide DNPPNIPSSSSSKPK corresponds to the OXA1L 5S isoform. **e,** Correlation between OXA1L 5S protein abundance and ASO2 logIC50 across ten cell lines with variable sensitivity to ASO2. OXA1L 5S abundance was quantified using the isoform-specific DNPPNIPSSSSSKPK peptide detected by TMT-based mass spectrometry (n = 3 biological replicates per cell line). **f,** Correlation between OXA1L 5S allelic fraction and ASO2 logIC50 across the 47-cell-line panel. OXA1L 5S allelic fraction was determined by amplicon sequencing. **g,** Correlation between total OXA1L RNA abundance and ASO2 logIC50 across ten cell lines with variable sensitivity to ASO2. OXA1L RNA abundance was quantified by RNA sequencing (n = 3 biological replicates per cell line). **h,** Correlation between OXA1L 5S allelic fraction and paclitaxel logIC50 across the 47-cell-line panel. OXA1L 5S allelic fraction was determined by amplicon sequencing. For correlation analyses, Pearson’s *r* and Spearman’s ρ are shown together with the corresponding *P* values.

**Extended Data Figure 6.**
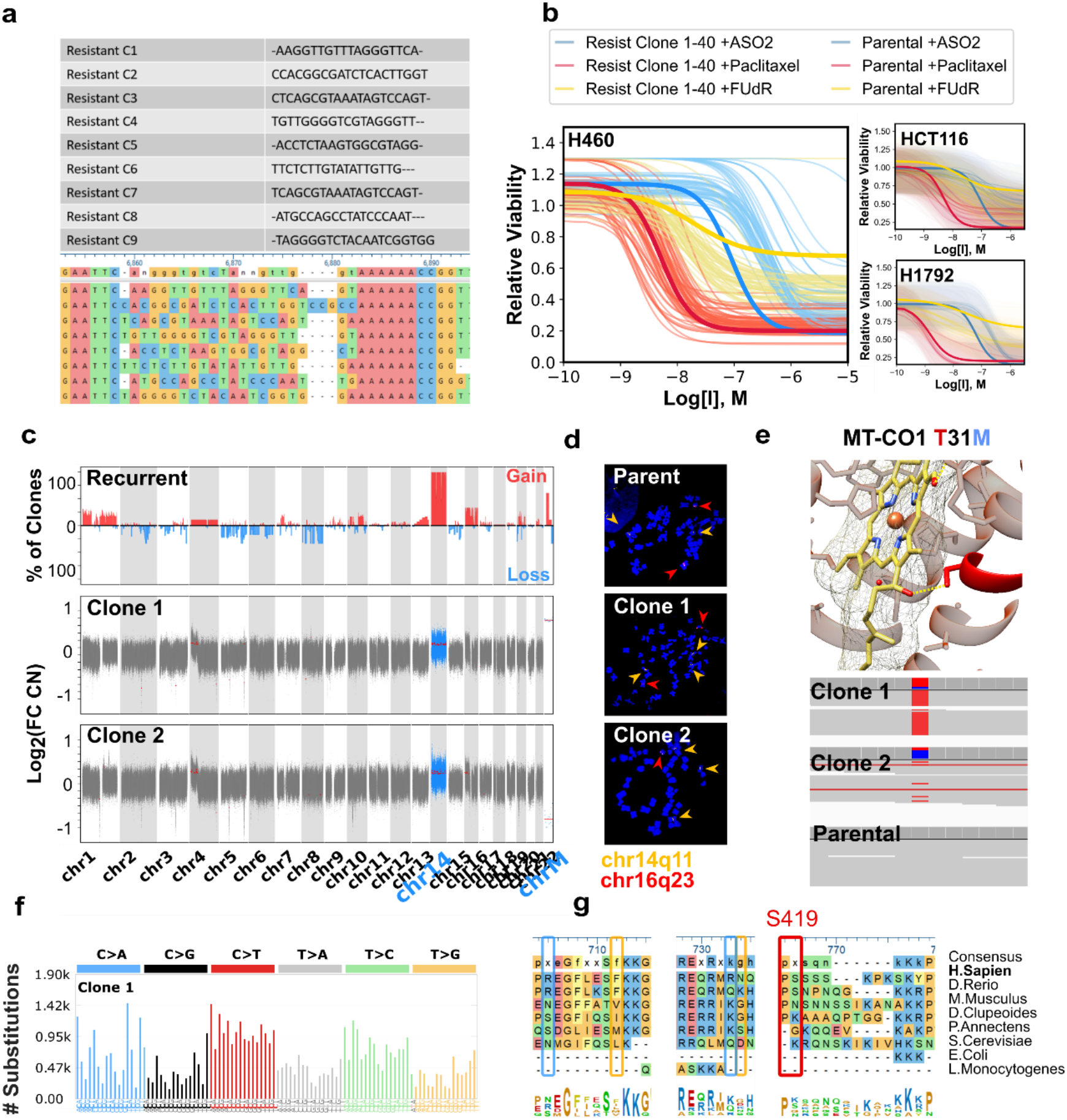
Genetic mechanisms of acquired resistance to ASO2. a, Barcode sequences identifying individual clonal H460 cell lines subjected to whole-genome sequencing. **b,** Cell viability following 72-h treatment with ASO2 (blue) or paclitaxel (red) in individual clones with acquired resistance to ASO2 derived from H460, H1792 or HCT116 cells. Dose–response curves for the corresponding parental cell lines are shown as bold lines. **c,** Copy-number alterations identified by whole-genome sequencing of independently derived ASO2-resistant H460 clones. Recurrent gain of chromosome 14 allele containing wild-type OXA1L and amplification or deletion of mitochondrial DNA (mtDNA) are highlighted in blue (n = 3 biological replicates per cell line). Red lines indicate significant copy-number alterations identified by comparing local insert-size distributions of reads surrounding candidate alterations with the genome-wide distribution. **d,** Representative metaphase spreads from parental H460 cells and ASO2-resistant H460 clones 1 and 5 hybridized with a chromosome 14q11.2 probe. Thirty metaphase spreads were analyzed per clone across ten independently derived clones. Gain of the wild-type chromosome 14q11 allele was observed in resistant clones; the white arrow indicates extrachromosomal DNA (ecDNA) containing chromosome 14q11 in clone 5. **e,** MT-CO1 T31M missense variant identified in ASO2-resistant clones lacking OXA1L copy gain. Structure of MT-CO1 (PDB 5Z62) showing Met31 in red and heme in gold. Representative aligned sequencing reads illustrating variation in MT-CO1 T31M allelic fraction across resistant clones are shown below. **f,** Mutational-signature analysis of somatic variants identified by whole-genome sequencing of an individual ASO2-resistant clone (clone 1). Results are representative of ten independently derived resistant clones. **g,** Conservation of the OXA1L C-terminal tail, including residues harboring missense mutations identified in H460 ASO2-resistant clones, across aerobic and anaerobic species.

**Extended Data Figure 7.**
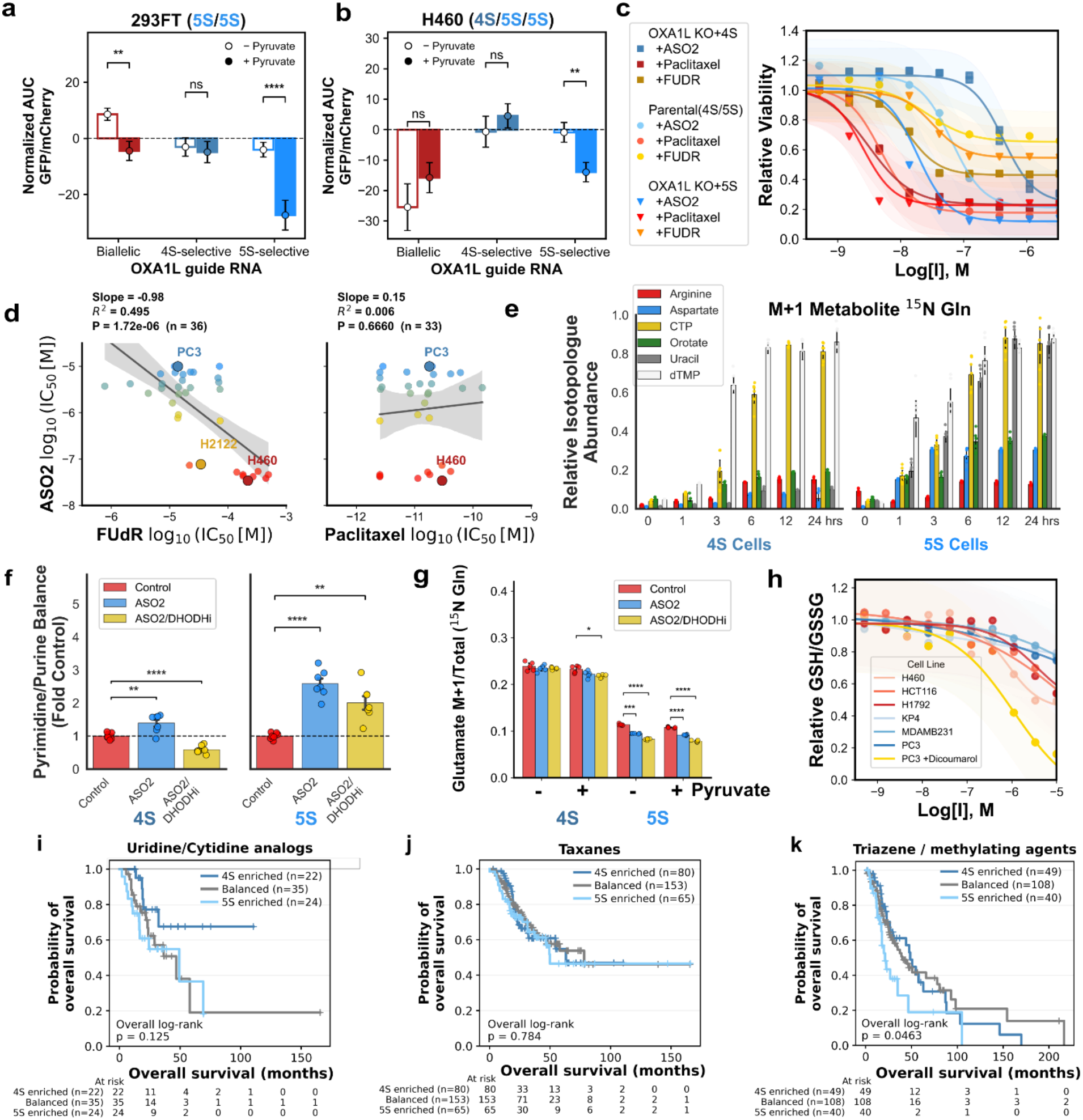
Allele-selective OXA1L targeting reveals a reciprocal vulnerability to pyrimidine metabolism. a,b, Area under the curve (AUC) analysis of allele-selective OXA1L disruption in the presence or absence of pyruvate in OXA1L 4S/5S heterozygous diploid (**a**) and 5S-predominant (**b**) cells. Data represent three biological replicates. Statistical significance was assessed using a two-sided unpaired Student’s *t*-test; *P* < 0.05, P < 0.01, *P* < 0.001 and P < 0.0001. **c,** Cell viability following 72-h treatment with ASO2 (blue), the pyrimidine antimetabolite floxuridine (FUdR; gold) or paclitaxel (red) in parental H460 cells and H460 OXA1L-KO cells complemented with 4S or 5S OXA1L. Cell genotypes are distinguished by circles, squares and triangles as indicated. The parental dose–response curve for each compound is shown as a bold line. **d,** Relationship between ASO2 pGI50 and FUdR pGI50 (left) or paclitaxel pGI50 (right) across the indicated cancer cell lines. Pearson’s *r* and Spearman’s ρ and their corresponding *P* values are shown. **e,** Time-dependent incorporation of ^15^N from ^15^N-glutamine (amide) into pyrimidine/nitrogen metabolites in H460 (5S) and PC3 (4S) cells. Relative M+1 isotopologue abundance is shown as a percentage of the total metabolite pool at the indicated times (n = 3 biological replicates). Pyrimidine labeling approached steady state by 6 h in both cell lines. **f,** Pyrimidine-to-purine nucleotide balance following 6-h treatment with ASO2 relative to DMSO in three OXA1L 5S and three OXA1L 4S cell lines during logarithmic growth. The pyrimidine-to-purine ratio was calculated from dCTP and dTTP relative to dATP and dGTP. Each point represents the mean of n = 3 biological replicates for an individual cell line. **g,** Relative M+1 isotopologue abundance of glutamate derived from ^15^N-glutamine (amine) in PC3 (4S) and H460 (5S) cells following treatment with ASO2 or vehicle control. Data represent n = 3 biological replicates. Statistical significance was assessed using a two-sided unpaired Student’s *t*-test; *P* < 0.05, P < 0.01, *P* < 0.001 and P < 0.0001. **h,** Relative reduced-to-oxidized glutathione ratio (GSH/GSSG) measured using the GSH/GSSG-Glo Assay across seven cell lines following treatment with ASO2 alone or ASO2 in combination with dicoumarol. **i–k,** Representative Kaplan–Meier analyses of overall survival among patients with OXA1L 4S-enriched, allelically balanced or 5S-enriched tumors following treatment with uridine/cytidine (**i**), taxol (**j**) or methylating agent (**k**) drug families. OXA1L allelic groups were defined by tumor allelic imbalance. Numbers of patients in each group and log-rank *P* values are shown.

**Extended Data Fig. 8.**
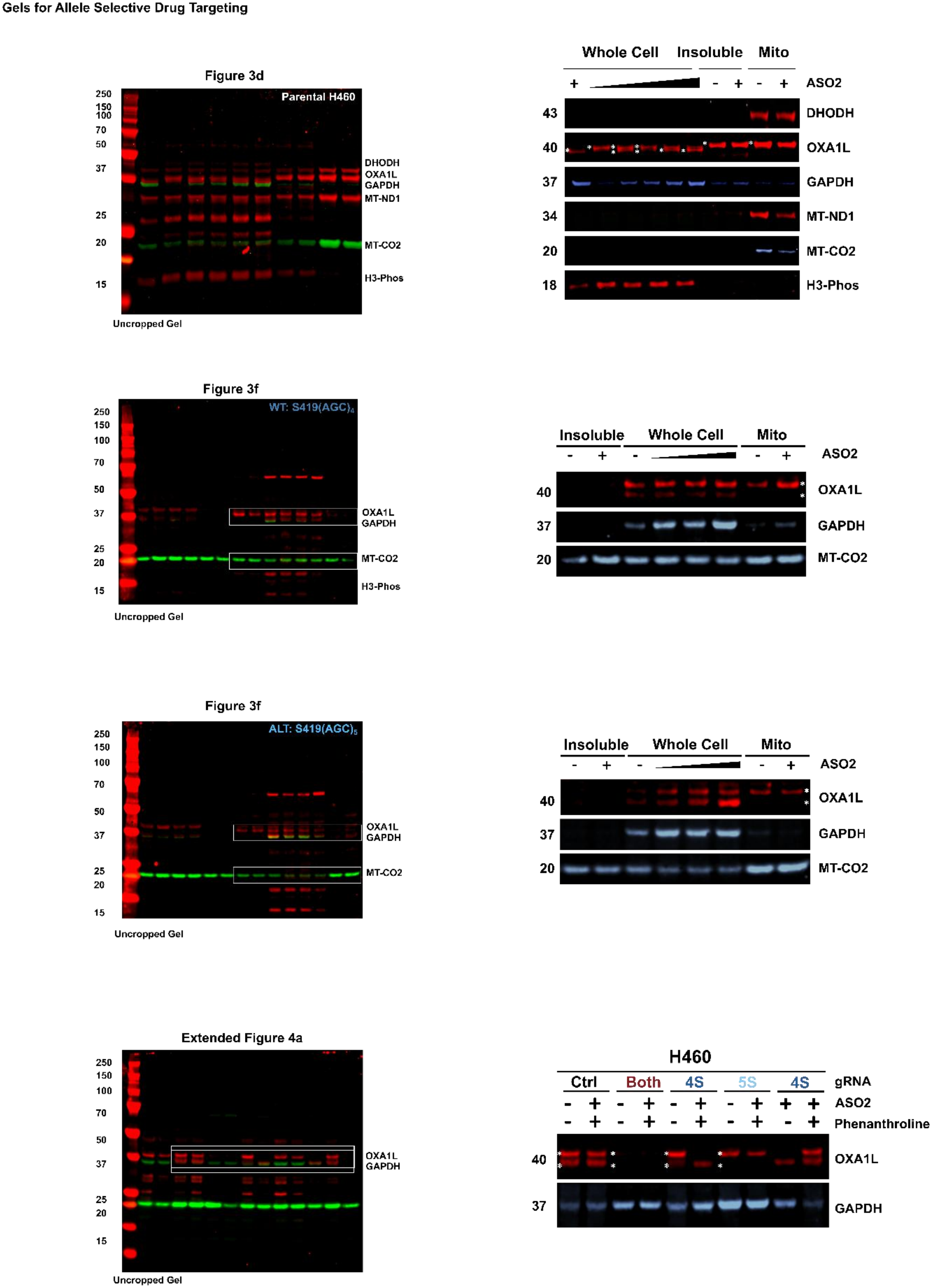
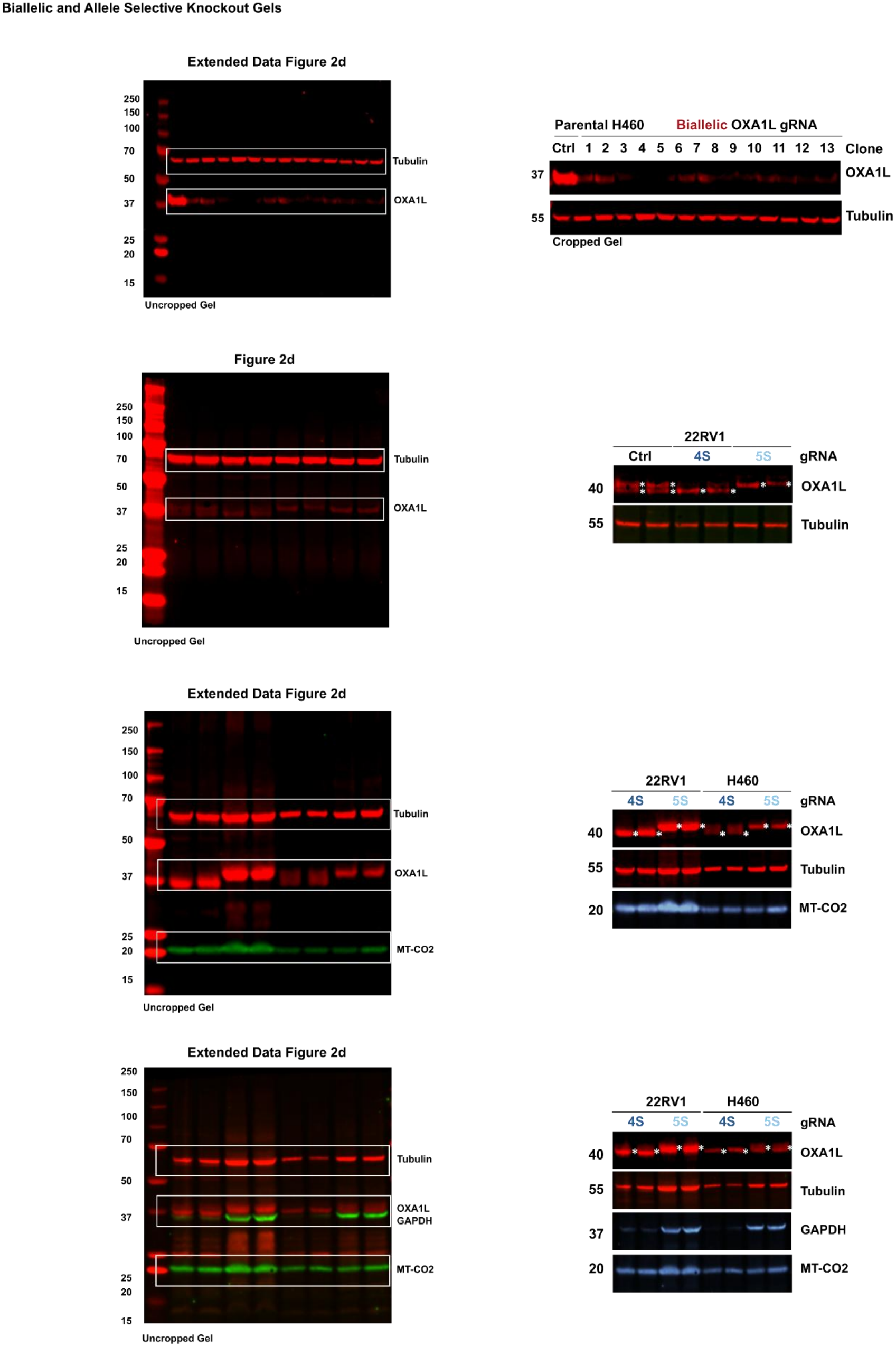
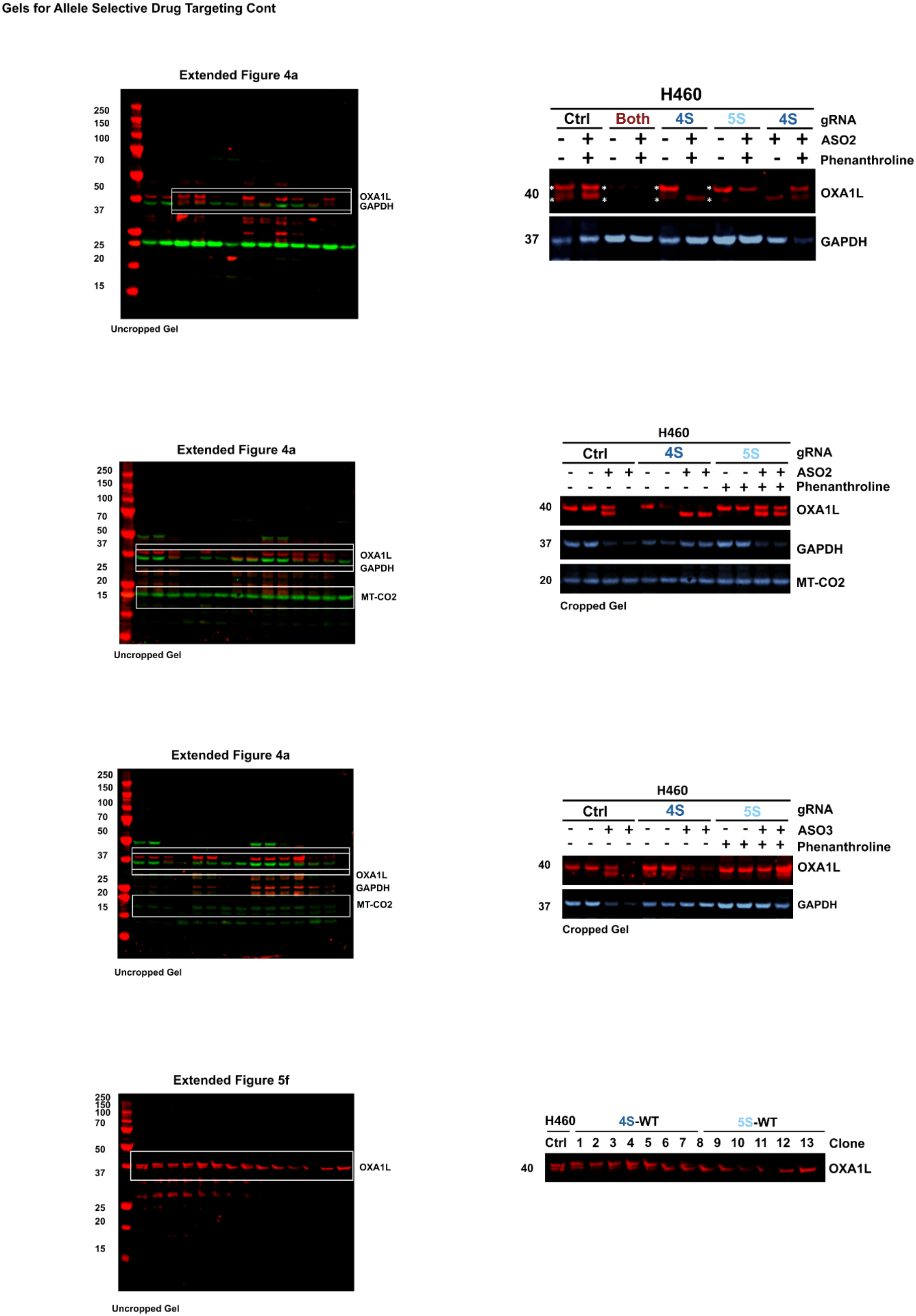
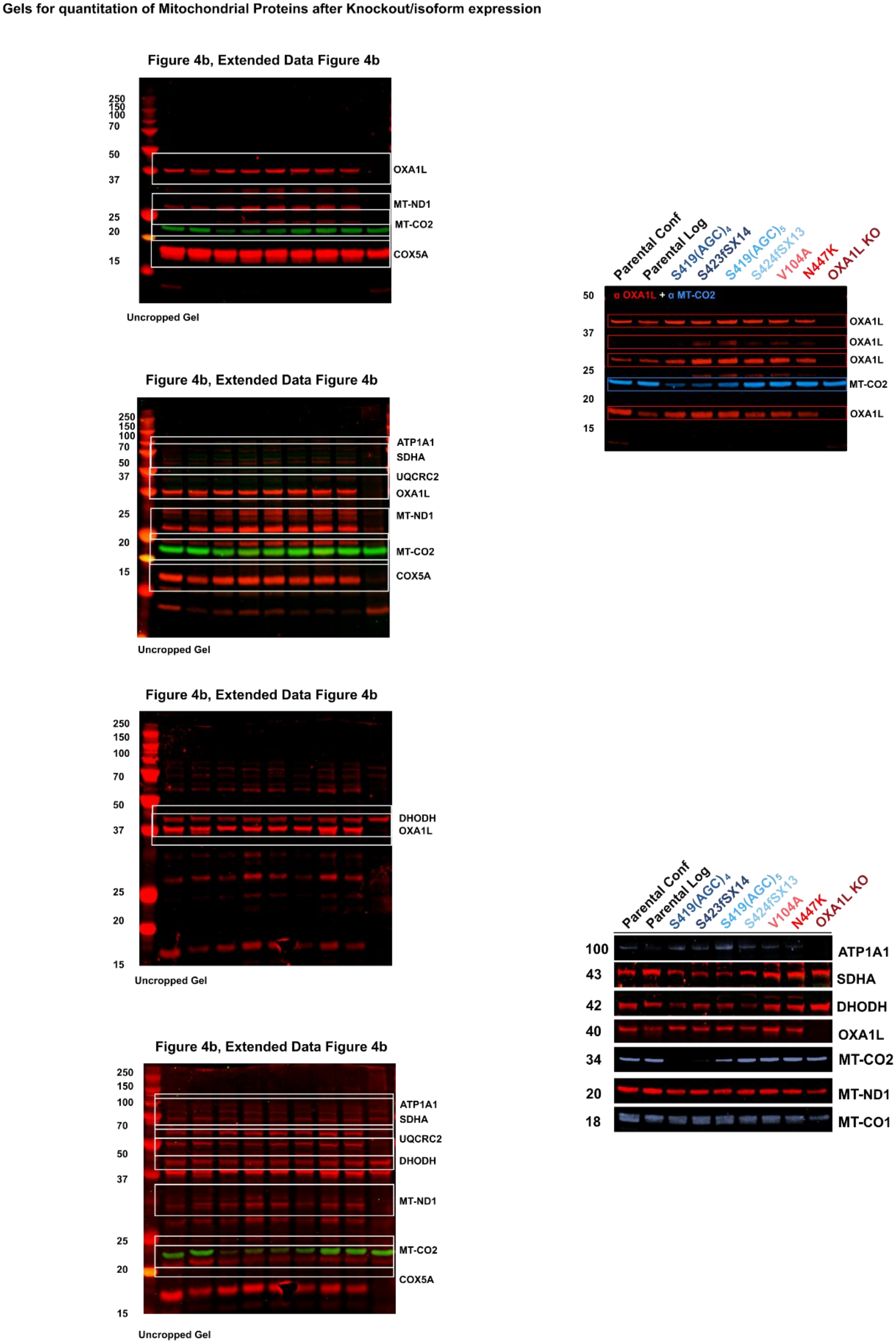
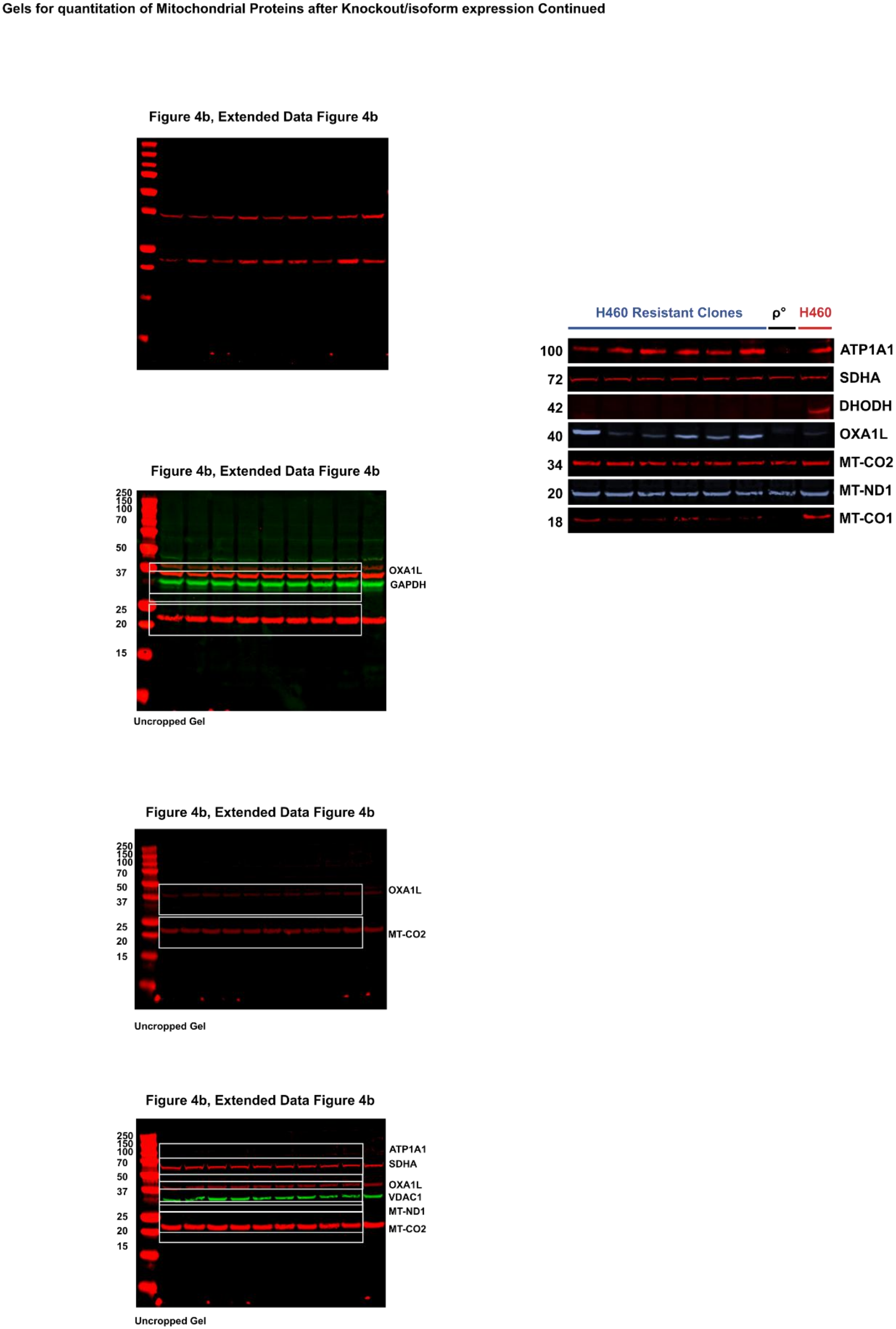
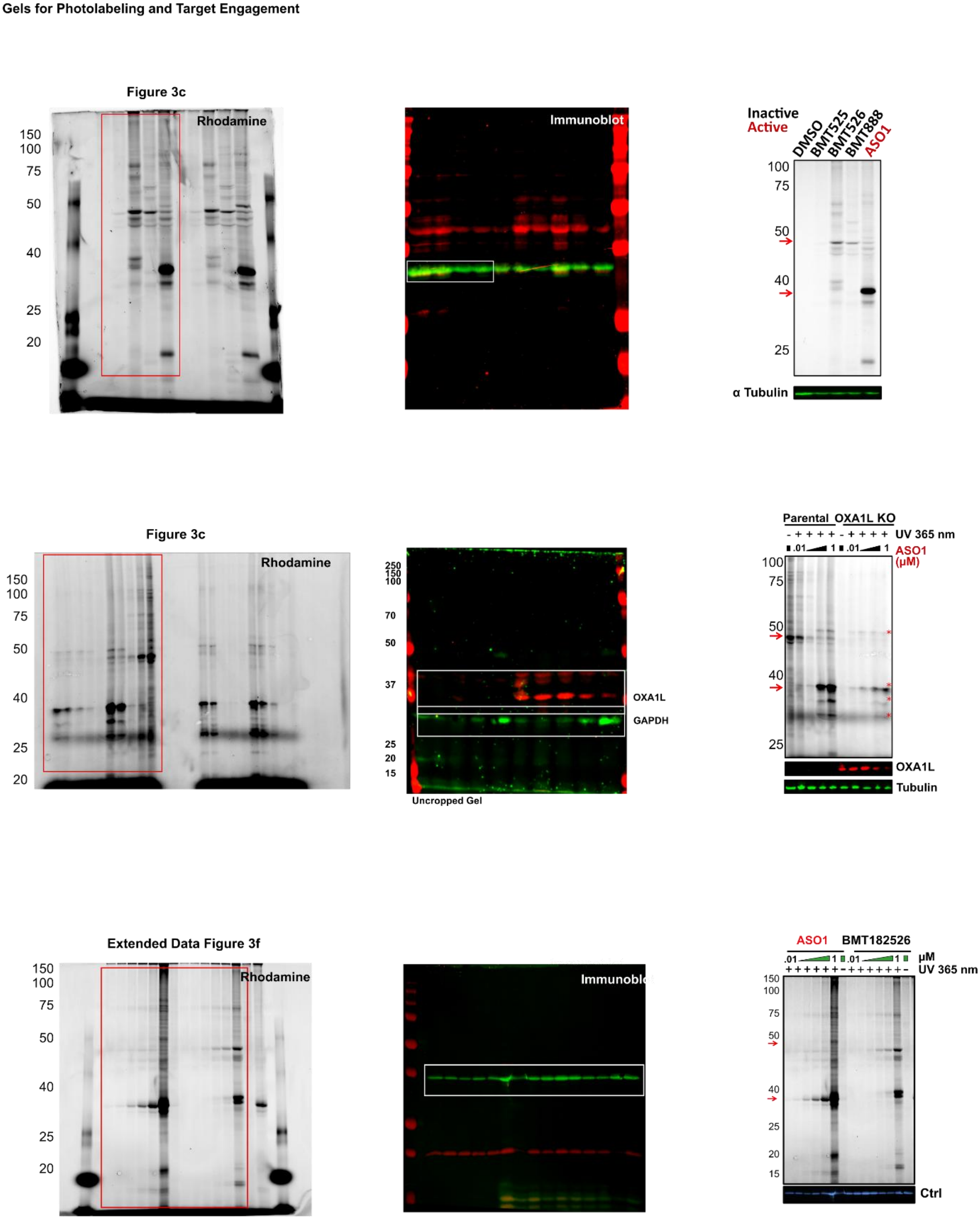
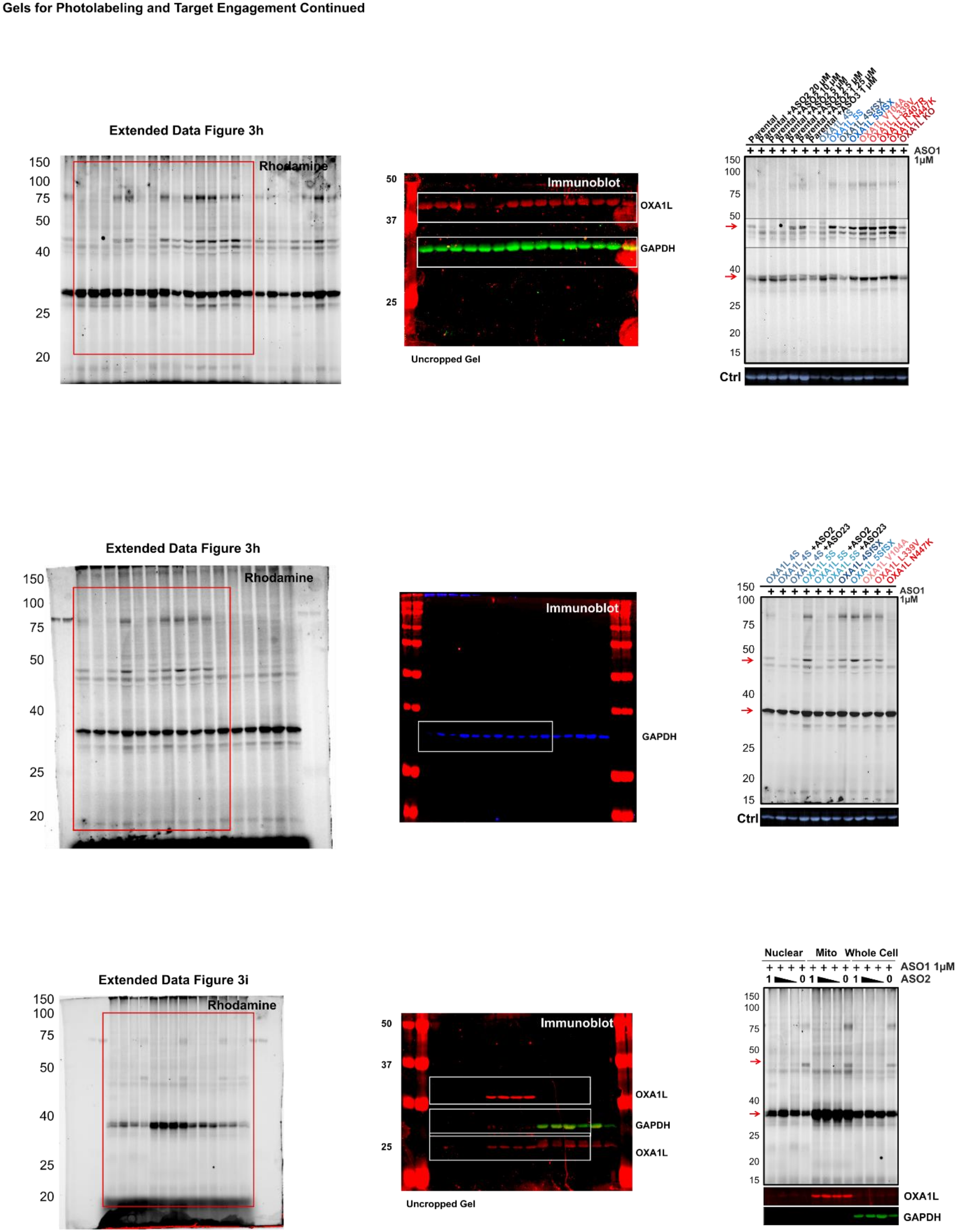
Uncropped immunoblots and biological replicates. Uncropped western blot images corresponding to the representative immunoblots presented in the main and Extended Data figures, together with additional biological replicates. Images are organized by figure and panel, with molecular weight markers and sample identities indicated. The regions displayed in the corresponding published figures are outlined. Each experiment was performed in three independent biological replicates.

## Supplementary Information

**This PDF file includes:**

Materials and Methods

Synthesis and Compound Characterization

Supplementary Text

Description of Supplementary Tables S1 to S7

References

### Cell Culture

All cell lines were obtained from ATCC, except HEK293FT, which was obtained from Invitrogen. All cells were maintained at 37 °C with 5% CO_2_. Basal DMEM (Corning) supplemented with 10% fetal bovine serum (FBS, Omega Scientific), penicillin (100 U/ml), streptomycin (100 μg/ml), L-glutamine (2 mM), 1x non-essential amino acids (Corning, 25-025-Cl) and pyruvate (1 mM) was used for culture of HEK293FT, A549, H2009, MDAMB231, KP4, SW620, HCT116, HT29, VCAP, and 22RV1. Basal RPMI (Corning) supplemented with 10% fetal bovine serum (FBS, Omega Scientific), penicillin (100 U/ml), streptomycin (100 μg/ml), and L-glutamine (2 mM), was used for culture of H2122, H460, A549, H1975, H358, THP1, DAUDI, H2172, K562, NK92, Ramos, Jurkat, OCIAML3 and H1792. For SILAC experiments, each cell line was passaged at least six times in SILAC RPMI (Thermo), which lacks L-lysine and L-arginine, and supplemented with 10% (v/v) dialyzed FBS (Gemini), penicillin, streptomycin, L-glutamine (as above), and either [13C6, 15N2]-L-lysine and [13C6, 15N4]-L-arginine (100 µg/mL each) or L-lysine and L-arginine (100 mg/mL each). Heavy and light cells were maintained in parallel and cell aliquots were frozen after six passages in SILAC media and stored in liquid nitrogen until needed. For proteomic, transcriptomic, and functional assays conducted across the cell line panel, cells were equilibrated with Basal DMEM (Corning) supplemented with 10% fetal bovine serum (FBS, Omega Scientific), penicillin (100 U/ml), streptomycin (100 μg/ml), L-glutamine (2 mM), 1x non-essential amino acids (Corning, 25-025-cl) and pyruvate (1 mM) for two passages prior to assay. For metabolomics experiments using labeled metabolites, basal DMEM (Corning) supplemented with dialyzed 10% fetal bovine serum (FBS, Omega Scientific), penicillin (100 U/ml), streptomycin (100 μg/ml), and either 2 mM L-Glutamine (^15^N-amide, Sigma, 98% isotopic purity), 2 mM L-Glutamine (^13^C5, Sigma 605166, 98% isotopic purity), 2 mM L-Glutamine (U-^13^C^15^N, Sigma 607983), 5 mM glucose (U-^13^C, Sigma 389374, 99% isotopic purity) or unlabeled controls at the same concentration. For experiments analyzing ammonia uptake, 0.75 mM ^15^NH_4_Cl (Sigma, 98% isotopic purity) was supplemented in the presence or absence of glutamine where indicated. For experiments analyzing pyrimidine salvage, 10 μg/mL 2-^13^C-1,3-^15^N_2_-Uridine (Toronto Research Chemicals, U829907, 98% isotopic purity) was supplemented in the presence of 2 mM glutamine. Where dialyzed FBS was used, 10 μg/mL Uridine was supplemented as indicated in the main text. All cell lines were routinely evaluated for mycoplasma contamination by PCR using abm kit (Cat. No. G238) according to manufacturer’s protocol and validated by whole genome sequencing in reference to variants reported in by.

### Western Blotting

Samples separated by SDS-PAGE were transferred onto nitrocellulose membranes. Membranes were incubated in Intercept (PBS) Blocking Buffer (LICOR Bioscience, 927-70001) or BSA 5% in 0.1% PBS-Tween 0.1 for 1 h at room temperature. Membranes were incubated overnight at 4 °C with primary antibodies diluted in blocking buffer, washed three times for 15 min with PBS and incubated for 1 h at room temperature with relevant species of 680RD or 800CW IRDye conjugated secondary antibodies (LiCOR) diluted in blocking buffer (1:20,000 dilution). The antibodies and dilutions used in this work were: OXA1L (1:1,000, Invitrogen, PA5-92880 and PA5-42895), GDA (1:1,000, Invitrogen, PA5-53977), CDA (1:1000, Abcam, 560053), CPS1 (1:000, Invitrogen, PA5-76339), ASS1 (1:1,000, Invitrogen, PA5-86054), ARG1 (1:1000, Invitrogen, 711765), ZFHX3 (1:1000, Invitrogen, PA5-63709), UQCRC2 (1:1000, Novus, H00007385-A01), V5 (1:1000, Abnova, MAB9755), TP53 (1:1000, Invitrogen, MA5-012571), TP53(D-01) (1:1000, Invitrogen, MA5-012571), ATP1A1 (1:1000, Abcam, ab7671), DHODH (1:1000, Proteintech, 14877-1-AP), MT-CO1 (1:1000, Abcam, ab14705), MT-CO2 (1:1000, Invitrogen, A6404), MT-CO2 (1:1000, Abcam, ab16056) MT-ND1 (1:1000, Novus Biologicals, H00004535-A01), VDAC1 (1:1000, Abcam AB34726), GAPDH, TUBULIN, and HSP90 (1:5,000, GeneTex, GTX627408, GTX27291, and GTX101423).

### Generation of Stably Transduced Cell Lines

Lentiviral vectors (∼3 μg) were co-transfected with 2.25 μg psPAX2.0 plasmid (Addgene, catalog number: 12260) and 0.75 μg CMV VSV-G (Addgene, catalog number: 98286) packaging plasmid into 5 × 10^6^ HEK293FT cells cultured on 10 cm plates in complete DMEM lacking antibiotic using the lipofectamine 2000 transfection reagent (Invitrogen). Plasmids were combined in 1 mL DMEM and mixed with 36 μL of lipofectamine reagent diluted in 1 mL DMEM and incubated for 30 minutes. DNA-Lipofectamine 2000 complexes were then added dropwise to 10 cm plates. ∼16 hours post transfection, medium was exchanged with complete DMEM lacking antibiotics. Virus-containing supernatants were collected an additional 24 hours after medium exchange, filtered and aliquots were stored at -80 °C until use. The virus was used to infect target cells in 6-well plates in the presence of 6 μg/ml polybrene (Santa Cruz). 24 hours post-infection, fresh media was added to the target cells, which were allowed to recover for an additional 24 hours. Medium containing a predetermined concentration of the appropriate antibiotic for each cell line was then added, and transduced cells were selected for 3-7 days depending on the antibiotic used. Prior to viral transduction, virus was titered in each cell line to be transduced by crystal violet staining 5-7 days post antibiotic selection, using a predetermined concentration of the appropriate antibiotic puromycin, blasticidin, or geneticin. For cell lines H460, H1975, H2122, H1972, and HCT116, 10 ug/ml blasticidin and 2 ug/ml puromycin was used. For 22RV1, H2009 and A549 8 ug/ml blasticidin and 2 ug/ml puromycin was used. For PC3 and MDAMB231 5 ug/ml blasticidin and 1 ug/ml puromycin was used. For KP4 and SW620 17 ug/ml blasticidin and 2 ug/ml puromycin was used. For generation of pLenti3.3TR expressing H460, H1792 and PC3 cells (referred to as H460-3.3, H1792-3.3, PC3-3.3), virus was added at a MOI of 10. Clonal pLenti3.3TR expressing cells were selected by cloning cylinder and TetR expression was validated by western blotting with anti-Tetracyline Repressor antibody (MoBiTec, Göttingen, Germany, Cat. no. TET01). Tetracycline repressor expressing clones were then transduced with pLenti6.3 virus at an MOI of 1. Tetracycline inducible expression of genes of interest were assayed by western blotting after 24-48-hour exposure to 1 μg/mL tetracycline using anti-V5 antibody.

### Generation of CRISPR knockout cell lines

HSControl, PCNA, CPS1 and OXA1L gRNAs were cloned into U6-gRNAα-tGFP (Sigma-Aldrich, LV03) or U6-gRNAα-puro-2A-Cas9-2A-tGFP (Sigma-Aldrich, LV01) lentiviral vectors or purchased directly. For generation of clonal knockout cell lines, H460 cells were transduced with lentivirus produced from LV01 containing HSControl or target gRNAs at a multiplicity of infection (MOI) of 5. Transduced cells were selected in puromycin-containing medium, and individual clones were isolated using cloning cylinders. Targeted genomic editing of OXA1L was validated by amplicon sequencing using two amplicons spanning the CRISPR-targeted region. Amplicons were generated using OXA1L FOR_3 and OXA1L REV_3 or OXA1L CRISPR Site F and OXA1L CRISPR Site R (primer sequences are provided below). Editing outcomes were analyzed using CRISPResso and CRISPR-Lungo. Loss of OXA1L protein expression in OXA1L-targeted clones was further evaluated by immunoblotting. Representative amplicon-sequencing and immunoblotting results are provided in the Supplementary Figures. The targeted genetic modifications in cell lines used in this study are summarized in Supplementary Table 7. For functional assays, at least three independently derived clones were evaluated for each gRNA.

HS-Control gRNA1: ACTGTTGACGGCGGCGATGT

HS-Control gRNA2: GCTGATACCGTCGGCGTTGG

PCNA gRNA1: CTACCGCTGCGACCGCAACC

PCNA gRNA2: GAGTATAAAATTGCGGATAT

PCNA gRNA3: AGCTGCACCAAAGAGACGT

PCNA gRNA4: CTCTGCAGGTTTACACCGC

CPS1 gRNA1: TTTTCATAGAGCTACCAATT

CPS1 gRNA2: CGTCTCAACATCTGAAACTC

CPS1 gRNA3: CCCTACCGTCTCCAGATCGA

OXA1L gRNA1: AATTGTAGCAGTGACTGCCAG

OXA1L gRNA2: ATGGCGATGGGACTAATGTG

OXA1L gRNA3: GTTTTCCAGTCGAATCAGAG

OXA1L gRNA 4S 1: TTGGTTTGCTGCTGCTGCTA

OXA1L gRNA 5S 1: GTTTGCTGCTGCTGCTGCTA

OXA1L gRNA 5S 2: GGTTTGCTGCTGCTGCTGCT

OXA1L gRNA Biallelic: CTGCTGCTGCTAGGGATATT

### Allele-selective CRISPR knockout assay

Allele-selective CRISPR knockout assays were performed in 6-well plates. Target cell lines were first stably transduced with LentiCas9-Blast and selected with blasticidin to generate Cas9-expressing cells. A control gRNA targeting an intergenic region of chr14 (HSControl) was cloned into LRCherry2.1 (mCherry) and used to control for differences in chr14 copy number across cell lines. AAVS1, PCNA, OXA1L biallelic, OXA1L 4S-selective and OXA1L 5S-selective gRNAs were cloned into LRG2.1 (GFP). The number of cells seeded per well was optimized for each cell line based on growth rate to maintain cells within an appropriate density range throughout the experiment. Cas9-expressing cells were co-transduced with HSControl and the indicated experimental gRNA lentiviruses, each at a multiplicity of infection (MOI) of 0.1.

Beginning 3 days after viral addition, cells were imaged daily using a Thermo Scientific CellInsight CX7 high-content imaging platform. GFP- and mCherry-positive cells were identified and quantified from fluorescence images using a CellProfiler image-analysis pipeline (GFP_mCherry_CellCount_Adaptive_xentropy_mcherry1p2LogYes_GFP1p1LogYes_Filtered.cppipe). For each well and imaging day, filtered GFP-positive and mCherry-positive cell counts were averaged across acquired image fields, and the ratio of mean GFP-positive to mean mCherry-positive cell counts was calculated. The GFP ratio for each well was normalized to its first measurement (day 3 post-transduction) by subtraction of the day 3 value. Where multiple experimental plates were analyzed for the same cell line, normalized GFP ratios were averaged across replicates for each gRNA and time point. Relative fitness was quantified by calculating the area under the curve (AUC) of the normalized GFP ratio through day 12 post-transduction using trapezoidal integration. Image-processing and analysis code are publicly available on GitHub.

### Generation of Barcode Libraries and Barcoded Cell Lines

Double stranded DNAs harboring random 20-mers were generated by hybridization and primer extension reaction on ice by mixing 6 μL of 10 μM oligo1, 6 μL of 10 μM oligo2, 10 μL of 10× PCR buffer without Mg2+, 3 μL of 50 mM MgCl2, 2 μL of 10 mM dNTP mix, 0.5 μL of Taq DNA polymerase, and 72.5 μL of H2O. Reactions were incubated at 94 °C for 5 min, cooled to 55 °C over the course of 10 minutes, and then heated at 72 °C for 30 minutes. Duplexes were precipitated by addition of 12.5 μL of 3 M sodium acetate and 250 μL of 100% ethanol followed by incubation overnight at -80 °C. Precipitated DNA was collected by centrifugation for 25 min at 20,000 × g, washed twice with cold 75% ethanol, and resuspended in 40 μL of H2O. PLKO.1 vector (2 μg) was digested in 10 μL of CutSmart buffer, with 3 μL of Age-HF and 3 μL of EcoRI-HF in a 100 μL total reaction. Inserts were digested by mixing 40 μL of DNA duplexes, 20 μL of CutSmart buffer, 3 μL of Age-HF, 3 μL of EcoRI-HF, and 134 μL of H2O. Both reactions were incubated at 37 °C for 4 h. PLK0.1 digests were than purified by gel and DNA duplexes were precipitated with 200 μL of H2O and 400 μL of fresh Tris buffered phenol/chloroform/isoamyl alcohol (pH 8.0) for 20 minutes, and spun for 20 min at 20,000 × g. Liquid phase was transferred into a new tube, and 40 μL of 3 M sodium acetate and 1 mL of 100% ethanol was added and duplexes were precipitated overnight at -80 °C. DNA was collected by centrifugation for 25 min at 20,000 × g, washed twice with cold 75% ethanol, and resuspended in 10 μL of H2O. Ligation reactions were conducted by mixing 1 uL of precipitated duplex with 1 uL of a 25 ng/uL PLK0.1 digest, 1 μL of 10× T4 DNA ligase buffer, and 1 μL of T4 DNA ligase in a total volume of 10 μL and incubated for 4 hours at RT, followed by heat inactivation for 10 min at 65°C. Ligations were than transformed into STBL3, and plated onto ampicillin agar plates 10x10 cm and incubated overnight. Library preparation was validated by PCR amplification and sanger sequencing of ten individual bacterial colonies by mixing 200 ng of DNA extracted from 5 mL bacterial culture with 2.5 μL of 10 μM oligo3, 2.5 μL of 10 μM oligo4, 10 μL of 5× Standard Phusion buffer, 1 μL of 10 mM dNTP mix, 0.5 uL Phusion polymerase and 31.5 μL of H2O and amplified using 35 cycles of the following sequence: 98°C 0:15, 98°C 0:10, 59°C 0:15, 72°C 0:30. PCR reactions were cleaned using a DNA clean and concentrator kit and submitted for sanger sequencing using oligo 5. After library validation, at least 10^6^ colonies from specific duplex reactions were scraped into 1 mL LB and purified using a plasmid mini prep kit according to manufacturer’s instructions. Barcode libraries were packaged by transfecting low passage 293FT using PsPax2 and VSV-G plasmids using lipofectamine 2000. Virus was tittered by transducing H460 cells followed by selection with 2 μg/mL puromycin for two weeks and stained with crystal violet. For final generation of barcoded H460 cells, 25% confluent H460 cells were transduced at an MOI of 0.05 in the presence of polybrene (6 μg/ml) in 6-well plates, followed by selection with 2 μg/mL puromycin for two weeks. Barcoded H460 cells were maintained in puromycin containing medium and passaged no more than ten times.

Oligonucleotide sequences

oligo1: 5′-ggaaaggacgaaacACCGGTT-3′

oliog2: 5′-cgagaattcNNNNNNNNNNNNNNNNNNNNAAAAAACCGGTgtttcgtcctttcc-3′

oligo3: 5′-ggaggcttggtaggtttaagaa-3′

oligo4: 5′-ggatctctgctgtccctgtaat-3′

oligo5: 5′-ggaggcttggtaggtttaagaa-3′.

pLKO.1 (Addgene 10878)

psPAX2 (Addgene 12260)

pMD2.G (Addgene 12259).

### Generation of ASO2 Resistant Clones

ASO1/ASO2 resistant clones were generated from a parental barcoded H460 cell line (described above). H460 cells were plated onto 10x10cm plates to achieve ∼20% confluence at the start of experiment. The following day, ASO2 was added at 150 nM in complete RPMI and medium was changed every other day with fresh medium containing 150 nM ASO2. Upon culture to 90% confluence, plates were passaged by diluting 1x10cm plate of H460 cells 1:5 into fresh ASO2 containing medium for ∼5-20 passages, until cells had completely arrested. After ∼7 days following arrest, individual clones emerged and were cultured for an additional ∼7-14 days in the presence of ASO2. One individual colony per 10 cm plate was selected by cloning cylinder and transferred to 12-well plates. Each well was then grown to confluence and each clone expanded to 3x10 cm plates for DNA extraction, storage in liquid nitrogen or assay by cell-titer glo in comparison to paclitaxel and 5-Fluorouracil. DNA was purified from 50 clones that were resistant to ASO1 and ASO2 but remained sensitive to the antimitotic paclitaxel, by purification with purelink genomic DNA mini kit. Barcode sequences from each clone were amplified from 200 ng of DNA by mixing with 2.5 μL of 10 μM oligo3, 2.5 μL of 10 μM oligo4, 10 μL of 5× Standard Phusion buffer, 1 μL of 10 mM dNTP mix, 0.5 μL Phusion polymerase and 31.5 μL of H2O and amplified using 34 cycles of the following sequence: 98°C 0:15, 98°C 0:10, 59°C 0:15, 72°C 0:30. PCR reactions were cleaned using a DNA clean and concentrator kit and submitted for sanger sequencing using oligo 5. Ten clones that had a unique barcode sequence and acquired resistance to ASO1/ASO2 but not paclitaxel, were submitted for whole genome sequencing.

### PCR-Free Whole Genome Sequencing

Genomic DNA was extracted using purelink genomic DNA kit and 350 ng per sample diluted in 50µL aliquots was acoustically sheared using a Covaris focused-ultrasonicator, targeting 385bp fragments. Following fragmentation, additional size selection was performed using a SPRI cleanup. Library preparation was performed using a commercially available kit provided by KAPA Biosystems (KAPA Hyper Prep without amplification module, product KK8505), and with palindromic forked adapters with unique 8-base index sequences embedded within the adapter (purchased from Roche). Following sample preparation, libraries were quantified using quantitative PCR (kit purchased from KAPA Biosystems), with probes specific to the ends of the adapters using Agilent’s Bravo liquid handling platform. Based on qPCR quantification, libraries were normalized to 2.2 nM and pooled into 24-plexes. Sample pools are combined with NovaSeq Cluster Amp Reagents DPX1, DPX2 and DPX3 and loaded into single lanes of a NovaSeq 6000 S4 flowcell cell using the Hamilton Starlet Liquid Handling system. Cluster amplification and sequencing occur on NovaSeq 6000 Instruments utilizing sequencing-by-synthesis kits to produce 151 bp paired-end reads.

### Analysis of Whole Genome Sequencing

Genomes sequenced to at least ∼30x coverage were assessed with NGS QC Toolkit (v2.3.1), aligned to the reference genome GRCHG38 using BWA-MEM v0.7.1.5r1140, sorted and deduplicated using picard, recalibrated using known sites taken from the latest dbSNP released on 05-14-20 with BaseRecalibrator, and indexed with samtools. Germline variants in reference samples were called from sorted analysis ready BAM files using HaplotypeCaller and somatic mutations arising in resistant clones were called against the original barcoded H460 cell line using a combination of three variant callers: Mutect2, VarScan2, and MuSE according to best practices^1^. For Mutect2, variants were called with max_alt_alleles_in_normal_count raised to 10e6 and max_alt_allele_in_normal_fraction set at 0.05. Individual VCF files were hard filtered using the following thresholds: FS>30.0, QD<5.0, DP<10.0, GQ<20.0 with a cluster-window-size of 35. To filter for variants that accumulated during the clonal expansion step, we only considered somatic mutations with a variant allele frequency (VAF) greater than 0.2 or less than 0.7. We removed SNVs and Indels that had minor allele frequency (MAF) of 1% or higher in either 1000Genomes (phase 3) or gnomAD (r2.0.1), and SVs that overlapped DGV and 1000Genomes (phase3). VCFs were then annotated with Ensembl Variant Effect Predictor (VEP), and previously unidentified coding sequence variants were extracted with filter_VEP using the flags “not Existing_variation” and “Consequence is coding_sequence_variant”. Missense mutations co-occurring across resistant clones within the same gene were extracted by merging VCFs by gene name. Variants that passed all the above-mentioned filters were included in our final somatic call set. Copy number variation between resistant clones and a panel of normals generated from WGS data across five parental H460 cell samples was analyzed by both CNVKit and GATK. For GATK analysis, reads from individual resistant clones were collected using GATK CollectReadCounts. The panel of normals was used to call copy ratios and denoise using GATK DenoiseReadCounts. Denoised copy-number ratios were plotted per-chromosome. Variants identified by WGS within the OXA1L gene were validated by PCR amplification of the OXA1L gene using oligos OXA1L_F and OXA1L_R and sanger sequencing of the purified OXA1L PCR product using oligos OXA1L 1S-10S. For PCR amplification of OXA1L gene, 50 uL PCR reactions using 250 ng of genomic DNA purified from each clone using purelink genomic DNA kit was mixed with 2.5 μL of 10 μM OXA1L_F, 2.5 μL of 10 μM OXA1L_R, 10 μL of 5× Standard Phusion buffer, 1 μL of 10 mM dNTP mix, 0.5 μL Phusion polymerase and 31.5 μL of H2O and amplified using 34 cycles with the following sequence: 98°C 0:15, 98°C 0:10, 59°C 0:15, 72°C 2:30, and final extension 72°C 10:00.

OXA1L_F: 5′-CGCAAAAGCAAGTCCTCTTC-3′

OXA1L_R: 5′-GCTAGCTGCTGAAGGCTGAT-3′

Oxa1l FOR_1: 5′-GAA CCC AGG TTC GAG CTT -3′

Oxa1l FOR_2: 5′-TGG TGT TTC CTG GTT GGT TT -3′

Oxa1l FOR_3: 5′-GGC TAA CCT GGA AGA ACA AGA A -3′

Oxa1l FOR_4: 5′-AAG TAG TTG CAG AAG CTC TGG G -3′

Oxa1l FOR_5: 5′-GCA CAC CCA TGT GTT ACC TG -3′

Oxa1l FOR_6: 5′-CAG CCT CTC AAG TAG CTG GG -3′

Oxa1l FOR_7 : 5′-CAT TTA CTC CCT CAG CCG TC -3′

Oxa1l FOR_8 : 5′-GCA GCC AGG ATC CAC AAT -3′

Oxa1l FOR_9 : 5′-TCT ATA AAC CTC TCA TTC TCC CTG -3′

Oxa1l FOR_10 : 5′-AGT GCC AGG CCT GCA AAG -3′

Oxa1l FOR_11 : 5′-CTC CAA TTT GTT TTC CCT GG -3′

Oxa1l FOR_12 : 5′-CAG ACC TTT ACC CAC AAC CC -3′

Oxa1l FOR_13: 5′-ATA CCC AGC ATT TTG GGA GG -3′

Oxa1l FOR_14: 5′-ACT TTT GGG AGG CCA AGG -3′

Oxa1l REV_1: 5′-GGA GGA CAT TGC TAT CAC CG -3′

Oxa1l REV_2: 5′-TTT TGG AGA GCT GTG TGG AG -3′

Oxa1l REV_3: 5′-ATT CAG TAG CGA ACA CAA AGC A -3′

Oxa1l REV_4: 5′-GGC AGA GTG CAT CTA GGT ATC A -3′

Oxa1l REV_5: 5′-CAG CCA TCA AAG GAA GAA GA -3′

Oxa1l REV_7: 5′-CAA AAA GCT GAC AGG AGT GGA -3′

Oxa1l REV_8: 5′-CAC ACT CAA TAT GGT CTC CTG C -3′

Oxa1l REV_9: 5′-GGA AAT TTC ATG GGT ACT GGA -3′

Oxa1l REV_10: 5′-CCA TCA ACT CTT TCT CCA GCA -3′

Oxa1l REV_11: 5′-GTC ATG TAC AAC ACG CTG GG -3′

Oxa1l REV_12: 5′-TTG ACT TTG GTT TGC TGC TG -3′

Oxa1l REV_13: 5′-AGC AGA GAT GGC GTT TCC -3′

Oxa1l REV_15: 5′-GTG TGA GCC ACT TTG CCC -3′

OXA1L Crispr Site F: AGGACTAGGGAAAGGGGTCT

OXA1L Crispr Site R: GGCTACCCAGTGCTCTCTTA

### Stable Expression of Individual OXA1L Variant Constructs

OXA1L mutant or wildtype constructs were cloned into the pLenti6.3/V5-Dest plasmid (Thermofisher) and transduced into heterozygous H460 or homozygous H1975 cells using lentivirus particles at an MOI of 1. As a negative control, LacZ containing pLenti6.3/V5-Dest was transduced in a similar fashion. After 72 hours, medium containing 10 μg/ml blasticidin was added, and transduced cells were selected for 3-7 days. Expression of OXA1L was confirmed in by SDS–PAGE and immunoblotting with OXA1L (invitrogen PA5-42895) or V5 antibodies. For analysis of growth and clonogenic survival after transduction, virus was removed and medium containing 0.150-1 μM ASO2 and 10 μg/ml blasticidin was added and replaced every other day for the duration of the experiment. After 10 days culture in the presence of ASO2, wells were stained by crystal violet and imaged.

### Complementation of OXA1L Variant or Wildtype Constructs

OXA1L mutant or wildtype constructs cloned into the pLenti6.3/V5-Dest plasmid (Thermofisher) were transduced into clonal H460 OXA1L knockout cells, generated using the Oxa1L-1 gRNA 5′- GTTTTCCAGTCGAATCAGAG-3′ targeting exon 4, in puromycin containing medium. The cDNA harbored silent mutation c.60 C > G. Cells were grown in the presence of 10 and 2 μg/ml blasticidin and puromycin, respectively, to select transduced cells, and expression of OXA1L was confirmed by SDS– PAGE and immunoblotting with OXA1L (Invitrogen PA5-42895) antibodies. Clonal cell lines were selected based on ectopic OXA1L expression for follow up functional studies. Mitochondrial localization of OXA1L variants was analyzed by calculating pearson correlation between anti-V5 and anti-MT-CO2. Complete nucleotide sequences of the OXA1L complementation constructs are provided in Supplementary Table 4.

### Sample Preparation and RNA Sequencing

Total RNA was extracted from 80% confluent 10 cm plates in triplicate across the cell line panel used for this study. A subset of cells was treated with ASO2 for 6 hours prior to RNA extraction. RNA was extracted using purelink RNA extraction kit according to manufacturer’s protocol. Total RNA samples were prepared into RNAseq libraries using the NEBNext Ultra II Directional RNA Library Prep Kit for Illumina sequencers following manufacturer’s recommended protocol. Briefly, for each sample 100 ng total RNA was polyA selected, fragmented, and then converted to double stranded cDNA followed by ligation of sequencing adapters. The library was then PCR amplified 13 cycles using barcoded PCR primers, purified, and pooled before loading onto an Illumina NovaSeq S2 flowcell for 2 x 150 base paired-end sequencing to an average depth of 100x10^6^ reads per sample.

### Data Analysis of RNA Sequencing

NGS QC Toolkit (v2.3.1) was used to check the sequencing quality, and high-quality reads were aligned to a 151 bp hg38 library using STAR. The htseq-count script distributed with the HTSeq Python package (0.6.1) was employed for counting reads in genes considering the coding strands. For normalization across cell lines and in response to ASO1/ASO2 using trimmed mean of m values, the edgeR R script “EdgeR_MultiVariate.R” was employed. For variant calling, we used GATK package according to suggested RNASeq sample analysis. Briefly, duplicates were removed from aligned and sorted bam files using Picard MarkDuplicates. Cigar strings were split using SplitNCigarReads and indexed using samtools. Germline variants were called using HaplotypeCaller with –don’t-use-soft-clipped-bases and –stand-call-conf 20.0 flags. Variants were then filtered using VariantFiltration with FS>60, MQ<40.0, MQRankSum<-12.5, ReadPosRankSum<-8.0, QD<2.0 and DP<1000. VCF files were annotated using VEP, and coding sequences were extracted for some analysis. For comparison of variants across treated and control groups, Bedtools intersect was used to generate variant sets across replicates, and then plotted per chromosome using the python script “Compare_Variants_CHR.py”. For QTL analysis, individual VCFs were combined and converted to .bim, .bed and .fam files based on a per cell line basis. Plink –assoc was used to generate QTLs using sex as a covariate. Correlation analysis between missense mutations, RNA and protein expression were conducted using the custom python script “Correlation_Mutations_RNA.py” and “Correlation_Mutations_Protein.py” on merged data generated with the python script “Merge_Mutations_RNA_Protein.py”.

### Photolabeling and Target Engagement Studies

For gel-based experiments, cells were grown in 6-well plates to ∼80% confluence at the time of treatment. Cells were carefully washed with Dulbecco’s phosphate buffered saline (DPBS) and replenished with fresh serum-free media containing indicated probe, and, if applicable, competitors or DMSO vehicle. Following incubation at 37°C for 30 min, cells were directly exposed to 365 nm light for 10 minutes at 4°C. For negative control experiments without UV irradiation, cells were incubated at 4°C for 10 min under ambient light. For MS-based experiments, cell labeling was performed in a similar manner as described above. Modifications to this protocol included using isotopically ‘light’ and ‘heavy’ SILAC cells that were grown to ∼80% confluence prior to treatment in 10 cm plates. In probe-versus-control probe and probe-versus-probe experiments, isotopically light cells were treated with indicated fragment probe, while the heavy cells were treated with control or additional photoreactive probe to be compared, at indicated concentrations. In competition experiments, heavy and light cells were co-treated with the indicated FFF probe and competitor or DMSO, respectively. Following treatments and photocrosslinking, cells were harvested in cold DPBS by scraping, centrifuged (1,300 g, 3 min, 4°C), and pellets washed with cold DPBS (2X) and then aspirated. Pellets were either directly processed or snap frozen in liquid N2 and kept at −80°C until use.

### Preparation of Probe-labeled Proteome for Gel- and MS-based Protein Analyses

Cells pellets were lysed in cold 0.8% NP-40 Lysis Buffer (50 mM HEPES (pH 7.5), 150 mM NaCl, 0.8% Igepal, 5% glycerol and sonicated using a Branson Sonifier probe (10 pulses, 30% duty cycle, output setting = 4). For experiments requiring enrichment of mitochondria, cells were processed as described in the respirometry section. Protein concentration was determined using the DC Protein Assay (Bio-Rad) and absorbance read using a Tecan, Infinite F500 plate reader following manufacturer’s instructions. For SILAC experiments, isotopically heavy and light whole cell lysates were adjusted to 1.5 mg/mL and were then mixed in equal proportions (500 μL each) in cold DPBS.

### Gel-based Analysis of In Situ Photolabeling

Proteomes from treated cells were diluted to 1 mg/mL. To each sample (50 μL), 6 μL of a freshly prepared “click” reagent mixture containing 0.1 mM tris(benzyltriazolylmethyl)amine (TBTA) (3 μL/sample, 1.7 mM in 1:4 DMSO:t-ButOH), 1 mM CuSO4 (1 μL/sample, 50 mM in H2O), 25 μM tetramethylrhodamine (TAMRA) azide (1 μL/sample, 1.25 mM in DMSO), and freshly prepared 1 mM tris(2-carboxyethyl)phosphine HCl (TCEP) (1 μL/sample, 50 mM in H2O) was added to conjugate the fluorophore to probe-labeled proteins. Upon addition of the click mixture, each reaction was immediately mixed by vortexing and then allowed to react at ambient temperature for 1 hr before quenching the reactions with SDS loading buffer (4X stock, 17 μL). Proteins (25 μg total protein loaded per gel lane) were resolved using SDS-PAGE (10% acrylamide) and visualized by in-gel fluorescence on a Bio-Rad ChemiDoc MP flatbed fluorescence scanner. Gel fluorescence and imaging was processed using Image Lab (v 5.2.1) software.

### Preparation of TMT-Labeled Proteome for MS-based Analysis

Profiling experiments were adapted from methods previously reported (Niphakis et al., 2015). For SILAC experiments, heavy and light soluble proteomes (1.5 mg) were combined in 1 mL DPBS. A mixture of TBTA (60 μL/sample, 1.7 mM in 1:4 DMSO:t-BuOH), CuSO4 (20 μL/sample, 50 mM in H2O), TCEP (20 μL/sample, 50 mM in DPBS) and Biotin-N3 (10 μL/sample, 10 mM in DMSO) was added and each sample was rotated at room temperature. After 1 hr, the mixture was transferred to a 15 mL falcon tube and a cold 4:1 mixture (2.5 mL) of methanol (MeOH)/chloroform (CHCl3) was added followed by cold PBS (1 mL) on ice. The resulting mixture was centrifuged (5,000 x g, 10 min, 4°C) to fractionate the protein interphase from the organic and aqueous solvent layers. After washing the protein disc carefully with cold 1:1 MeOH:CHCl3 (3 × 1 mL), the protein disc was sonicated in cold 4:1 MeOH:CHCl3 (3 mL), and the remaining precipitate was pelleted by centrifugation (5,000 x g, 10 min, 4°C). The pellet was aspirated and resuspended in a freshly prepared solution of proteomics-grade urea (500 μL, 6 M in DPBS) containing 10 μL of 10% SDS and then dissolved by sonication. Disulfides were reduced by adding 50 μL of a 1:1 mixture containing TCEP (200 mM in DPBS) pre-neutralized with potassium carbonate (600 mM DPBS) for 30 min at 37°C. Reduced thiols were then alkylated by addition of iodoacetamide (70 μL of 400 mM in DPBS) for 30 min at ambient temperature protected from light. To each solution, 130 μL of 10% SDS (in DPBS) was added and then diluted to ∼0.2% SDS with DPBS (5.5 mL) and incubated with pre-equilibrated streptavidin agarose resin (100 μL 1:1 slurry, Pierce) for 1.5 hr at ambient temperature on a rotator. The streptavidin beads were collected by centrifugation (1,300 g, 5 min) and sequentially washed with 0.2% SDS in DPBS (1 × 5 mL), detergent-free DPBS (2 × 5 mL), and H2O (2 × 5 mL) to remove unbound protein, excess detergent, and small molecules. The resin was transferred to a Protein LoBind tube (Eppendorf) and bound proteins were digested on-bead overnight at 37°C in ∼200 μL total volume containing sequencing grade porcine trypsin (2 μg, Promega) in the presence of urea (2 M in DPBS) and CaCl2 (1 mM). The proteolyzed supernatant was transferred to a new Protein LoBind tube, acidified with formic acid (5% final) and stored at –20°C until analyzed.

### Preparation of Unenriched Proteomes for MS-based Protein Analyses

3x10 cm plates per cell line were grown in complete DMEM, treated with indicated compound or control and harvested at ∼80% confluence in cold DPBS by scraping. Cells were centrifuged (1,300 g, 3 min, 4°C), and pellets washed with cold DPBS (2X). Pellets were then snap frozen in liquid N2 and kept at −80°C until the day prior to analysis. Cell pellets were resuspended in 0.8% NP-40 Lysis Buffer (50 mM HEPES (pH 7.5), 150 mM NaCl, 0.8% Igepal, 5% glycerol, 1x protease inhibitor cocktail (Roche), and sonicated using a Branson Sonifier probe (3x10 pulses, 40% duty cycle, output setting = 4). Samples were spun down (1000xg for 10min) and reduced for 60 min at 37°C. Samples were alkylated with iodoacetamide (50 mM final) for 45 min in the dark and quenched for 15 min with DTT (5mM final) in the dark. Protein was isolated from the lysates via methanol-chloroform protein extraction. The isolated protein was reconstituted in 8M urea via sonication and spun down at 2,000xg for 5 min. A DC Protein Assay (Bio-Rad) was used to measure protein concentration of each sample in triplicate. 1 mg of each sample was digested overnight at 37 °C in 2 M urea in 200mM EPPS buffer containing sequencing grade porcine trypsin (Promega, V5111) in the presence of CaCl2 (1 mM). Samples were acidified with 20% acetic acid (pH was reduced to ∼2-3), desalted in C18 Sep-Pak columns (Waters) and eluates were dried via speedvac. Dried peptides were resuspended in 200mM EPPS pH 8.0 and peptide level was quantified using the microBCA Peptide Assay (Pierce) in triplicate. Anhydrous acetonitrile was added to 25 µg peptide in 35 µL EPPS to 30% final volume. 6 µL (20 µg/µL) of respective 10-plex TMT tag (Thermo Scientific, cat # 90110) was added and the reaction was incubated at room temperature for 1 hour with occasional vortex before quenching with 6 µL of 5% hydroxylamine for 15 min followed by 4 µL formic acid. 5 µg of each channel was combined, vacuum-centrifuged to near dryness, and reconstituted in Buffer A (95% H2O, 5% acetonitrile, 0.1% formic acid) prior to high pH fractionation.

### Preparation of Tandem Mass Tag (TMT) Labeled Samples for Multiplexed MS-based Analysis

After streptavidin enrichment, the beads were centrifuged (1,300 g, 5 min) and washed sequentially with 0.2% SDS in DPBS (1 x 5 mL), DPBS (2 x 5 mL) and 200mM EPPS (Sigma Aldrich, E9502, pH 8, 1 x 5 mL). The beads were transferred to a low-binding 1.5 mL microfuge tube (Axygen, CNT-1.5FL) and the enriched proteins were digested on-bead overnight at 37°C in ∼200 µL of 2 M urea in 200mM EPPS buffer containing 2 µg sequencing grade porcine trypsin (Promega, V5111) in the presence of CaCl2 (1 mM). The samples were centrifuged to separate the beads and supernatant, then anhydrous acetonitrile was added to the supernatant to 30% final volume. 6 µL (20 µg/µL) of respective 10-plex TMT tag (Thermo Scientific, cat # 90110) was added and the reaction was incubated at room temperature for 1 hour with occasional vortex before quenching with 6 µL of 5% hydroxylamine for 15 min followed by 4 µL formic acid. All 10-plex samples were vacuum-centrifuged to near dryness, reconstituted in Buffer A (95% H2O, 5% acetonitrile, 0.1% formic acid), combined and stored at -80°C until analysis.

### High pH Fractionation

The spin columns for high pH fractionation were pre-equilibrated prior to use. Briefly, the columns were placed in Eppendorf tubes (2 mL), spun down to remove the storage solution (5,000 g, 2 min), and washed with CH3CN (2 × 300 μL, 5,000 g, 2 min) and buffer A (2 × 300 μL, 95% H2O, 5% CH3CN, 0.1% FA, 5,000 g, 2 min). TMT labeled peptides were re-dissolved in buffer A (300 μL, 95% H2O, 5% CH3CN, 0.1% FA) and loaded onto pre-equilibrated spin columns for high pH fractionation. The columns were spun down (2,000 g, 2 min) and the flow through was used to wash the original Eppendorf tube and passed through the spin column again (2,000 g, 2 min). The column was then washed with buffer A (300 μL, 2,000 g, 2 min) and 10 mM aqueous NH4HCO3 containing 5% CH3CN (300 μL, 2,000 g, 2 min), and the flow through was discarded. The peptides were eluted from the spin column into fresh Eppendorf tubes (2.0 mL) with a series of 10 mM NH4HCO3 / CH3CN buffers (2000 g, 2 min). The following buffers were used for peptide elution (% CH3CN): 7.5, 10, 12.5, 15, 17.5, 20, 22.5, 25, 27.5, 30, 32.5, 35, 37.5, 40, 42.5, 45, 47.5, 50, 52.5, 55, 75. Every 7th fraction was combined into a new clean Eppendorf tube (2 mL) and the solvent was removed using SpeedVac vacuum concentrator. The resulting 7 combined fractions were re-suspended in buffer A (24 μL) and analyzed on the Orbitrap Fusion mass-spectrometer (5 μL injection volume).

### HPLC Fractionation

Desalted samples were resuspended in 500 μL buffer A (5% acetonitrile, 0.1% formic acid in milliQ water) and fractionated with Agilent HPLC into a 96 deep-well plate containing 20 μL of 20% formic acid to acidify the eluting peptides, as previously reported86. The peptides were eluted onto a capillary column (ZORBAX 300Extend-C18, 3.5 μm) and separated at a flow rate of 0.5 mL/min using the following gradient: 100% buffer A from 0-2 min, 0%–13% buffer B from 2-3 min, 13%–42% buffer B from 3-60 min, 42%–100% buffer B from 60-61 min, 100% buffer B from 61-65 min, 100%–0% buffer B from 65-66 min, 100% buffer A from 66-75 min, 0%–13% buffer B from 75-78 min, 13%–80% buffer B from 78-80 min, 80% buffer B from 80-85 min, 100% buffer A from 86-91 min, 0%–13% buffer B from 91-94 min, 13%–80% buffer B from 94-96 min, 80% buffer B from 96-101 min, and 80%–0% buffer B from 101-102 min (buffer A: 10 mM aqueous NH4HCO3; buffer B: acetonitrile). The plates were evaporated to dryness using SpeedVac and peptides resuspended in 80% acetonitrile, with 0.1% formic acid and combined to a total of 12 fractions (e.g., fraction1= well 1A+ 1B…1H, fraction 2= well 2A+2B….2H) (3x300 μL/column). Samples were SpeedVac to dryness and the resulting 12 fractions were re-suspended in buffer A (5% acetonitrile, 0.1% formic acid) and analyzed by mass spectrometry.

### Liquid Chromatography-Mass-Spectrometry (LC-MS) Analysis

Samples were analyzed by liquid chromatography tandem mass-spectrometry using an Orbitrap Fusion mass spectrometer (Thermo Scientific) coupled to an UltiMate 3000 Series Rapid Separation LC system and autosampler (Thermo Scientific Dionex). The peptides were eluted onto a capillary column (75 μm inner diameter fused silica, packed with C18 (Waters, Acquity BEH C18, 1.7 μm, 25 cm) and separated at a flow rate of 0.25 μL/min using the following gradient: 5% buffer B in buffer A from 0-15 min, 5%–35% buffer B from 15-155 min, 35%–95% buffer B from 155-160 min, 95% buffer B from 160-169 min, 95%–5% buffer B from 169-170 min, and 5% buffer B from 170-200 min (buffer A: 95% H2O, 5% acetonitrile, 0.1% FA; buffer B: 5% H2O, 95% CH3CN, 0.1% FA). The voltage applied to the nano-LC electrospray ionization source was 1.9 kV. Data was acquired using an MS3-based TMT method adapted from Wang et al. (2019). Briefly, the scan sequence began with an MS1 master scan (Orbitrap analysis, resolution 120,000, 400−1700 m/z, RF lens 60%, automatic gain control [AGC] target 2E5, maximum injection time 50 ms, centroid mode) with dynamic exclusion enabled (repeat count 1, duration 15 s). The top ten precursors were then selected for MS2/MS3 analysis. MS2 analysis consisted of: quadrupole isolation (isolation window 0.7) of precursor ion followed by collision-induced dissociation (CID) in the ion trap (AGC 1.8E4, normalized collision energy 35%, maximum injection time 120 ms). Following the acquisition of each MS2 spectrum, synchronous precursor selection (SPS) enabled the selection of up to 10 MS2 fragment ions for MS3 analysis. MS3 precursors were fragmented by HCD and analyzed using the Orbitrap (collision energy 55%, AGC 1.5E5, maximum injection time 120 ms, resolution was 50,000). For MS3 analysis, we used charge state–dependent isolation windows. For charge state z = 2, the MS isolation window was set at 1.2; for z = 3-6, the MS isolation window was set at 0.7. The MS2 and MS3 files were extracted from the raw files using RAW Converter (version 1.1.0.22; available at http://fields.scripps.edu/rawconv/), uploaded to Integrated Proteomics Pipeline (IP2), and searched using the ProLuCID algorithm (publicly available at http://fields.scripps.edu/downloads.php) using a reverse concatenated, non-redundant variant of the Human UniProt database (release-2012_11). N-termini and lysine residues were also searched with a static modification corresponding to the TMT tag (+229.1629 Da). Peptides were required to be at least 6 amino acids long, to have at least one tryptic terminus, and to contain the DTB modification. ProLuCID data was filtered through DTASelect (version 2.0) to achieve a peptide false-positive rate below 1%.

### TMT-ABPP Ratio Calculation for Target Engagement Studies

At the individual TMT experiment level, the following filters were applied to remove low-quality peptides: removal of non-unique peptides, removal of half-tryptic peptides, removal of peptides with more than one internal missed cleavage site, removal of peptides with low (< 10,000) sum of reporter ion intensities in both expanded or activated channels, removal of peptides with high variation (coefficient of variance > 0.5) between the replicate expanded or activated channels if their sum of reporter ion intensities is greater than 5,000. R values (For Competition based studies) for each peptide were calculated using the average reporter ion intensities of activated and expanded TMT channels.

### Analysis of TMT-quantified Whole Proteomes

At the individual experiment level, the following filters were applied to remove low-quality peptides: removal of non-unique peptides, removal of half-tryptic peptides, removal of peptides with more than one internal missed cleavage site, removal of peptides with low (< 10,000) sum of reporter ion intensities in both expanded or activated channels, removal of peptides with high variation (coefficient of variance > 0.5) between the replicate channels if their sum of reporter ion intensities is greater than 5,000. Proteins were required to have at least three unique peptides (unique sequences, ignoring salt pump steps, charge states, modifications, etc.) and that the combined peptide ratios possessed a standard deviation of less than 10. Ratios meeting these criteria were then and quantified by summing reporter ion intensities across all matching PSMs and normalized to the highest signal channel per protein. Each channel was then median swept, or for comparison with RNA sequencing datasets, protein level quantitation was normalized by trimmed mean of m values, as described in the RNA sequencing data analysis section. For reporting protein level changes, datasets were averaged across biological replicates from the same cell line and experimental conditions.

### Metabolomics Sample Preparation, Mass Spectrometry and Data Analysis

Steady-State Metabolite Extraction: cells were seeded in 6-cm plates at densities so that cells would reach ∼70% confluence after 24 hours based on their calculated doubling times in each condition (Supplemental Table S1). Samples were plated in triplicate for metabolite extraction. The following day, basal medium was removed and replaced with isotope labeled medium or control and treated with experimental compounds for a time course (0-12 hours) or standard 6-hour incubation (**Supplementary Figure 3**). Post-treatment, medium was removed, plates were immediately placed on dry ice and polar metabolites were extracted directly on the dish using 1 mL ice-cold 80% methanol containing applicable internal standards. Plates were then transferred to the -80°C freezer and extracted for 15 minutes. Cells were scraped into the solvent on dry ice, transferred to Eppendorf tubes, and centrifuged at 20,000xg for 10 min at 4°C. The supernatant was then split into two new Eppendorf tubes for technical replicates, dried for four hours at room temp using a savant speedvac (Thermo Scientific) and stored at -80°C until analysis. Prior to mass spectrometry, samples were diluted in 10 µL of HPLC grade H20, followed by 10 µL 50:50 HPLC grade Methanol/Acetonitrile, samples were quickly centrifuged, and supernatant was diluted into 80 µL methanol/acetonitrile/water. 5 µL of this final solution was injected to LC-MS for analysis.

Metabolites were analyzed using either a hydrophilic interaction liquid chromatography tandem mass spectrometry (HILIC-MS) method using an Xbridge amide column (100 × 2.1 mm i.d., 3.5 µm; Waters), a polar end-capped reverse phase method using a Synergi Hydro-RP column, or reverse phase method using a C18 column coupled to an Agilent 6460 QQQ. For the HILIC method, the mobile phase A contained 20 mM ammonium acetate and 15 mM ammonium hydroxide in water with 3% acetonitrile, pH 9.0 and mobile phase B was acetonitrile. Linear gradients were: 0 min, 85% B; 1.5 min, 85% B, 5.5 min, 35% B; 10min, 35% B, 10.5 min, 35% B, 14.5 min, 35% B, 15 min, 85% B, and 20 min, 85% B. The flow rate was 0.15 ml/min from 0 to 10 min and 15 to 20 min, and 0.3 ml/min from 10.5 to 14.5 min. For the polar end-capped reverse phase method, extracts (10 µL, prepared as above) were injected onto a Synergi 4 µm Hydro-RP 80 Å LC Column (150 x 4.6 mm, Phenomenex, 00F-4375-E0). The column was eluted at a flow rate of 1.5 mL/min using a mobile phase A (10% MeOH in Water) and mobile phase B (10% Water in MeOH). Linear gradients were 5 minutes, 100% mobile phase A, followed by a 20 min linear gradient to 100% mobile phase B and held 10 minutes at 100% mobile phase B, returned to 100% mobile phase A over 10 minutes and held for an additional 10 minutes. All solvents were LC-MS grade and purchased from Fisher Scientific.

For the reverse phase method analyzing NAD/NADH metabolome, mammalian cell pellets were washed once in ice-cold potassium buffered saline. Cells were resuspended in 300 μL of a 75% ethanol/25% 10 mM HEPES, pH 7.1 v/v (buffered ethanol) solution, preheated to 80 °C. Samples were shaken at 1000 rpm in an 80 °C block for three minutes. Soluble metabolites were separated from particulate by centrifugation (10 min, 16,000xg). Both the particulate and soluble metabolites were dried by speed vacuum at 40 °C. Samples (10µL) were injected onto an onto a Agilent Poroshell 120 EC-C18 pre-column (2.1 x 5 mm, 2.7 μm, Chrom Tech, Apple Valley, MN) attached to an Agilent Poroshell 120 EC-C18 analytical column (2.1 x 100 mm, 2.7 μm, Chrom Tech, Apple Valley, MN) and the column was eluted at a flow rate of 250 µL/min starting with 5% mobile phase B (10% Water in Acetonitrile and 0.1% formic acid) and 95% mobile phase A (10% Acetonitrile in 90% Water and 0.1% formic acid) for 2 minutes followed by a linear gradient to 40% mobile phase B (acetonitrile with 0.1% formic acid) over 10 minutes. Solvent B was then increased to 90% mobile phase B over 1 minute and held for 2 minutes, and returned to 5% mobile phase B over 1 minute and held for an additional 10 minutes.

All MS analyses are carried out using AJS electrospray ionization, with sheath gas flow of 12 L/min, Nebulizer pressure of 50 psi, sheath gas temp of 375°C, Capillary voltage 3.5 kV, nozzle voltage 1 kV, auxiliary gas 9 L/min, capillary temperature 100°C, and heater temperature 325°C. Peak identities were confirmed matching masses and retention times to authenticate reference standards. Less than ∼100 MRM transitions were optimized per dynamic MRM method. Peak widths were filtered using 0.1-minute thresholds. For tracing studies, masses for 15N-isotopologues were assessed on every targeted metabolite containing nitrogen atom(s). To confirm isotopologue peaks, mass spectrum from control samples (not treated with metabolite isotopes) were scanned for the same 15N-isotopologues to subtract out the natural isotope abundance of 15N-metabolites. LC-MS/MS method was validated using pure compounds alone and in a complex mixture to ascertain retention time. Peaks meeting S/N and retention time thresholds were integrated. Integrated signal intensities were normalized to isotopically labeled standards included in the extraction buffer, and then to total protein content from the extract measured by resuspension in RIPA buffer and analysis by DC assay. For quality control a standard metabolite mix was run at the end of each run. For Urea cycle metabolites, isotopically labelled internal standards were Serine, Proline, Arginine, Aspartate, Fumarate, Nicotinamide, dCTP, and Uridine. For pyrimidine focused metabolomics method, isotopically labelled internal standards were Uridine, Cytidine, UMP, UTP, CTP, dCTP, ATP, and GTP.

### High Content Imaging of Mitochondria

Cells were plated on clear bottomed CellCarrier 96-well plates at 5000 cells per well in complete MEM lacking phenol red and allowed to adhere overnight. The following day cells were treated with ASO2 or control, over five doses ranging from 100 nM-1 uM for the indicated time. Cells were stained with 500 nM Mitotracker orange CMTM Ros (Invitrogen, M22426) diluted in PBS added directly to the ASO2 containing medium, followed by Hoechst 33342 at a final concentration of 2 drops/ml (ThermoFisher, Cat# R37605) and Alexa-647 conjugated wheat germ agglutinin. Cells were fixed by addition of 15 uL 37% formaldehyde (final concentration of 4%) added directly to labeling medium for 30 minutes at room temperature. Medium was removed and cells were washed twice with PBS. For experiments where CMTMRos signal is normalized to mitochondrial content, fixed cells were permeabilized, antibodies for MT-CO2 were added, and plates were washed 3x with PBS. Anti-mouse Alexa 488 conjugated secondary antibodies were added for 1 hour and plates were washed 3x with PBS. Plates were imaged on a CX5 high content imager using Thermo Scientific HCS Studio 4.0 Cell Analysis Software at 10x magnification using the 386/440, 485/521, and 650/694 LED light source. Hoechst signal was used for autofocus and 9 images were collected per well. We used cellprofiler to assess total cell count per well based on Hoechst staining and mask the CMTMRos signal to the plasma membrane based on wheat germ agglutinin signal.

### Time-resolved Assessment of Mitochondrial Membrane Potential (ΔΨm) in Living Cells

PC3 or H460 cells were plated onto 12- or 27-mm Nunc Glass Bottom Dishes at 20% confluence the night prior to imaging. The following day, medium was replaced with MEM lacking phenol red supplemented with pyruvate and glutamine and plates were transferred to a ZEISS LSM 880 laser scanning confocal microscope equipped with an incubator equilibrated to 37°C and 5% CO2 for 20 minutes prior to imaging. Tetramethyl Rhodamine Methyl Ester (TMRE) was added directly to the medium at a final concentration of 10 nM and allowed to equilibrate for 5 minutes prior to image acquisition, with the dye remaining in medium throughout the experiment. Plates were imaged every minute across four z-planes using a C-Apochromat 63×/1.2 W objective with a field of view of approximately 150 × 150 µm. Images were acquired at a resolution of 512 × 512 pixels (0.293 µm/pixel), with the confocal pinhole set to 1 Airy unit (AU), and a pixel dwell time of approximately 1.5 µs. TMRE was excited using a 561nm laser line and Hoechst was excited using a 405 nm laser line, with laser power settings between 1-3%, which did not induce phototoxicity over the 1 hour timeframe. Spectral filtering of emission bands was limited to 460/60 for Hoechst, 550-650 nm for TMRE. After collecting images for an initial 10-minute period, cells were treated with ASO2 at 100 nM for the indicated time and imaged for an additional 50 minutes. To validate that TMRE was used at nonquenching concentrations, we treated control plates of both H460 and PC3 cells with oligomycin at 1 µM or FCCP at 10 μM and observed the expected increase (>1.3-fold) and decrease in TMRE intensity across both cell lines^2^.

### Analysis of Cell Cycle and BrdU Staining

Cells were plated on clear bottomed CellCarrier 96-well plates at ∼5000 cells per well depending upon proliferation rate in complete RPMI lacking phenol red and allowed to adhere overnight. The following day cells were treated with compound over a dose-response range for 24 hours. After 24 hours, medium was replaced with medium containing 0.03 mg/ml BrdU and the equivalent concentration of compound and labeled for 1 hour at 37°C and 5% CO_2_. For analysis of replication after cell cycle arrest from ASO2, medium was replaced with medium containing 0.03 mg/ml BrdU without ASO2 or analogues, and allowed to recover for 1-12 hours. After 1 hour, the plate was washed 2x with 150 uL PBS per well and fixed and permeabilized for 10 minutes with pre-chilled methanol. Methanol was removed and the plate washed twice with PBS. After washing, 80 uL 1.5 N HCl was added to each well and BrdU was made accessible in 30 minutes. Next, the plate was washed with PBS and 50 µL of Alexa Fluor 488 conjugated Anti-BrdU (R&D Systems, Cat IC7225G) diluted 1:400 in 5% BSA in PBS was added per well, the plate was sealed with reflective plate covers and incubated overnight at 4°C on a rocking plate. The following day, antibody was removed and the plate washed 2x with cold PBS for five minutes each. Cells were stained with Hoechst 33342 diluted 2 drops/ml (ThermoFisher, Cat# R37605) for one hour and washed twice with PBS. Plates were imaged on a CX5 high content imager using Thermo Scientific HCS Studio 4.0 Cell Analysis Software at 20x magnification using the 386/440 and 485/521 LED light source. Hoechst signal was used for autofocus and 9 images were collected per well.

### High-content Fluorescence Imaging Coupled Metabolic Flux Assay

The oxygen consumption and extracellular acidification rate across the 10-cell line panel was measured on a Seahorse XFe96 instrument. To account for differences in growth rate, cell density at confluence and error during plating, a protocol that uses cell count to normalize OCR and ECAR was optimized. Titrations of each cell line were first assessed for (1) an ECAR value of at least 10 mpH/min, which is the low end of a potential linear detection range, (2) retained morphology of the plated cells by visual inspection/microscopy, and (3) a cell density that lies within the linear range of a graph of cell seeding density versus ECAR values (**Supplementary Figure 2**). In addition, the concentration of ASO2 needed to induce 50% inhibition or induction of OCR and ECAR respectively, was assayed to verify saturating concentrations to use across cell lines (**Supplementary Figure 2**). For this assessment, cells were plated on XFe96 plates at a density ranging from 2,000 to 20,000 cells per well. Two days after plating, all cell lines were equilibrated in serum-free DMEM (Sigma-Aldrich D5030) containing 25 mM glucose, 1 mM sodium pyruvate, 2 mM glutamine and 5 mM HEPES pH 7.4 for 1 h before a mitochondrial stress test was performed consisting of 3 min cycles of mixing and 2 min cycles of measurements. Basal respiration rates were measured, followed by sequential injections of oligomycin (2 μM), FCCP (1 μM) and rotenone (2 μM) plus antimycin A (RAA, 2 μM). To measure the acute response to ASO2 active and inactive analogues, compounds were injected using one of the ports after measurements of basal respiratory rates were complete across an eight point concentration range (**Supplementary Figure 2**). Using the cell dilutions assessed in this fashion, oxygen consumption and extracellular acidification in response to ASO2 was assessed across the cell line panel as described above. After respirometry, cells were fixed by addition of 30 uL 37% formaldehyde for 30 minutes, washed twice with PBS, stained with Hoechst 33342 diluted 2 drops/ml (ThermoFisher, Cat# R37605) for one hour and washed twice with PBS and imaged in 100 uL PBS after. Plates were imaged on a CX5 high content imager using Thermo Scientific HCS Studio 4.0 Cell Analysis Software at 2x magnification using the 386/440 and 485/521 LED light source. Hoechst signal was used for autofocus and 1 image was collected per well. We used CellProfiler to assess total cell count per well based on Hoechst staining to mask individual cells. Oxygen consumption and extracellular acidification was normalized to the total number of cells identified in this field of view. For calculation of mitochondrial OCR (mitoOCR) and glycolytic ECAR (glycol ECAR), we used the following equations with a BF factor of 2.6 mM/pH and Kvol of 1.60 where Rot/AA represents values after treatment with rotenone and antimycin a.

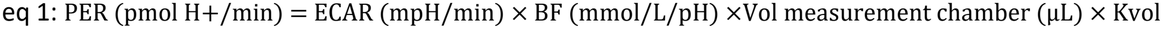

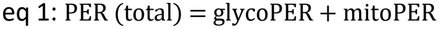

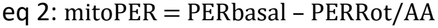

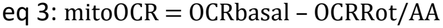

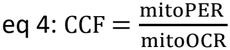

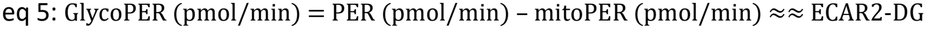

### Establishment of H460 ρ° Cells Lacking Mitochondrial DNA

ρ° cells were generated by serial passage in the presence of ethidium bromide as previously described^3^. Briefly, H460 cells were cultured on 10 cm plates in complete RPMI medium supplemented with pyruvate and 50 μg /ml uridine. Additionally, 80 ng/ml ethidium bromide was added and medium was changed daily until cells were ∼70% confluent. Once confluent, cells were passaged by 1:5 dilution. In this fashion, cells were cultured for two months at which point mitochondrial abundance and integrity was assessed by PCR reaction of the tRNA-Leu gene and the nuclear polʏ gene as a positive control from purified DNA. Additionally, western blotting from whole cell lysates for the mitochondrial encoded inner mitochondrial membrane proteins MT-CO2 and MT-ND1, nuclear encoded inner mitochondrial membrane protein SDHA, nuclear encoded outer mitochondrial membrane protein VDAC1, and cytosolic control GAPDH.

tRNA-Leu For: 5′-GATGGCAGAGCCCGGTAATCGC-3′

tRNA-Leu Rev: 5′-TAAGCATTAGGAATGCCATTGCC-3′

polʏ For: 5′-AGCGACGGGCAGCGGCGGCGGCA-3′

polʏ For: 5′-CCCTCCGAGGATAGCACTTGCGGC-3′

### Enrichment of Mitochondria and Assessment of Mitochondrial Respiratory Chain Enzymatic Activities

Respiratory chain enzymatic activity was measured according to previously published procedures with minor modifications^4^. Mitochondria were enriched from 10x10 cm plates of 80% confluent H460 cells by sucrose gradient centrifugation. Cells were harvested by scraping into PBS, combined into 15 ml conical tubes, and pelleted at 1300xg for 5 minutes. Cell pellets were resuspended in 10 mL pre-chilled hypotonic tris buffer RSB and incubated for 10 minutes at room temp. 5 ml aliquots were separated into 5 mL glass dounce homogenizers and plasma membrane was disrupted using 15 strokes with a tight-fitting pestle. 1 mL aliquots were transferred to 1.6 ml Eppendorf tubes and 0.75 ml of 2.5x sucrose MS buffer was added. Nuclei and cell debris were pelleted at 1300 x g for 5 minutes and supernatant was transferred to a new 1.5 ml Eppendorf tube. This centrifugation was repeated two additional times followed by centrifugation at 13,000 x g for 15 minutes. The supernatant was discarded, and mitochondria were resuspended in 1 mL 1x sucrose MS buffer and centrifuged again at 13,000 x g for 10 minutes. This centrifugation was repeated, and mitochondrial aliquots were resuspended in 100 uL of 10 mM ice-cold hypotonic Tris buffer (pH 7.6), snap frozen in liquid nitrogen and stored at -80°C for no more than 1 month prior to biochemical assay.

For measurement of respiratory chain enzymatic activity, reduced cytochrome c was prepared on the day of experiment, by dilution of 12.5 mg of oxidized cytochrome c into 1 ml 20 mM potassium phosphate buffer (pH 7.0) and addition of several grains of sodium dithionate. Reduction was validated by measurement of the ratio of 550/565 nM absorbance at 20 µM in 20 mM potassium phosphate buffer and was used if the ratio was greater than 4-5, and if addition of 1 µL dilute ferricyanide decreased 550 nM absorbance ≥2-fold. Decylubiquinone was reduced on the day of experiment by addition of potassium borohydride to 250 μl of 10 mM DUB in ethanol, 0.1 M HCl was added until the solution was colorless, the sample was spun at 10,000g for 1 min and transferred into a new 500-μl tube. The pH of the decylubiquinol solution was adjusted to 2-3 with 1 M HCl and kept on ice protected from light until use. H460 mitochondrial aliquots were diluted to 1 mg/ml in 20 mM potassium phosphate buffer and flash froze/thawed three times in liquid nitrogen to permeabilize mitochondrial membranes for complex I enzymatic assay. For all other assays, mitochondrial samples were used without additional permeabilization. For each complex, enzymatic rates were determined at five concentrations of ASO2, saturating concentrations of a known inhibitor, or vehicle control as described^4^ according to eq. 9. All reactions were optimized for linearity with respect to substrates and mitochondrial concentrations of 2-30 µg for H460 cells, 2-20 µg for H2122 and 10-5-µg for PC3 cells. For complex I, reactions contained KH_2_PO_4_ 20 mM (pH 7.5), 10 μg mitochondria, fatty acid–free BSA 0.4%, 0.1 mM NADH, antimycin A 4 μM, and decylubiquinone 70 μM, with and without rotenone 2 μM. Absorbance of NADH was followed at 340 nm for 3 minutes at 1 second intervals. An extinction coefficient of NADH: 6220 L·mol^−1^·cm^−1^ was used to calculate enzymatic rate. For complex II, reactions contained KH_2_PO_4_ 20 mM (pH 7.5), 10 μg mitochondria, EDTA 2 mM, 1 mg/ml fatty acid–free BSA, 80 μM DCPIP, 4 μM rotenone, 0.2 mM ATP, 10 mM succinate, and 80 μM decylubiquinone, with and without ASO2 or 10 mM malonate (competitive inhibitor). Absorbance of DCPIP was followed at 600 nm for 3 min at 1 second intervals. An extinction coefficient of DCPIP: 12000 L·mol^−1^·cm^−1^ was used to calculate enzymatic rate. For complex III, reactions contained KH_2_PO_4_ 10 mM (pH 7.5), decylubiquinol 80 μM, oxidized cytochrome *c* 75 μM, rotenone 4 μM, ATP 200 μM, Tween-20 0.025%, and EDTA (pH 7.5) 0.1 mM, with and without antimycin A at 0.1 μg/mL. Absorbance of reduced cytochrome *c* was followed at 550 nm for 2 min at 1 second intervals. An extinction coefficient of DCPIP: 18500 L·mol^−1^·cm^−1^ was used to calculate enzymatic rate. For complex IV, reactions contained KH_2_PO_4_ 40 mM (pH 7.0), 10 μg mitochondria, reduced cytochrome c 60 μM and 0.25 M sucrose. Absorbance of reduced cytochrome *c* was followed at 550 nm for 3 min at 1 second intervals. An extinction coefficient of DCPIP: 18500 L·mol−1·cm−1 was used to calculate enzymatic rate.

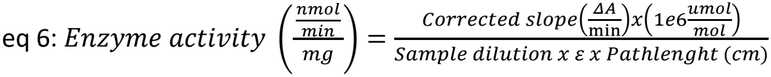

### Analysis of FRA16D and Microsatellite Instability

Identification of FRA16D occurrence was conducted by duplexed PCR reaction according to previous methods^5^. Briefly, FRA16D was amplified using STSG-10102 primers in conjunction with primers for the dystrophin gene using primers DMD Pm primers. PCR products were separated on 3% agarose gel and imaged by staining with ethidium bromide.

STSG-10102 For: 5′-CAGACCACCATATTTGTCCTAGG-3′

STSG-10102 Rev: 5′-TGCAGAATCATAAAACTCGGG-3′

DMD For: 5′-GAAGATCTAGACAGTGGATACATAACAAATGCATG-3′

DMD Rev: 5′-TTCTCCGAAGGTAATTGCCTCCCAGATCTGAGTCC-3′

### Measurement of Growth Rate Inhibition Metrics

Growth rate inhibition metrics were measured according to previously published procedures with minor differences^6^. Briefly, GFP or RFP labeled cells were plated on clear bottomed CellCarrier 96-well plates at 5000 cells per well in complete DMEM lacking phenol red and allowed to adhere overnight. The following day cells were treated with compounds over a dose-response range and imaged every 24 hours on a CX5 high content imager using Thermo Scientific HCS Studio 4.0 Cell Analysis Software at 2x magnification using the 485/521 LED and brightfield light source. GFP or RFP signal was used for autofocus. Both GFP/RFP and brightfield images were used to calculate cell counts using the CellProfiler script “Cell_Count_Time.cpproj”. Cell counts for each compound, concentration and relevant control treatment were measured in triplicate at four 24 hour intervals with each cell and control having ≥3 biological replicates. Normalization to untreated control, and calculation of growth rate inhibition metrics using sigmoidal curve fitting, and integration was calculated according to the following equations, and implemented with the python script “Growth_Rate_Inhibition_Plot.py”.

In general, cell count values at each of the four time points were normalized to t_0_, and used to fit an exponential curve based on the equation 6, where x cell count at time t (c,t), a is the initial cell count at t0, GR is the exponential growth rate constant, and b is a constant used to shift the curve based on differences in initial cell count across experiments and biological replicates.

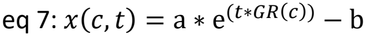

Growth rate constants at each concentration k(c), were then normalized to the growth rate of untreated controls k(0) and used to calculate GR values via equation 8, and used to fit a sigmoidal curve to calculate the concentration of drug at which GR(c) = 0.5, GR_50_.

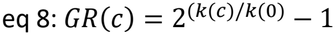

To calculate GR values across a subset of timepoints, cell count values at two or more timepoints x(c,t+Δt) and x(c,t-Δt) were used to calculate GR values based on equation 7.

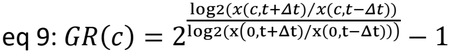

In addition to using the time course cell count assay, endpoint measurement of ATP content using the celltiterglo assay was normalized to the doubling time of untreated control cells to calculate growth rate inhibition where indicated. The untreated doubling T_d_ = ln(2)/k(0) was measured in independent experiments and GR values were calculated based on the following equation:

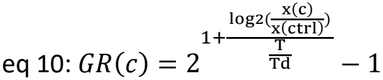

The GR_50_ value is the concentration of drug at which GR(c) = 0.5. If the value for GR(c) does not reach 0.5, GR_50_ was set to the highest concentration of drug tested (Supplementary Table 1). The GRmax is the maximum effect of the drug at the highest tested concentration and lies between −1 and 1; a value of 0 corresponds to a fully cytostatic response, and a negative value corresponds to a cytotoxic response. For time course data, all metrics are evaluated at each time point individually. The area under the dose response curve (GR_AUC_), was calculated by integrating the dose–response curve over the range of tested concentrations using -1 (fully cytotoxic) as the bottom of the integral.

### Measurement of Proliferation Over Extended Time

Adherent GFP labeled cell lines growing in log phase were trypsinized, counted, and plated onto 6 well dishes (Corning) in 2 mL complete DMEM and incubated overnight. Initial seeding density was chosen based on relative doubling time for each cell line, but in general was around 1000 cells/well. The following day, one plate of cells was counted to determine the initial cell number at the time of treatment. Cells were washed 2 times with 2 mL phosphate buffered saline (PBS) and 4 mL media premixed with the indicated compounds added. For comparison of proliferation in the presence of galactose versus glucose, DMEM lacking glucose was supplemented with 10 mM glucose or galactose, 10% dialyzed FBS, 1 mM sodium pyruvate, 50 μg/mL uridine, and 100 U/mL penicillin/streptomycin. For all conditions, the seeding densities allowed exponential proliferation over the time course of the experiment. The plates were imaged every 24 hours on a CX5 high content imager using Thermo Scientific HCS Studio 4.0 Cell Analysis Software at 2x magnification using the 485/521 LED and brightfield light source. GFP signal was used for autofocus. Images were used to calculate cell count using the CellProfiler script “Cell_Count_Time.cpproj”. Cell counts for each compound, concentration and relevant control treatment were measured in triplicate at four 24 hour intervals and ≥3 biological replicates. Cumulative doublings were calculated from cell count using the following formula:

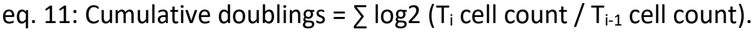

### Analysis of Viability (ATP) by CellTiter Glo

Cells were plated on 96-well plates at concentrations optimized based on proliferation rate of each cell line in 200 μl of complete DMEM supplemented with 10% fetal bovine serum (FBS, Omega Scientific), L-glutamine (2 mM), 1x Non-essential amino acids and pyruvate (1 mM). 12 to 24 hours after plating, 1 μL of each compound dilution series were transferred to the plates using a multichannel pipette. This yielded final drug concentration range of 1 µM to 0.5 nM (10-point dose response assay) by 3-fold serial dilutions, and a final DMSO concentration of under 0.5%. The cell–compound mixtures were incubated for 72 hours. Following incubation, cell numbers were determined by measuring the amount of ATP per well using Cell Titer Glo (Promega). Luminescence/well was measured using a Tecan, Infinite F500 plate reader following manufacturer’s instructions. For every cell line and plate, compounds were tested in triplicate and validated at multiple times across a three year timespan yielding additional replicate values. On all plates, wells containing vehicle only or the general cytotoxic antimitotic Paclitaxel (10 nM) were also included. Raw values were normalized to the mean of vehicle wells and where indicated, the mean of the Paclitaxel positive control. Dose-response curves were fit using a four-parameter sigmoidal variable slope model, using a lower bound of less than 50%. For cell lines where a decrease in 50% was not attained, but data were of high quality, we set the IC_50_ values to the highest concentration tested over the 10-point dose range, which was used to calculate correlation with proteomic, transcriptomic, or genomic datasets. Additionally, we calculated a parameter AUC representing the area under the relative viability curve, defined as the sum of measured responses (relative viability) at all tested concentrations of the drug. Hence, AUC = 9 corresponds to an inactive compound, whereas smaller AUC values correspond to higher drug activities in inhibiting cell proliferation and/or inducing cell death. When multiple replicates of data on a drug or cell line combination are available, we used medians of the dose-response parameters estimated across replicates for the statistical analysis.

### Statistical Analysis of Association of Dose-response Parameters and Quantitative Omics Datasets

We assessed associations of each of the key dose-response parameters, log10 (EC50), log10 (IC50), Hill slope, Emax and AUC for the set of n = 4 drugs and m = 44 cell lines with copy number, transcript and proteomic data using a linear regression model weighted on concordance between the datasets. Only genes quantified across datasets were considered. We used Brown’s extension of the Fisher’s combined probability test^7^ to combine Benjamini and Hochberg corrected P-Values, which considers dependencies between datasets, and thus provides a conservative estimates of significance for genes that are supported by multiple similar omics datasets. The integrated input gene list was then ranked by decreasing significance and filtered using a lenient cut-off, designed to capture candidate genes with sub-significant signals while discarding the bulk of insignificant genes (unadjusted Brown P gene < 0.1). To calculate the weights for genes within this list, the mean and SD of the expression values across cell lines was compared using. This list is shown in Supplementary Table S2. To test whether the concordance between protein, transcript and copy number variation is related to a biological function, we used the RECON2 genome scale model, based on Flux balance analysis (FBA), to characterize genes significantly correlated with drug sensitivity using the COBRApy package (Supplementary Methods 7.5, Supplementary Table 5). We used Partial Least Squares regression to maximize the covariance between datasets and the PLS components were used to weight.

### DNA Fiber Spreading

DNA fibre spreading was performed as described previously^8^. In brief, subconfluent cells were sequentially labelled first with 10 µM 5-iodo-2’-deoxyuridine (IdU) and then with 100 µM 5-chloro-2’-deoxyuridine (CldU) for the indicated times. One thousand cells were loaded onto a glass slide (StarFrost) and lysed with spreading buffer (200 mM Tris-HCl pH 7.5, 50 mM EDTA, 0.5% SDS) by gently stirring with a pipette tip. The slides were tilted slightly and the surface tension of the drops was disrupted with a pipette tip. The drops were allowed to run down the slides slowly, then air dried, fixed in 3:1 methanol:acetic acid for 10 min, and allowed to dry. Glass slides were processed for immunostaining with mouse anti-BrdU to detect IdU, rat anti-BrdU to detect CldU, mouse anti-ssDNA antibodies (see Supplementary Information for details) and corresponding secondary antibodies conjugated to various Alexa Fluor dyes. Nascent DNA fibres were visualized by using immunofluorescence microscopy (Leica DM6000 or Zeiss ApoTome). The acquired DNA fibre images were analysed by using MetaMorph Microscopy Automation and Image Analysis Software (Molecular Devices). Statistical analysis was performed with GraphPad Prism (GraphPad Software) using two-sided Mann–Whitney rank sum test.

### DNA Isolation and Determination of mtDNA Levels by qPCR

Total DNA was extracted and purified using purelink genomic DNA mini kit following the manufacturer’s instructions including RNase treatment. The purity and quantity of DNA were evaluated by NanoDrop (Thermo Scientific) and 5–10 ng/μL DNA was analysed by qPCR. qPCR was carried out using the Taqman 2× Universal PCR mastermix, No Amperase UNG (Applied Biosystems) and commercially available Taqman assay probes for human (COX1 (also known as MT-CO1) and nuclear DNA (18S).

### Cytogenetic Analysis

Cell cultures that were about 75% confluent were incubated with 300 μl Karymax (GIBCO/BRL) (i.e., 3 μg colcemid) for about 3 h. The cells were then rinsed once with PBS, dissociated by trypsin, harvested before spontaneous clumping set in, mixed with a small volume of complete medium, and centrifuged for 4 min at 750 rpm at room temperature, following a protocol of GIBCO/BRL. The cells were resuspended in 100–150 μl of the supernatant, mixed with 500 μl 0.075 M KCl (GIBCO/BRL), and 1 min later were mixed with another 3.5 ml of the hypotonic KCl solution. After a total of 6 min at room temperature the cells were centrifuged for 6 min as described above. The cells were then again resuspended in 500 μl of the supernatant and first mixed with 0.5 ml and, 1 min later, with another 3.5 ml of a solution of 3 vol of ethanol and 1 vol of acetic acid. After incubation at room temperature for 15 min the cells were centrifuged for 6 min as above. This procedure was repeated; the cells were then suspended in 0.5–1 ml of the ethanol–acetic acid solution, and aliquots were pipetted on the upper, long edge of a tilted microscope slide with a 10-μl Eppendorf pipette tip and immediately exposed to the steam from an 80 degree waterbath for 5–10 s. Slides were then dried on a hotplate until the fixative solution was completely evaporated. Slides were washed in a coplin jar with room temperature 2× SSC for5 min followed by 2x PBS and fixed in 1% formaldehyde solution for 10 min at room temperature. Slides were immediately dehydrated in 70, 80, and 100% ethanol solution for 1 min in each and Air-dried. 100 mL of denaturation solution was added, coversliped and then denatured on a 75°C heating block for 1.5 min. The coverslip was removed and the slides were immediately dehydrate in the 70, 80, and 100% ethanol series for 1 min in each and Air-dried. Probes for chromosome 14q11 (CEN14q11.2 ∼400kb, AbNova FC0121) and 16q23 (SureFISH 16q23.2 MAF DF, G101238R) were diluted in 10 µL hybridization buffer (89028827) and denatured at 80 c for 10 minutes. Metaphase spreads were then stained with the diluted probes on a 37 c hotplate, cover slipped, sealed and incubated overnight in a 37 c chamber. Slides were then washed with 2x SSC, and the cover slips were removed. Slides were then washed with formamide solution at 45 c, 1x SSC at 45 c, and tween-20 solution. Slides were then stained with DAPI at room temperature, dehydrated in 70, 80, and 100% ethanol solution for 1 min in each, air-dried and mounted in vectashield.

### Structural modeling and refinement of OXA1L 4S/5S variants

To evaluate how the OXA1L C-terminal serine-repeat polymorphism influences the structure of the mitoribosome-bound C-terminal region, matched 4S and 5S models were generated using the human OXA1L–mitoribosome cryo-EM structure (PDB 9S7D) as the experimental scaffold. Experimentally resolved OXA1L coordinates were retained, while the unresolved C-terminal linker containing the serine repeat was initially modeled using AlphaFold-derived coordinates. For the 5S variant, an additional serine was introduced into the repeat and downstream residues were renumbered while preserving the corresponding experimentally resolved C-terminal helix (CTH) coordinates. Because direct grafting of the modeled linker produced nonphysical peptide geometry at the junctions with the cryo-EM structure, the unresolved region was subjected to restrained molecular modeling. The local OXA1L C-terminal region was modeled with OpenMM using an AMBER protein force field, with residues corresponding to the unresolved linker allowed to move freely, residues immediately flanking the linker weakly restrained, and experimentally resolved OXA1L coordinates strongly restrained. Following energy minimization, independent restrained molecular-dynamics simulations were used to sample alternative linker conformations while maintaining the experimentally determined CTH structure. Candidate conformations were subsequently minimized and filtered for peptide-bond geometry, backbone torsions, steric clashes, and displacement of the resolved CTH. The resulting conformational ensembles were evaluated for consistency with the experimentally resolved cryo-EM structure, including local map correlations in regions supported by interpretable density, providing matched 4S and 5S models for subsequent comparison of C-terminal conformation and mitoribosomal interactions.

### Selection of representative conformations and reconstruction of the OXA1L–mitoribosome interface

To characterize the conformational diversity of the OXA1L C-terminal region, representative structures were selected from the accepted 4S and 5S linker conformational ensembles generated by restrained molecular-dynamics simulations. Conformations were grouped by average-linkage hierarchical clustering based on the backbone coordinates of the reconstructed linker. Eight representative cluster medoids were selected for each allele, yielding 16 conformations for subsequent analysis. Each representative OXA1L structure was incorporated into a reduced local mitoribosomal complex derived from the human OXA1L–mitoribosome cryo-EM structure (PDB 9S7D). The local complex comprised OXA1L residues 369–435 for the 4S variant or residues 369–436 for the 5S variant, together with the neighboring mitoribosomal proteins bL28m and uL29m and a segment of mitochondrial 16S ribosomal RNA encompassing nucleotides 1671–1720. Experimentally derived coordinates of the neighboring mitoribosomal components were retained, while the OXA1L C-terminal linker coordinates were obtained from the selected conformational representatives. Individual components were combined into a common coordinate system, and terminal oxygen atoms were added where required to generate structures compatible with the molecular-mechanics force field. Each assembled complex was assigned a unique identifier specifying the OXA1L allele, conformational cluster, initial simulation seed and sampled snapshot. These 16 complexes were subsequently subjected to restrained molecular-dynamics simulations to evaluate the stability of the OXA1L C-terminal helix and its interactions with neighboring mitoribosomal components.

### Restrained molecular-dynamics simulations of OXA1L C-terminal variants

To characterize the conformational dynamics of the OXA1L C-terminal region and its interactions with the mitoribosome, restrained molecular-dynamics (MD) simulations were performed using the 16 representative local OXA1L–mitoribosome complexes. Simulations were conducted using OpenMM with the AMBER14 protein force field (amber14-all.xml) and generalized Born implicit solvent model GBn2 (implicit/gbn2.xml). Hydrogen atoms were added at pH 7.0, and systems were constructed without periodic boundary conditions using the NoCutoff nonbonded method. Bonds involving hydrogen atoms were constrained. To preserve the experimentally determined mitoribosomal architecture while permitting conformational rearrangements of the OXA1L C-terminal region, harmonic positional restraints were selectively applied to heavy atoms. Strong restraints (1,000 kJ mol⁻¹ nm⁻²) were applied to all non-OXA1L atoms and OXA1L residues 369–412. Weaker restraints (100 kJ mol⁻¹ nm⁻²) were applied to OXA1L residues 425 onward in the 4S variant and residues 426 onward in the 5S variant, encompassing the CTH. Heavy atoms within the intervening C-terminal linker, including the polymorphic serine-repeat region, were left unrestrained. The same restraint scheme was applied to both variants after accounting for the additional serine in the 5S sequence. Energy minimization was performed using a maximum of 5,000 iterations and an energy tolerance of 10 kJ mol⁻¹. Molecular dynamics were propagated using a Langevin middle integrator at 300 K, with a friction coefficient of 1 ps⁻¹ and a 2-fs integration time step. Simulations were performed using the CUDA platform with mixed numerical precision. Following 50 ps of equilibration, each system underwent 1 ns of production simulation, with coordinates and structural measurements recorded every 2 ps. Independent simulations were initialized using distinct random-number seeds. The 16 representative complexes were simulated separately, and trajectory-level measurements were summarized before calculating allele-level statistics. These restrained simulations were designed to evaluate local conformational stability and short-timescale structural variability while maintaining the experimentally determined arrangement of the surrounding mitoribosomal components.

### Analysis of OXA1L C-terminal helix dynamics and mitoribosomal contacts

Structural changes in the OXA1L C-terminal region were quantified throughout the production trajectories using custom Python scripts. Coordinates were aligned to the corresponding equilibrated reference structure using least-squares superposition of OXA1L Cα atoms from residues 369–412. The root-mean-square deviation (RMSD) of the CTH was subsequently calculated using Cα atoms from residues 425–433 in the 4S variant and residues 426–434 in the 5S variant. Changes in CTH orientation were additionally evaluated by calculating the angle between vectors connecting the first and last Cα atoms of the helix in the simulated and reference structures. Interactions between the OXA1L CTH and mitoribosomal RNA were evaluated by calculating minimum interatomic distances between the aromatic side chains of OXA1L Tyr428 and His431 in the 4S variant (Tyr429 and His432 in the 5S variant) and nucleotide C1691 of the mitochondrial 16S ribosomal RNA. For the tyrosine interaction, additional measurements included the distance between aromatic-ring centroids and the angle between the corresponding ring planes. Interactions involving OXA1L Asp432 in the 4S variant (Asp433 in the 5S variant) and Arg23 of the neighboring mitoribosomal protein bL28m were evaluated using the minimum distance between aspartate carboxylate oxygen atoms and arginine guanidinium-group atoms. Interactions between the polymorphic OXA1L C-terminal region and bL28m were further characterized by measuring the minimum oxygen–oxygen distance between OXA1L Ser420 OG and bL28m Glu233 OE1/OE2. Ser420 is located upstream of the polymorphic insertion and therefore retains the same residue number in both OXA1L variants. Contact occupancy was defined as the proportion of analyzed trajectory frames in which the minimum interatomic distance satisfied the specified cutoff. Thresholds of 3.5 Å and 4.0 Å were used to evaluate close oxygen–oxygen proximity and broader side-chain contact, respectively. Additional contact occupancies were calculated using distance thresholds of 4.5 Å for the Tyr–C1691 interaction and 4.0 Å for the His–C1691 and Asp–Arg23 interactions. For each independent trajectory, mean distances, contact occupancies, CTH RMSDs and helix orientation angles were calculated. Measurements were then summarized across receptor representatives within each OXA1L variant, with between-representative standard deviations reported where applicable.

### Preparation of ligands for ensemble docking

To investigate whether conformational differences between OXA1L 4S and 5S alter predicted small-molecule interactions, ensemble docking was performed using the active OXA1L-directed compound ASO2 and the inactive analogue ASO3. Ligand structures were imported from structure-data files (SDF) and processed using RDKit. Initial molecular coordinates were removed, explicit hydrogen atoms were added, and three-dimensional conformers were generated using the ETKDGv3 algorithm. Up to 50 conformers were generated for each compound using a fixed random seed of 20260925 and a conformer-pruning RMSD threshold of 0.5 Å. The resulting conformers were subjected to molecular-mechanics optimization using the MMFF94s force field, with a maximum of 2,000 optimization iterations. The lowest-energy conformer was selected for docking and converted to PDBQT format using Meeko. Identical ligand-preparation procedures were applied to the active and inactive compounds.

### Ensemble docking against OXA1L 4S and 5S receptor conformations

Docking calculations were performed using AutoDock Vina against an ensemble of 16 receptor conformations representing the OXA1L 4S and 5S variants. Receptor structures were prepared in PDBQT format, and docking was performed using a common search region encompassing the OXA1L C-terminal interface with adjacent mitoribosomal components. The docking search box was centered at Cartesian coordinates (207.671, 317.783, 206.208) Å, with dimensions of 23.798 × 23.817 × 28.015 Å along the x, y and z axes, respectively. Identical search-box coordinates and docking parameters were used for all receptor conformations and compounds. Docking was performed with an exhaustiveness parameter of 32, a maximum of 20 output binding modes and an energy range of 5 kcal mol⁻¹. For each receptor conformation, ten independent docking searches were performed using distinct, predetermined random-number seeds. Thus, 160 docking searches were conducted for each compound across the 16-member receptor ensemble. Docking scores were extracted from the AutoDock Vina output files, and the highest-ranked binding pose from each independent search was retained for subsequent analysis. Docking scores were interpreted as relative predictions of ligand–receptor compatibility rather than experimentally measured binding affinities.

### Analysis and statistical evaluation of ensemble docking

The highest-ranked docking pose from each independent search was converted from PDBQT to SDF format using Meeko and analyzed using RDKit and custom Python scripts. Ligand–receptor contacts were identified by calculating the minimum Euclidean distance between ligand heavy atoms and receptor heavy atoms. A residue was classified as contacting the ligand when at least one heavy-atom pair was separated by 4.0 Å or less. Contacts were assigned to OXA1L, bL28m, uL29m or mitochondrial ribosomal RNA according to the corresponding receptor-chain identifiers. For each docking pose, the total number of contacting residues and the number of contacts involving each structural component were calculated. Binding poses were further classified according to whether they simultaneously contacted OXA1L and bL28m, OXA1L and uL29m, or OXA1L, bL28m and uL29m. A separate category identified poses contacting all four structural components, including ribosomal RNA. These classifications were used to evaluate the predicted capacity of each ligand to occupy or bridge the OXA1L–mitoribosome interface. Residue-specific contact frequencies were calculated as the fraction of highest-ranked docking poses containing a contact with the corresponding residue. For each receptor conformation, contact frequencies were calculated across the ten independent docking searches. Receptor-level contact frequencies and docking scores were then used to summarize interactions across the 4S and 5S ensembles. Docking scores were initially summarized at the level of individual docking searches. To account for repeated searches against the same receptor structure, the ten docking scores obtained for each receptor conformation were averaged to generate a receptor-level mean score. Receptor-level contact frequencies were calculated analogously from the ten docking searches. The resulting receptor-level measurements were used to compare predicted binding characteristics between OXA1L variants. For each compound, allele-dependent differences were evaluated using the distribution of receptor-level scores rather than treating individual docking searches or output

### Genes Set Enrichment Analysis

The gene set enrichment was performed using GSEA version 4.1.0. GO biological process gene sets were used unless stated otherwise. The number of permutations carried out was 1,000 and the threshold was 0.05. A signal to noise gene rank, weighted enrichment statistic, max size of 500 and min size of 15 were applied for filtering.

### Genome-wide copy number segmentation of TCGA tumors and DepMap cell lines

Genome-wide copy number segmentation data for TCGA tumors and DepMap cell lines were downloaded from the Genomic Data Commons (GDC) and DepMap repositories, respectively. Segment-level copy number alterations were analyzed using GISTIC2.0 to identify recurrent regions of amplification and deletion across samples. Copy number alteration frequency plots were generated by binning the genome into 1 Mb intervals and calculating the fraction of samples harboring amplifications or deletions overlapping each genomic bin. Amplification and deletion events were defined using segment mean thresholds of ≥0.075 and ≤−0.075, respectively. Regions altered in ≥15% of samples were highlighted. GISTIC significant peaks were overlaid using residual q-value thresholds ≤0.25. Genome-wide alteration landscapes were visualized in Python using matplotlib.

### Analysis of OXA1L allelic imbalance in human cancers

Controlled-access tumor–normal whole-genome sequencing (WGS) data from The Cancer Genome Atlas (TCGA) were obtained through the NIH database of Genotypes and Phenotypes (dbGaP; accession phs000178.v11.p8). Sequencing reads spanning the OXA1L S419 polymorphic locus (rs148216086; chr14:22,771,505, GRCh38) were extracted from aligned BAM files and analyzed using custom Python scripts and pysam. Reads were classified according to the presence of four (4S) or five (5S) consecutive AGC repeats, corresponding to the two OXA1L alleles. Unmapped, secondary, supplementary, duplicate and low-mapping-quality reads (MAPQ <20) were excluded. The 5S allele fraction was calculated as the number of 5S-supporting reads divided by the total number of informative 4S- and 5S-supporting reads. Matched normal and tumor samples were identified using TCGA patient identifiers, retaining the sample with the greatest number of informative reads when multiple specimens were available. Samples with fewer than ten informative reads were excluded, and germline heterozygosity was defined by a 5S allele fraction between 0.40 and 0.60, inclusive, in normal tissue. Somatic allelic imbalance was quantified as the difference in 5S allele fraction between matched tumor and normal samples (ΔAF = AF_tumor − AF_normal). For the paired-sample analysis in Fig. 1g, tumors with positive ΔAF were classified as 5S-enriched, whereas those with negative ΔAF were classified as 4S-enriched, without applying a minimum allelic-shift threshold. Samples with ΔAF = 0 were retained but excluded from directional classifications. Individual tumor–normal pairs were visualized as connected lines, with red indicating increased 5S representation and blue indicating increased 4S representation in tumors. The analysis included 1,509 matched tumor–normal pairs.

### Kaplan–Meier survival analysis of OXA1L allelic imbalance

Clinical outcomes and treatment information for TCGA patients were obtained from the National Cancer Institute Genomic Data Commons (GDC) and integrated with sequencing-derived *OXA1L* allelic classifications using patient identifiers. Germline 4S/5S heterozygosity was defined by a normal-tissue 5S allele fraction between 0.40 and 0.60, with a minimum of five informative reads per sample. Tumors were classified according to the change in 5S allele fraction relative to matched normal tissue (ΔAF). Tumors with ΔAF ≤ −0.10 were classified as 4S-enriched, those with ΔAF ≥ 0.10 as 5S-enriched, and those with intermediate values as balanced. Patients were grouped according to documented anticancer treatments, including individual compounds, treatment regimens and therapeutic drug families. Overall survival was analyzed using the Kaplan–Meier method implemented in the Python lifelines package. Overall survival times were obtained from GDC clinical records, with deaths recorded as events and patients without documented deaths censored at their last recorded follow-up. Patients with missing survival times, missing event status or negative survival durations were excluded. Survival comparisons between 4S-enriched and 5S-enriched tumors were performed using two-sided log-rank tests, requiring at least five patients in each group. Balanced tumors were excluded from these pairwise comparisons. Hazard ratios (HRs) and 95% confidence intervals were estimated using univariate Cox proportional hazards models, with 4S-enriched tumors serving as the reference group. Hazard ratios were log₂-transformed for visualization, such that positive values indicated greater mortality hazard in patients with 5S-enriched tumors, whereas negative values indicated greater mortality hazard in patients with 4S-enriched tumors. Statistical significance was determined from log-rank *P* values rather than Cox model *P* values. Multiple-testing correction was performed using the Benjamini–Hochberg false discovery rate procedure within the corresponding treatment-screening analyses. Treatment-associated survival results were visualized as log₂ hazard ratios, with sample sizes and log-rank *P* values indicated.

### Statistical Analysis

Two-tailed student’s t-test was used to compare the means among experimental subgroups. All statistical tests had an alpha of 0.05 as the significance threshold. * = P<0.0001. For QTL analysis, proteomics and RNA sequencing, Bonferroni correction was used for multiple hypothesis testing where indicated.

### General Synthetic Procedures

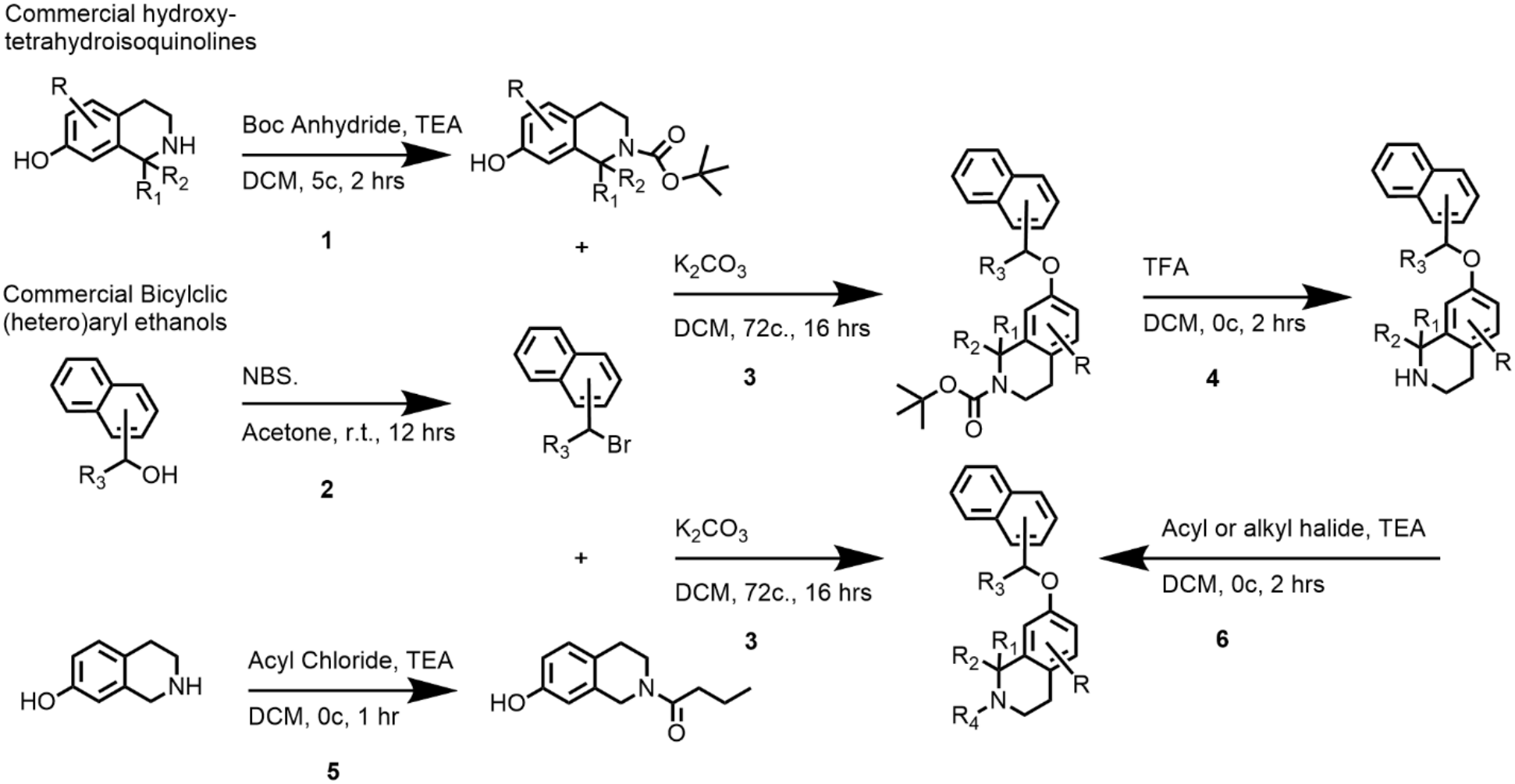

### General Procedure 1: Boc protection of substituted tetrahydroisoquinolines

To a solution of the appropriate substituted tetrahydroquinoline (2.34 mmol, 1.0 equiv) in DCM was added di-tert-butyl dicarbonate (Boc₂O; 545 mg, 2.50 mmol, 1.07 equiv) and triethylamine (283 mg, 2.80 mmol, 1.2 equiv). The reaction mixture was stirred at room temperature for 16 h and then partitioned between ethyl acetate (50 mL) and H₂O (50 mL). The organic layer was separated, washed with brine, dried over MgSO₄, filtered, and concentrated under reduced pressure. The crude product was purified by silica gel column chromatography (30% ethyl acetate in hexanes) to afford the corresponding Boc-protected tetrahydroquinoline.

### General Procedure 2: Synthesis of (bicyclic (hetero)aryl) methyl bromides

To a solution of (2-methylquinolin-4-yl) methanol (200 mg, 1.15 mmol, 1.0 equiv) in THF (8 mL) at 0 °C were added N-bromosuccinimide (NBS; 431 mg, 2.42 mmol, 2.1 equiv) and triphenylphosphine (605 mg, 2.31 mmol, 2.0 equiv). The reaction mixture was allowed to warm to room temperature and stirred overnight. The reaction was quenched with saturated aqueous NaHCO₃ and extracted with ethyl acetate. The combined organic layers were dried over MgSO₄, filtered, and concentrated under reduced pressure. The crude product was purified by silica gel column chromatography (10–30% ethyl acetate in hexanes) to afford 4-(bromomethyl)-2-methylquinoline (258 mg, 1.09 mmol, 94%).

### General Procedure 3: Coupling of substituted (bicyclic (hetero)aryl) methyl bromides with Boc-protected hydroxy-tetrahydroquinolines

A mixture of tert-butyl 7-hydroxy-3,4-dihydro-1H-isoquinoline-2-carboxylate (0.213 mmol, 1.0 equiv), 4-(bromomethyl)quinoline (0.425 mmol, 2.0 equiv), and anhydrous K₂CO₃ (118 mg, 0.850 mmol, 4.0 equiv) in dry acetone (20 mL) was heated at reflux for 6 h. The reaction mixture was cooled to room temperature and concentrated under reduced pressure. The resulting residue was treated with dilute aqueous HCl to neutralize the remaining K₂CO₃ and then poured onto ice. The resulting solid was collected by filtration, washed with aqueous ethanol, and used directly in the subsequent deprotection step without further purification.

### General Procedure 4: Boc deprotection

To a solution of Boc-protected 7-hydroxy-1,2,3,4-tetrahydroisoquinoline (0.470 mmol, 1.0 equiv) in DCM (4.70 mL) was added trifluoroacetic acid (536 mg, 4.70 mmol, 10 equiv). The reaction mixture was stirred at room temperature for 2 h and then washed with aqueous Na₂CO₃. The organic layer was dried over Na₂SO₄, filtered, and concentrated under reduced pressure. The crude product was purified by silica gel column chromatography to afford the corresponding deprotected amine.

### General Procedure 5: Acylation of tetrahydroisoquinoline analogues

To a solution of the appropriate amine (0.100 mmol, 1.0 equiv) and triethylamine (12.1 mg, 0.120 mmol, 1.2 equiv) in DCM (7 mL) was added butryl chloride (0.110 mmol, 1.1 equiv) dropwise at 0 °C. The reaction mixture was stirred for 2 h and then quenched with saturated NH₄Cl. The aqueous layer was extracted with DCM, and the combined organic layers were dried over MgSO₄, filtered, and concentrated under reduced pressure. The crude product was purified by silica gel column chromatography (30% ethyl acetate in hexanes) to afford the corresponding acylated analogue.

### General Procedure 6: Mono-N-alkylation of hydroxy tetrahydroquinolines

To a solution of 1,2,3,4-tetrahydroisoquinolin-7-ol (0.67 mmol, 1.0 equiv) and triethylamine (187 μL, 1.34 mmol, 2.0 equiv) in DCM (4 mL) at 0 °C was added butyryl chloride (104 μL, 1.00 mmol, 1.5 equiv) dropwise. The reaction mixture was allowed to warm to room temperature and stirred for 4 h. The reaction was quenched with water, and the aqueous layer was extracted with additional DCM. The combined organic layers were dried and concentrated under reduced pressure. The resulting residue was dissolved in MeOH (10 mL), and K₂CO₃ (138.2 mg, 1.00 mmol, 1.5 equiv) was added. The reaction mixture was heated at reflux overnight. After completion of the reaction, the mixture was cooled to room temperature and filtered. The filtrate was washed with water (20 mL) and brine (5 mL). The organic layer was dried over Na₂SO₄, filtered, and concentrated. The crude product was purified by silica gel column chromatography (50% ethyl acetate in hexane) to afford 1-(6-hydroxy-1,2,3,4-tetrahydroisoquinolin-2-yl)butan-1-one as a white solid in 85% yield.

### Compound Characterization

**ASO1**. 1H NMR (500 MHz, CDCl3) δ 8.46 (s, 1H), 7.97 (d, J = 8.4 Hz, 1H), 7.82 (d, J = 7.9 Hz, 1H), 7.65 (s, 1H), 7.60 (d, J = 9.5 Hz, 1H), 7.10 (dd, J = 12.0, 8.4 Hz, 1H), 6.86 (d, J = 8.3 Hz, 1H), 6.81 (s, 1H), 5.54 (d, J = 8.0 Hz, 2H), 4.69 (s, 1H), 4.53 (s, 1H), 3.80 (t, J = 5.9 Hz, 1H), 3.61 (t, J = 5.9 Hz, 1H), 2.92 (d, J = 9.2 Hz, 3H), 2.84 (t, J = 5.9 Hz, 1H), 2.78 (t, J = 6.0 Hz, 1H), 2.12 (t, J = 7.7 Hz, 2H), 2.02 (tt, J = 9.1, 4.7 Hz, 2H), 1.96 (dq, J = 5.8, 2.4 Hz, 1H), 1.89 (td, J = 7.8, 3.7 Hz, 2H). 13C NMR (126 MHz, CDCl3) δ 170.30 (d, J = 13.4 Hz), 159.37 (d, J = 3.9 Hz), 157.50, 157.33, 148.31, 142.22, 135.20, 134.00, 130.50, 130.00 – 129.67 (m), 128.41, 127.37, 126.42, 124.52 (d, J = 3.8 Hz), 123.03 (d, J = 4.9 Hz), 120.58 (d, J = 8.8 Hz), 114.34, 114.09, 112.89, 112.46, 83.18, 77.75, 77.50, 77.24, 69.58, 67.33 (d, J = 6.5 Hz), 53.86, 47.66, 44.85, 43.69, 40.43, 32.95 (d, J = 2.9 Hz), 29.02, 28.34 (d, J = 4.9 Hz), 28.07, 27.91, 27.59, 25.89, 13.72. HRMS (m/z): [M]+ calcd. for C28H28N4O2, 453.2285; found, 453.2282;

**ASO2**. 1H NMR (600 MHz, CDCl3) δ 8.19 (s, 1H), 7.92 (dd, J = 8.3, 3.0 Hz, 1H), 7.74 (t, J = 7.7 Hz, 1H), 7.59 – 7.53 (m, 1H), 7.49 (d, J = 8.9 Hz, 1H), 7.09 (dd, J = 17.7, 8.4 Hz, 1H), 6.87 – 6.80 (m, 1H), 5.49 (d, J = 8.0 Hz, 2H), 4.71 (s, 1H), 4.58 (s, 1H), 3.81 (t, J = 5.9 Hz, 1H), 3.67 (t, J = 5.9 Hz, 1H), 2.84 (t, J = 5.9 Hz, 1H), 2.79 (d, J = 6.9 Hz, 3H), 2.37 (td, J = 7.6, 2.4 Hz, 2H), 1.68 (hept, J = 7.7 Hz, 2H), 0.97 (q, J = 7.7 Hz, 2H); 13C NMR (151 MHz, CDCl3) δ 172.15, 156.99, 135.22, 134.17, 130.27, 129.65, 127.31, 124.21, 122.77, 122.71, 120.33, 120.26, 113.84, 113.70, 112.53, 112.14, 44.38, 35.65.HRMS (m/z): [M]+ calcd. For C24H26N2O2, 375.2067; found, 375.2066;

**ASO3**. 1H NMR (500 MHz, CDCl3) δ 8.11 – 8.05 (m, 1H), 8.02 (d, J = 8.4 Hz, 1H), 7.70 (ddd, J = 8.4, 6.8, 1.4 Hz, 1H), 7.58 – 7.52 (m, 1H), 7.37 (d, J = 8.6 Hz, 1H), 6.94 (d, J = 8.5 Hz, 0H), 6.92 – 6.88 (m, 1H), 6.67 – 6.58 (m, 2H), 5.90 (q, J = 6.5 Hz, 1H), 4.63 (d, J = 17.2 Hz, 1H), 4.52 – 4.42 (m, 1H), 3.74 (dd, J = 12.0, 6.0 Hz, 1H), 3.64 – 3.54 (m, 1H), 2.77 – 2.72 (m, 2H), 2.72 – 2.66 (m, 4H), 2.31 (dt, J = 11.1, 7.6 Hz, 2H), 1.74 (t, J = 6.9 Hz, 3H), 1.65 (tt, J = 10.5, 7.4 Hz, 2H), 0.93 (dt, J = 10.3, 7.4 Hz, 3H).; 13C NMR (151 MHz, CDCl3) δ 172.12, 171.96, 159.37, 159.28, 156.18, 156.06, 148.41, 148.38, 148.25, 148.22, 134.93, 133.91, 130.04, 129.83, 129.79, 129.60, 129.43, 129.36, 127.90, 126.71, 126.16, 126.11, 123.50, 122.39, 122.35, 118.24, 118.19, 114.44, 114.04, 113.43, 112.82, 72.38, 72.22, 47.52, 44.32, 43.51, 39.81, 36.78, 35.82, 35.64, 28.89, 28.80, 27.78, 25.58, 25.56, 24.79, 23.60, 23.45, 23.40, 18.77, 18.69, 18.62, 14.13, 14.09, 8.04.HRMS (ESI+) m/z: [M+H]+ calcd for C24H25NO2, 389.2184; found 389.22107.

**ASO4**. 1H NMR (500 MHz, CDCL3) δ 10.56 (1H), 7.75 (1H), 7.75 (1H), 7.57 (1H), 7.57 (1H), 7.54 (1H; atom 46), 7.52 (1H), 6.94 (1H;)), 6.87 (1H), 6.69 (1H), 5.45 (1H), 5.45 (1H), 4.26 (1H), 4.26 (1H), 3.34 (1H), 3.34 (1H), 2.82 (1H), 2.82 (1H), 2.36 (1H), 2.36 (1H), 1.50 (1H), 1.50 (1H), 0.86 (1H), 0.86 (1H), 0.86 (1H). 13C NMR (126 MHz, CDCL3) δ 170.8, 154.7, 135.0, 133.8, 132.4, 131.6, 128.8, 126.4, 125.7, 125.3, 123.7, 118.0, 101.5, 68.6, 54.1, 49.7, 35.1, 29.3, 18.9, 14.0. HRMS (ESI+) m/z: [M+H]+ calcd for C24H25NO2, 360.1958; found 360.1960.

**ASO5**. 1H NMR (500 MHz, CDCL3) δ 10.90 (1H), 10.12 (1H), 8.80 (1H), 8.63 (1H), 8.52 (1H), 7.58 (1H), 7.57 (1H), 7.54 (1H), 7.52 (1H), 7.51 (1H), 6.88 (1H), 4.26 (1H), 4.26 (1H), 3.34 (1H), 3.34 (1H), 2.82 (1H), 2.82 (1H), 2.36 (1H), 2.36 (1H), 1.50 (1H), 1.50 (1H), 0.86 (1H), 0.86 (1H), 0.86 (1H). 13C NMR (126 MHz, CDCL3) δ 170.8, 164.8, 139.5, 135.0, 134.7, 133.2, 132.4, 131.1, 129.4, 128.4, 127.7, 127.0, 126.0, 125.7, 119.9, 115.4, 54.1, 49.7, 35.1, 29.3, 18.9, 14.0. HRMS (ESI+) m/z: [M+H]+ calcd for C24H24N2O2, 373.1911; found 373.1911.

**ASO6**. 1H NMR (500 MHz, CDCL3) δ 8.63 (1H), 7.87 (1H), 7.58 (1H), 7.51 (1H), 7.39 (1H), 6.97 (1H), 6.88 (1H), 4.26 (1H), 4.26 (1H), 3.34 (1H), 3.34 (1H), 2.82 (1H), 2.82 (1H), 2.68 (1H), 2.68 (1H), 2.37 (1H), 2.37 (1H), 2.36 (1H), 2.36 (1H), 1.77 (1H), 1.77 (1H), 1.76 (1H), 1.76 (1H), 1.50 (1H), 1.50 (1H), 0.86 (1H), 0.86 (1H), 0.86 (1H). 13C NMR (126 MHz, CDCL3) δ 170.8, 167.0, 140.5, 139.5, 136.0, 135.0, 132.3, 130.8, 127.0, 124.8, 119.9, 115.4, 54.1, 49.7, 35.1, 29.7, 29.3, 26.9, 23.1, 22.7, 18.9, 14.0. HRMS (ESI+) m/z: [M+H]+ calcd for C24H28N2O2, 377.2223, found 377.2220.

**ASO7**. 1H NMR (500 MHz, CDCL3) δ 8.63 (1H), 8.01 (1H), 7.98 (1H), 7.62 (1H), 7.58 (1H), 7.51 (1H), 6.98 (1H), 6.88 (1H), 6.59 (1H), 4.26 (1H), 4.26 (1H), 3.34 (1H), 3.34 (1H), 2.82 (1H), 2.82 (1H), 2.82 (1H), 2.82 (1H), 2.82 (1H), 2.36 (1H), 2.36 (1H), 1.50 (1H), 1.50 (1H), 0.86 (1H), 0.86 (1H), 0.86 (1H). 13C NMR (126 MHz, CDCL3) δ 170.8, 164.8, 159.1, 145.8, 139.5, 135.0, 132.3, 130.3, 129.9, 127.9, 127.0, 125.5, 122.9, 121.9, 119.9, 115.4, 114.9, 54.1, 49.7, 35.1, 29.3, 24.7, 18.9, 14.0. HRMS (ESI+) m/z: [M+H]+ calcd for C24H25N3O2, 388.2019; found 388.2020.

**ASO8**. 1H NMR (500 MHz, CDCL3) δ 8.63 (1H), 8.01 (1H), 7.98 (1H), 7.62 (1H), 7.58 (1H), 7.51 (1H), 6.98 (1H), 6.88 (1H), 6.59 (1H), 4.26 (1H), 4.26 (1H), 3.34 (1H), 3.34 (1H), 2.82 (1H), 2.82 (1H), 2.82 (1H), 2.82 (1H), 2.82 (1H), 2.26 (1H), 2.26 (1H), 1.63 (1H), 1.63 (1H), 1.48 (1H), 1.48 (1H), 1.28 (1H), 1.28 (1H), 1.28 (1H), 1.28 (1H), 1.26 (1H), 1.26 (1H), 0.88 (1H), 0.88 (1H), 0.88 (1H). 13C NMR (126 MHz, CDCL3) δ 170.8, 164.8, 159.1, 145.8, 139.5, 135.0, 132.3, 130.3, 129.9, 127.9, 127.0, 125.5, 122.9, 121.9, 119.9, 115.4, 114.9, 54.1, 49.7, 33.2, 31.5, 29.3, 28.8, 25.6, 24.7, 22.9, 14.2. HRMS (ESI+) m/z: [M+H]+ calcd for C28H33N3O2, 444.2646; found 444.2642.

**ASO9**. 1H NMR (500 MHz, CDCL3) δ 7.98 (1H), 7.55 (1H), 7.25 (1H), 7.19 (1H), 6.98 (1H), 6.94 (1H), 6.87 (1H), 6.69 (1H), 4.83 (1H), 4.83 (1H), 4.26 (1H), 4.26 (1H), 3.68 (1H), 3.68 (1H), 3.68 (1H), 3.34 (1H), 3.34 (1H), 2.82 (1H), 2.82 (1H), 2.36 (1H), 2.36 (1H), 1.50 (1H), 1.50 (1H), 0.86 (1H), 0.86 (1H), 0.86 (1H). 13C NMR (126 MHz, CDCL3) δ 170.8, 154.7, 136.2, 135.0, 132.3, 128.1, 125.7, 124.6, 122.3, 120.5, 119.5, 118.0, 115.5, 109.4, 101.5, 69.3, 54.1, 49.7, 35.1, 32.8, 29.3, 18.9, 14.0. HRMS (ESI+) m/z: [M+H]+ calcd for C23H26N2O2, 363.2067; found 363.2067.

**ASO10**. 1H NMR (500 MHz, CDCL3) δ 7.98 (1H), 7.63 (1H), 7.58 (1H), 7.55 (1H), 7.51 (1H), 7.25 (1H), 7.19 (1H), 6.98 (1H), 6.88 (1H), 4.26 (1H), 4.26 (1H), 4.24 (1H), 4.24 (1H), 3.68 (1H), 3.68 (1H), 3.68 (1H), 3.34 (1H), 3.34 (1H), 2.82 (1H), 2.82 (1H), 2.36 (1H), 2.36 (1H), 1.50 (1H), 1.50 (1H), 0.86 (1H), 0.86 (1H), 0.86 (1H). 13C NMR (126 MHz, CDCL3) δ 170.8, 148.5, 136.2, 135.0, 132.3, 128.1, 127.0, 124.6, 122.3, 120.5, 119.5, 117.6, 115.4, 112.8, 109.4, 54.1, 49.7, 48.5, 35.1, 32.8, 29.3, 18.9, 14.0. HRMS (ESI+) m/z: [M+H]+ calcd for C23H27N3O, 362.2227; found 362.2225.

**ASO11**. 1H NMR (500 MHz, CDCL3) δ 7.92 (1H), 7.87 (1H), 7.65 (1H), 7.54 (1H), 7.20 (1H), 7.07 (1H), 6.94 (1H), 6.87 (1H; atom 39), 6.72 (1H; atom 46), 6.69 (1H), 4.83 (1H), 4.83 (1H), 4.26 (1H), 4.26 (1H), 3.34 (1H), 3.34 (1H), 2.82 (1H), 2.82 (1H), 2.36 (1H), 2.36 (1H), 1.50 (1H), 1.50 (1H), 0.86 (1H), 0.86 (1H), 0.86 (1H). 13C NMR (126 MHz, CDCL3) δ 170.8, 157.7, 154.7, 137.1, 135.0, 132.4, 131.1, 126.9, 125.7, 119.6, 118.0, 108.7, 101.5, 70.9, 54.1, 49.7, 35.1, 29.3, 18.9, 14.0. HRMS (ESI+) m/z: [M+H]+ calcd for C24H25NO3, 376.1907; found 376.1907.

**ASO12**. 1H NMR (500 MHz, CDCL3) δ 8.44 (1H), 8.36 (1H), 7.71 (1H), 7.26 (1H), 6.94 (1H), 6.87 (1H), 6.69 (1H), 4.83 (1H), 4.83 (1H), 4.26 (1H), 4.26 (1H), 3.34 (1H), 3.34 (1H), 2.82 (1H), 2.82 (1H), 2.36 (1H), 2.36 (1H), 1.50 (1H), 1.50 (1H), 0.86 (1H), 0.86 (1H), 0.86 (1H). 13C NMR (126 MHz, CDCL3) δ 170.8, 154.7, 147.8, 137.6, 135.7, 135.0, 132.3, 125.7, 124.0, 118.0, 101.5, 69.3, 54.1, 49.7, 35.1, 29.3, 18.9, 14.0. HRMS (ESI+) m/z: [M+H]+ calcd for C19H22N2O2, 311.1754; found 311.1754.

**ASO13**. 1H NMR (500 MHz, CDCL3) δ 11.37 (1H), 8.36 (1H), 8.20 (1H), 7.63 (1H), 7.58 (1H), 7.51 (1H), 7.44 (1H), 7.39 (1H), 6.88 (1H), 4.26 (1H), 4.26 (1H), 4.24 (1H), 4.24 (1H), 3.34 (1H), 3.34 (1H), 2.82 (1H), 2.82 (1H), 2.36 (1H), 2.36 (1H), 1.50 (1H), 1.50 (1H), 0.86 (1H), 0.86 (1H), 0.86 (1H). 13C NMR (126 MHz, CDCL3) δ 170.8, 148.5, 135.8, 135.0, 132.3, 129.1, 128.1, 127.0, 125.7, 123.2, 117.6, 116.8, 115.4, 113.5, 54.1, 49.7, 48.5, 35.1, 29.3, 18.9, 14.0. HRMS (ESI+) m/z: [M+H]+ calcd for C22H24ClN3O, 382.1681; found 382.1681.

**ASO14**. 1H NMR (500 MHz, CDCL3) δ 8.43 (1H), 7.58 (1H), 7.57 (1H), 7.51 (1H), 7.46 (1H), 6.88 (1H), 5.44 (1H), 4.26 (1H), 4.26 (1H), 3.34 (1H), 3.34 (1H), 3.34 (1H), 3.34 (1H), 3.34 (1H), 3.34 (1H), 3.22 (1H), 3.22 (1H), 2.82 (1H), 2.82 (1H), 2.36 (1H), 2.36 (1H), 1.79 (1H), 1.79 (1H), 1.79 (1H), 1.79 (1H), 1.79 (1H), 1.50 (1H), 1.50 (1H), 0.86 (1H), 0.86 (1H), 0.86 (1H). 13C NMR (126 MHz, CDCL3) δ 170.8, 157.5, 154.6, 151.5, 148.5, 135.1, 132.3, 130.3, 127.0, 125.8, 117.6, 115.4, 54.1, 49.7, 49.4, 36.3, 35.1, 30.1, 29.3, 18.9, 14.0. HRMS (ESI+) m/z: [M+H]+ calcd for C25H31N5OS, 450.2322; found 450.2322.

**ASO15**. 1H NMR (500 MHz, CDCL3) δ 7.63 (1H), 7.58 (1H), 7.51 (1H), 7.34 (1H), 7.34 (1H), 7.24 (1H), 7.24 (1H), 7.04 (1H), 7.00 (1H), 7.00 (1H), 6.93 (1H), 6.93 (1H), 6.88 (1H), 4.68 (1H), 4.68 (1H), 4.26 (1H), 4.26 (1H), 3.34 (1H), 3.34 (1H), 2.82 (1H), 2.82 (1H), 2.36 (1H), 2.36 (1H), 1.50 (1H), 1.50 (1H), 0.86 (1H), 0.86 (1H), 0.86 (1H). 13C NMR (126 MHz, CDCL3) δ 170.8, 159.5, 155.3, 148.5, 139.2, 135.0, 132.3, 129.9, 129.0, 127.0, 124.0, 118.8, 117.6, 115.4, 114.7, 54.1, 49.7, 48.6, 35.1, 29.3, 18.9, 14.0. HRMS (ESI+) m/z: [M+H]+ calcd for C26H28N2O2, 401.2224; found 400.5124.

**ASO16**. 1H NMR (500 MHz, CDCL3) δ 7.53 (1H), 7.53 (1H), 7.38 (1H), 7.35 (1H), 7.35 (1H), 7.31 (1H), 7.31 (1H), 6.94 (1H), 6.87 (1H), 6.69 (1H), 4.26 (1H), 4.26 (1H), 4.10 (1H), 4.10 (1H), 3.34 (1H), 3.34 (1H), 2.82 (1H), 2.82 (1H), 2.36 (1H), 2.36 (1H), 1.50 (1H), 1.50 (1H), 0.86 (1H), 0.86 (1H), 0.86 (1H). 13C NMR (126 MHz, CDCL3) δ 170.8, 154.7, 147.9, 144.3, 135.0, 134.0, 132.3, 129.0, 127.2, 125.8, 125.3, 123.6, 118.0, 101.5, 64.6, 54.1, 49.7, 35.1, 29.3, 18.9, 14.0. HRMS (ESI+) m/z: [M+H]+ calcd for C24H25NO2S, 392.1679; found 392.1679.

**ASO17**. 1H NMR (500 MHz, CDCL3) δ 7.63 (1H), 7.58 (1H), 7.51 (1H), 7.24 (1H), 7.24 (1H), 6.93 (1H), 6.93 (1H), 6.90 (1H), 6.90 (1H), 6.88 (1H), 6.84 (1H), 6.84 (1H), 4.68 (1H), 4.68 (1H), 4.26 (1H), 4.26 (1H), 3.76 (1H), 3.76 (1H), 3.76 (1H), 3.34 (1H), 3.34 (1H), 2.82 (1H), 2.82 (1H), 2.36 (1H), 2.36 (1H), 1.50 (1H), 1.50 (1H), 0.86 (1H), 0.86 (1H), 0.86 (1H). 13C NMR (126 MHz, CDCL3) δ 170.8, 159.5, 154.9, 150.5, 148.5, 139.2, 135.0, 132.3, 129.0, 127.0, 120.1, 117.6, 115.4, 114.6, 55.6, 54.1, 49.7, 48.6, 35.1, 29.3, 18.9, 14.0. HRMS (ESI+) m/z: [M+H]+ calcd for C27H30N2O3, 431.2329; found 431.2329.

**ASO18**. 1H NMR (500 MHz, CDCL3) δ 7.60 (1H), 7.60 (1H), 7.57 (1H), 7.57 (1H), 7.45 (1H), 7.45 (1H), 7.41 (1H), 7.39 (1H), 7.39 (1H), 6.94 (1H), 6.87 (1H), 6.69 (1H), 5.03 (1H), 5.03 (1H), 4.26 (1H), 4.26 (1H), 3.34 (1H), 3.34 (1H), 2.82 (1H), 2.82 (1H), 2.36 (1H), 2.36 (1H), 1.50 (1H), 1.50 (1H), 0.86 (1H), 0.86 (1H), 0.86 (1H). 13C NMR (126 MHz, CDCL3) δ 170.8, 154.7, 140.7, 135.1, 132.3, 128.8, 127.7, 127.4, 126.6, 125.7, 118.0, 101.5, 70.0, 54.1, 49.7, 35.1, 29.3, 18.9, 14.0. HRMS (ESI+) m/z: [M+H]+ calcd for C26H27NO2, 386.2115; found 386.2115.

**ASO19**. 1H NMR (500 MHz, CDCL3) δ 8.26 (1H), 7.63 (1H), 7.58 (1H), 7.51 (1H), 7.00 (1H), 7.00 (1H), 6.88 (1H), 6.78 (1H), 6.78 (1H), 4.68 (1H), 4.68 (1H), 4.26 (1H), 4.26 (1H), 3.34 (1H), 3.34 (1H), 2.82 (1H), 2.82 (1H), 2.36 (1H), 2.36 (1H), 1.50 (1H), 1.50 (1H), 0.86 (1H), 0.86 (1H), 0.86 (1H). 13C NMR (126 MHz, CDCL3) δ 170.8, 157.7, 148.5, 139.2, 135.0, 132.3, 127.0, 125.5, 117.6, 115.4, 115.1, 54.1, 49.7, 48.6, 35.1, 29.3, 18.9, 14.0. HRMS (ESI+) m/z: [M+H]+ calcd for C20H24N2O2, 325.1911; found 325.1911.

**ASO20**. 1H NMR (500 MHz, CDCL3) δ 7.71 (1H), 7.71 (1H), 7.63 (1H), 7.58 (1H), 7.51 (1H), 7.30 (1H), 7.30 (1H), 7.30 (1H), 7.30 (1H), 7.27 (1H), 6.88 (1H), 6.77 (1H), 6.77 (1H), 4.68 (1H), 4.68 (1H), 4.26 (1H), 4.26 (1H), 3.47 (1H), 3.47 (1H), 3.34 (1H), 3.34 (1H), 3.20 (1H), 3.20 (1H), 3.20 (1H), 3.20 (1H), 2.90 (1H), 2.90 (1H), 2.90 (1H), 2.90 (1H), 2.82 (1H), 2.82 (1H), 2.36 (1H), 2.36 (1H), 1.50 (1H), 1.50 (1H), 0.86 (1H), 0.86 (1H), 0.86 (1H). 13C NMR (126 MHz, CDCL3) δ 170.8, 154.4, 148.5, 139.2, 138.1, 135.0, 132.3, 129.1, 128.8, 128.0, 127.4, 127.0, 117.6, 115.4, 112.8, 63.6, 54.1, 52.8, 49.7, 48.8, 35.1, 29.3, 18.9, 14.0. HRMS (ESI+) m/z: [M+H]+ calcd for C31H38N4O, 483.3118; found 483.3118.

**ASO21**. 1H NMR (500 MHz, CDCL3) δ 8.63 (1H), 8.05 (1H), 8.04 (1H), 7.84 (1H), 7.72 (1H), 7.63 (1H), 7.61 (1H), 7.58 (1H), 7.51 (1H), 6.88 (1H), 4.26 (1H), 4.26 (1H), 4.24 (1H), 4.24 (1H), 3.34 (1H), 3.34 (1H), 2.82 (1H), 2.82 (1H), 2.36 (1H), 2.36 (1H), 1.50 (1H), 1.50 (1H), 0.86 (1H), 0.86 (1H), 0.86 (1H). 13C NMR (126 MHz, CDCL3) δ 170.8, 148.5, 147.9, 140.1, 135.0, 132.3, 130.3, 128.9, 128.4, 127.5, 127.0, 123.7, 117.6, 115.4, 54.1, 49.7, 48.5, 35.1, 29.3, 18.9, 14.0. HRMS (ESI+) m/z: [M+H]+ calcd for C23H25N3O, 360.2070; found 360.2070.

**ASO22**. 1H NMR (500 MHz, CDCL3) δ 7.01 (1H), 6.94 (1H), 6.87 (1H), 4.26 (1H), 4.26 (1H), 3.77 (1H), 3.77 (1H), 3.77 (1H), 3.34 (1H), 3.34 (1H), 2.82 (1H), 2.82 (1H), 2.36 (1H), 2.36 (1H), 1.50 (1H), 1.50 (1H), 0.86 (1H), 0.86 (1H), 0.86 (1H). 13C NMR (126 MHz, CDCL3) δ 170.8, 158.5, 135.0, 132.3, 125.7, 115.8, 101.5, 55.5, 54.1, 49.7, 35.1, 29.3, 18.9, 14.0. HRMS (ESI+) m/z: [M+H]+ calcd for C14H19NO2, 234.1489; found 234.1489.

**ASO23**. 1H NMR (500 MHz, CDCL3) δ 7.28 (1H), 7.01 (1H), 6.98 (1H), 6.94 (1H), 6.87 (1H), 6.69 (1H), 4.26 (1H), 4.26 (1H), 4.10 (1H), 4.10 (1H), 3.34 (1H), 3.34 (1H), 2.82 (1H), 2.82 (1H), 2.36 (1H), 2.36 (1H), 1.50 (1H), 1.50 (1H), 0.86 (1H), 0.86 (1H), 0.86 (1H). 13C NMR (126 MHz, CDCL3) δ 170.8, 154.7, 144.3, 135.0, 132.3, 129.8, 126.7, 125.7, 125.2, 118.0, 101.5, 64.6, 54.1, 49.7, 35.1, 29.3, 18.9, 14.0. HRMS (ESI+) m/z: [M+H]+ calcd for C18H21NO2S, 316.1366; found 316.1366.

**ASO24**. 1H NMR (500 MHz, CDCL3) δ 7.98 (1H), 7.55 (1H), 7.51 (1H), 7.25 (1H), 7.19 (1H), 6.98 (1H), 6.88 (1H), 6.77 (1H), 4.26 (1H), 4.26 (1H), 4.26 (1H), 4.26 (1H), 3.68 (1H), 3.68 (1H), 3.68 (1H), 3.34 (1H), 3.34 (1H), 2.92 (1H), 2.92 (1H), 2.92 (1H), 2.82 (1H), 2.82 (1H), 2.36 (1H), 2.36 (1H), 1.50 (1H), 1.50 (1H), 0.86 (1H), 0.86 (1H), 0.86 (1H). 13C NMR (126 MHz, CDCL3) δ 170.8, 145.6, 136.2, 135.0, 132.3, 128.1, 127.0, 124.6, 122.3, 120.5, 119.5, 119.2, 112.8, 109.4, 54.1, 49.7, 39.4, 35.1, 32.8, 29.3, 18.9, 14.0. HRMS (ESI+) m/z: [M+H]+ calcd for C24H29N3O, 376.2383; found 376.2383.

**ASO25**. 1H NMR (500 MHz, CDCL3) δ 7.95 (1H), 7.92 (1H), 7.85 (1H), 7.65 (1H), 7.56 (1H), 7.54 (1H), 7.38 (1H), 6.94 (1H), 6.87 (1H), 6.69 (1H), 4.83 (1H), 4.83 (1H), 4.26 (1H), 4.26 (1H), 3.34 (1H), 3.34 (1H), 2.82 (1H), 2.82 (1H), 2.36 (1H), 2.36 (1H), 1.50 (1H), 1.50 (1H), 0.86 (1H), 0.86 (1H), 0.86 (1H). 13C NMR (126 MHz, CDCL3) δ 170.8, 154.7, 137.0, 135.0, 133.8, 132.3, 127.6, 127.1, 125.7, 118.0, 101.5, 70.9, 54.1, 49.7, 35.1, 29.3, 18.9, 14.0. HRMS (ESI+) m/z: [M+H]+ calcd for C24H25NO2, 360.1958; found 360.1958.

**ASO26**. 1H NMR (500 MHz, CDCL3) δ 7.67 (1H), 7.61 (1H), 7.59 (1H), 7.59 (1H), 7.44 (1H), 7.44 (1H), 7.41 (1H), 7.16 (1H), 4.26 (1H), 4.26 (1H), 3.34 (1H), 3.34 (1H), 2.82 (1H), 2.82 (1H), 2.36 (1H), 2.36 (1H), 1.50 (1H), 1.50 (1H), 0.86 (1H), 0.86 (1H), 0.86 (1H). 13C NMR (126 MHz, CDCL3) δ 170.8, 140.0, 139.0, 135.0, 132.3, 129.3, 128.9, 128.3, 127.6, 127.2, 54.1, 49.7, 35.1, 29.3, 18.9, 14.0. HRMS (ESI+) m/z: [M+H]+ calcd for C19H21NO, 280.1696; found 280.1696.

**ASO27**. 1H NMR (500 MHz, CDCL3) δ 10.56 (1H), 7.79 (1H), 7.68 (1H), 7.63 (1H), 7.58 (1H), 7.57 (1H), 7.54 (1H), 7.52 (1H), 7.51 (1H), 7.33 (1H), 6.88 (1H), 4.26 (1H), 4.26 (1H), 4.24 (1H), 4.24 (1H), 3.34 (1H), 3.34 (1H), 2.82 (1H), 2.82 (1H), 2.36 (1H), 2.36 (1H), 1.50 (1H), 1.50 (1H), 0.86 (1H), 0.86 (1H), 0.86 (1H). 13C NMR (126 MHz, CDCL3) δ 170.8, 148.5, 135.0, 134.0, 132.3, 132.0, 130.4, 128.7, 127.4, 127.0, 125.8, 124.4, 122.3, 117.6, 115.4, 54.1, 49.7, 48.5, 35.1, 29.3, 18.9, 14.0. HRMS (ESI+) m/z: [M+H]+ calcd for C24H26N2O, 359.2118; found 359.2118.

**ASO28**. 1H NMR (500 MHz, CDCL3) δ 8.40 (1H), 8.29 (1H), 7.95 (1H), 7.86 (1H), 7.68 (1H), 7.56 (1H), 7.51 (1H), 7.38 (1H), 7.23 (1H), 7.17 (1H), 6.88 (1H), 4.26 (1H), 4.26 (1H), 3.34 (1H), 3.34 (1H), 2.82 (1H), 2.82 (1H), 2.36 (1H), 2.36 (1H), 1.50 (1H), 1.50 (1H), 0.86 (1H), 0.86 (1H), 0.86 (1H). 13C NMR (126 MHz, CDCL3) δ 170.8, 137.9, 135.4, 135.0, 133.6, 132.4, 128.7, 128.1, 127.6, 126.9, 124.2, 118.6, 118.1, 115.4, 54.1, 49.7, 35.1, 29.3, 18.9, 14.0. HRMS (ESI+) m/z: [M+H]+ calcd for C23H24N2O3S, 409.1580; found 409.1580.

**ASO29**. 1H NMR (500 MHz, CDCL3) δ 8.58 (1H), 8.45 (1H), 7.92 (1H), 7.88 (1H), 7.55 (1H), 7.52 (1H), 7.51 (1H), 7.50 (1H), 7.23 (1H), 7.17 (1H), 6.88 (1H), 4.26 (1H), 4.26 (1H), 3.34 (1H), 3.34 (1H), 2.82 (1H), 2.82 (1H), 2.36 (1H), 2.36 (1H), 1.50 (1H), 1.50 (1H), 0.86 (1H), 0.86 (1H), 0.86 (1H). 13C NMR (126 MHz, CDCL3) δ 170.8, 137.9, 135.3, 135.0, 132.3, 130.6, 130.1, 128.2, 127.0, 126.0, 123.6, 118.1, 115.4, 54.1, 49.7, 35.1, 29.3, 18.9, 14.0. HRMS (ESI+) m/z: [M+H]+ calcd for C23H24N2O3S, 409.1580; found 409.1580.

**ASO30**. 1H NMR (500 MHz, CDCL3) δ 9.66 (1H), 7.63 (1H), 7.58 (1H), 7.51 (1H), 6.88 (1H), 6.50 (1H), 6.50 (1H), 4.26 (1H), 4.26 (1H), 4.24 (1H), 4.24 (1H), 3.84 (1H), 3.84 (1H), 3.84 (1H), 3.84 (1H), 3.84 (1H), 3.84 (1H), 3.34 (1H), 3.34 (1H), 2.82 (1H), 2.82 (1H), 2.36 (1H), 2.36 (1H), 1.50 (1H), 1.50 (1H), 0.86 (1H), 0.86 (1H), 0.86 (1H). 13C NMR (126 MHz, CDCL3) δ 170.8, 163.1, 156.7, 148.5, 135.0, 132.3, 130.4, 127.0, 117.6, 115.4, 97.8, 55.9, 54.1, 49.7, 48.5, 35.1, 29.3, 18.9, 14.0. HRMS (ESI+) m/z: [M+H]+ calcd for C22H28N2O4, 385.2122; found 385.2122.

**ASO31**. 1H NMR (500 MHz, CDCL3) δ 12.32 (1H), 7.97 (1H), 7.97 (1H), 7.63 (1H), 7.58 (1H), 7.51 (1H), 7.27 (1H), 7.27 (1H), 6.88 (1H), 4.68 (1H), 4.68 (1H), 4.26 (1H), 4.26 (1H), 3.34 (1H), 3.34 (1H), 2.82 (1H), 2.82 (1H), 2.36 (1H), 2.36 (1H), 1.50 (1H), 1.50 (1H), 0.86 (1H), 0.86 (1H), 0.86 (1H). 13C NMR (126 MHz, CDCL3) δ 170.8, 168.7, 148.5, 138.5, 135.0, 132.3, 131.0, 129.2, 127.7, 127.0, 117.6, 115.4, 54.1, 49.7, 48.6, 35.1, 29.3, 18.9, 14.0. HRMS (ESI+) m/z: [M+H]+ calcd for C21H24N2O3, 353.1860; found 353.1860.

**ASO32**. 1H NMR (500 MHz, CDCL3) δ 7.10 (1H), 6.94 (1H), 6.87 (1H), 6.69 (1H), 4.83 (1H), 4.83 (1H), 4.26 (1H), 4.26 (1H), 3.34 (1H), 3.34 (1H), 2.82 (1H), 2.82 (1H), 2.36 (1H), 2.36 (1H), 1.50 (1H), 1.50 (1H), 0.86 (1H), 0.86 (1H), 0.86 (1H). 13C NMR (126 MHz, CDCL3) δ 170.8, 160.4, 154.7, 153.5, 143.9, 135.0, 133.6, 132.3, 128.3, 127.8, 125.7, 118.0, 115.6, 112.7, 112.0, 101.5, 70.9, 54.1, 49.7, 35.1, 29.3, 18.9, 14.0. HRMS (ESI+) m/z: [M+H]+ calcd for C23H23NO4, 378.1700; found 378.1700.

**ASO33**. 1H NMR (500 MHz, CDCL3) δ 7.96 (1H), 7.63 (1H), 7.58 (1H), 7.51 (1H), 7.37 (1H), 7.32 (1H), 6.88 (1H), 4.50 (1H), 4.50 (1H), 4.26 (1H), 4.26 (1H), 3.34 (1H), 3.34 (1H), 2.82 (1H), 2.82 (1H), 2.36 (1H), 2.36 (1H), 1.50 (1H), 1.50 (1H), 0.86 (1H), 0.86 (1H), 0.86 (1H). 13C NMR (126 MHz, CDCL3) δ 170.8, 158.8, 148.5, 144.1, 135.0, 132.3, 128.4, 127.0, 126.6, 119.4, 117.6, 115.4, 54.1, 49.7, 49.2, 35.1, 29.3, 18.9, 14.0. HRMS (ESI+) m/z: [M+H]+ calcd for C19H22ClN3O, 344.1524; found 344.1524.

**ASO34**. 1H NMR (500 MHz, CDCL3) δ 10.08 (1H), 8.30 (1H), 7.78 (1H), 7.63 (1H), 7.58 (1H), 7.51 (1H), 7.44 (1H), 7.36 (1H), 6.88 (1H), 4.51 (1H), 4.51 (1H), 4.26 (1H), 4.26 (1H), 3.34 (1H), 3.34 (1H), 2.82 (1H), 2.82 (1H), 2.36 (1H), 2.36 (1H), 1.50 (1H), 1.50 (1H), 0.86 (1H), 0.86 (1H), 0.86 (1H). 13C NMR (126 MHz, CDCL3) δ 170.8, 148.5, 140.8, 136.6, 135.0, 132.3, 127.0, 125.8, 125.3, 122.9, 120.1, 117.6, 115.4, 109.9, 54.1, 49.7, 45.4, 35.1, 29.3, 18.9, 14.0. HRMS (ESI+) m/z: [M+H]+ calcd for C21H24N4O, 349.2023; found 349.2023.

**ASO35**. 1H NMR (500 MHz, CDCL3) δ 8.66 (1H), 8.66 (1H), 7.52 (1H), 7.52 (1H), 6.94 (1H), 6.87 (1H), 6.69 (1H), 5.09 (1H), 5.09 (1H), 4.26 (1H), 4.26 (1H), 3.34 (1H), 3.34 (1H), 2.82 (1H), 2.82 (1H), 2.36 (1H), 2.36 (1H), 1.50 (1H), 1.50 (1H), 0.86 (1H), 0.86 (1H), 0.86 (1H). 13C NMR (126 MHz, CDCL3) δ 170.8, 154.7, 149.0, 146.7, 135.0, 132.3, 125.7, 120.8, 118.0, 101.5, 70.9, 54.1, 49.7, 35.1, 29.3, 18.9, 14.0. HRMS (ESI+) m/z: [M+H]+ calcd for C19H22N2O2, 311.1754; found 311.1754.

**ASO36**. 1H NMR (500 MHz, CDCL3) δ 8.84 (1H), 8.56 (1H), 7.82 (1H), 7.67 (1H), 7.67 (1H), 7.63 (1H), 7.58 (1H), 7.51 (1H), 7.31 (1H), 7.27 (1H), 7.27 (1H), 6.88 (1H), 4.68 (1H), 4.68 (1H), 4.26 (1H), 4.26 (1H), 3.34 (1H), 3.34 (1H), 2.82 (1H), 2.82 (1H), 2.36 (1H), 2.36 (1H), 1.50 (1H), 1.50 (1H), 0.86 (1H), 0.86 (1H), 0.86 (1H). 13C NMR (126 MHz, CDCL3) δ 170.8, 148.4, 138.5, 136.5, 135.0, 134.4, 134.1, 132.3, 127.6, 127.0, 123.4, 117.6, 115.4, 54.1, 49.7, 48.6, 35.1, 29.3, 18.9, 14.0. HRMS (ESI+) m/z: [M+H]+ calcd for C25H27N3O, 386.2227; found 386.2227.

**ASO37**. 1H NMR (500 MHz, CDCL3) δ 7.71 (1H), 7.71 (1H), 7.63 (1H), 7.58 (1H), 7.51 (1H), 6.88 (1H), 6.77 (1H), 6.77 (1H), 4.68 (1H), 4.68 (1H), 4.26 (1H), 4.26 (1H), 3.80 (1H), 3.80 (1H), 3.80 (1H), 3.80 (1H), 3.60 (1H), 3.60 (1H), 3.60 (1H), 3.60 (1H), 3.34 (1H), 3.34 (1H), 2.82 (1H), 2.82 (1H), 2.36 (1H), 2.36 (1H), 1.50 (1H), 1.50 (1H), 0.86 (1H), 0.86 (1H), 0.86 (1H). 13C NMR (126 MHz, CDCL3) δ 170.8, 153.5, 148.5, 139.2, 135.0, 132.3, 128.0, 127.0, 117.6, 115.4, 112.8, 66.7, 54.1, 49.7, 48.6, 48.1, 35.1, 29.3, 18.9, 14.0. HRMS (ESI+) m/z: [M+H]+ calcd for C24H31N3O2, 394.2489; found 394.2489.

**ASO38**. 1H NMR (500 MHz, CDCL3) δ 7.90 (1H), 7.63 (1H), 7.58 (1H), 7.51 (1H), 7.45 (1H), 6.88 (1H), 4.26 (1H), 4.26 (1H), 4.24 (1H), 4.24 (1H), 3.80 (1H), 3.80 (1H), 3.80 (1H), 3.34 (1H), 3.34 (1H), 2.82 (1H), 2.82 (1H), 2.36 (1H), 2.36 (1H), 1.50 (1H), 1.50 (1H), 0.86 (1H), 0.86 (1H), 0.86 (1H). 13C NMR (126 MHz, CDCL3) δ 170.8, 148.5, 140.9, 135.0, 132.3, 130.4, 127.0, 117.6, 115.4, 54.1, 49.7, 48.5, 38.6, 35.1, 29.3, 18.9, 14.0. HRMS (ESI+) m/z: [M+H]+ calcd for C18H24N4O, 313.2023; found 313.2023.

**ASO39**. 1H NMR (500 MHz, CDCL3) δ 11.37 (1H), 8.36 (1H), 7.68 (1H), 7.63 (1H), 7.58 (1H), 7.51 (1H), 7.37 (1H), 7.14 (1H), 6.98 (1H), 6.88 (1H), 4.26 (1H), 4.26 (1H), 4.24 (1H), 4.24 (1H), 3.34 (1H), 3.34 (1H), 2.82 (1H), 2.82 (1H), 2.36 (1H), 2.36 (1H), 1.50 (1H), 1.50 (1H), 0.86 (1H), 0.86 (1H), 0.86 (1H). 13C NMR (126 MHz, CDCL3) δ 170.8, 148.5, 136.5, 135.0, 132.3, 127.1, 123.2, 121.8, 119.2, 117.6, 115.4, 113.5, 111.4, 54.1, 49.7, 48.5, 35.1, 29.3, 18.9, 14.0. HRMS (ESI+) m/z: [M+H]+ calcd for C22H25N3O, 348.2070; found 348.2070.

**ASO40**. 1H NMR (500 MHz, CDCL3) δ 8.63 (1H), 8.01 (1H), 7.98 (1H), 7.62 (1H), 7.58 (1H), 7.57 (1H), 7.51 (1H), 6.98 (1H), 6.59 (1H), 4.26 (1H), 4.26 (1H), 3.34 (1H), 3.34 (1H), 2.85 (1H), 2.85 (1H), 2.82 (1H), 2.82 (1H), 2.82 (1H), 1.47 (1H), 1.47 (1H), 1.47 (1H), 1.47 (1H), 1.47 (1H), 1.47 (1H), 1.47 (1H), 1.47 (1H), 1.47 (1H). 13C NMR (126 MHz, CDCL3) δ 164.8, 159.1, 154.7, 145.8, 139.5, 138.2, 134.2, 130.3, 129.9, 127.9, 125.5, 122.9, 121.9, 117.6, 114.9, 79.6, 54.1, 49.7, 29.3, 28.4, 24.7. HRMS (ESI+) m/z: [M+H]+ calcd for C25H27N3O3, 418.2125; found 418.2125.

**ASO41**. 1H NMR (500 MHz, CDCL3) δ 8.30 (1H), 8.12 (1H), 7.81 (1H), 7.72 (1H), 7.61 (1H), 6.88 (1H), 4.05 (1H), 4.05 (1H), 3.34 (1H), 3.34 (1H), 3.34 (1H), 3.34 (1H), 2.36 (1H), 2.36 (1H), 1.79 (1H), 1.79 (1H), 1.79 (1H), 1.79 (1H), 1.75 (1H), 1.50 (1H), 1.50 (1H), 0.86 (1H), 0.86 (1H), 0.86 (1H). 13C NMR (126 MHz, CDCL3) δ 170.8, 163.3, 140.1, 128.0, 127.1, 126.7, 125.2, 119.7, 118.2, 115.6, 70.4, 49.7, 39.7, 35.1, 28.7, 18.9, 14.0. HRMS (ESI+) m/z: [M+H]+ calcd for C19H24N2O2, 313.1911; found 313.1911.

**ASO42**. 1H NMR (500 MHz, CDCL3) δ 8.63 (1H), 8.01 (1H), 7.98 (1H), 7.62 (1H), 7.58 (1H), 7.57 (1H), 7.51 (1H), 6.98 (1H), 6.59 (1H), 3.93 (1H), 3.93 (1H), 3.06 (1H), 3.06 (1H), 2.83 (1H), 2.83 (1H), 2.82 (1H), 2.82 (1H), 2.82 (1H), 2.21 (1H). 13C NMR (126 MHz, CDCL3) δ 164.8, 159.1, 145.8, 139.5, 138.2, 134.1, 130.3, 129.9, 127.9, 125.5, 122.9, 121.9, 117.6, 114.9, 48.2, 43.6, 27.9, 24.7. HRMS (ESI+) m/z: [M+H]+ calcd for C20H19N3O, 318.1601; found 318.1601.

**ASO43**. 1H NMR (500 MHz, CDCL3) δ 8.99 (1H), 8.73 (1H), 8.63 (1H), 8.20 (1H), 7.58 (1H), 7.57 (1H), 7.51 (1H), 7.49 (1H), 4.26 (1H), 4.26 (1H), 3.34 (1H), 3.34 (1H), 2.85 (1H), 2.85 (1H), 1.47 (1H), 1.47 (1H), 1.47 (1H), 1.47 (1H), 1.47 (1H), 1.47 (1H), 1.47 (1H), 1.47 (1H), 1.47 (1H). 13C NMR (126 MHz, CDCL3) δ 164.3, 154.7, 150.8, 148.1, 139.5, 138.2, 135.4, 134.2, 130.9, 127.8, 123.6, 117.6, 79.6, 54.1, 49.7, 29.3, 28.4. HRMS (ESI+) m/z: [M+H]+ calcd for C20H23N3O3, 354.1812; found 354.1812.

**ASO44**. 1H NMR (500 MHz, CDCL3) δ 8.99 (1H), 8.73 (1H), 8.63 (1H), 8.20 (1H), 7.58 (1H), 7.57 (1H), 7.51 (1H), 7.49 (1H), 3.93 (1H), 3.93 (1H), 3.06 (1H), 3.06 (1H), 2.83 (1H), 2.83 (1H), 2.21 (1H). 13C NMR (126 MHz, CDCL3) δ 164.3, 150.8, 148.1, 139.5, 138.2, 135.4, 134.1, 130.9, 127.8, 123.6, 117.6, 48.2, 43.6, 27.9. HRMS (ESI+) m/z: [M+H]+ calcd for C15H15N3O, 254.1288; found 254.1288.

**ASO45**. 1H NMR (500 MHz, CDCL3) δ 8.96 (1H), 8.73 (1H), 8.30 (1H), 8.18 (1H), 7.49 (1H), 3.13 (1H), 3.13 (1H), 2.12 (1H), 2.12 (1H), 2.02 (1H). 13C NMR (126 MHz, CDCL3) δ 165.9, 151.6, 150.8, 135.2, 130.7, 123.4, 79.9, 70.0, 44.4, 18.1. HRMS (ESI+) m/z: [M+H]+ calcd for C10H10N2O, 175.0866; found 175.0866.

**ASO46**. 1H NMR (500 MHz, CDCL3) δ 8.63 (1H), 8.01 (1H), 7.98 (1H), 7.62 (1H), 7.58 (1H), 7.57 (1H), 7.51 (1H), 6.98 (1H), 6.59 (1H), 4.26 (1H), 4.26 (1H), 3.34 (1H), 3.34 (1H), 2.82 (1H), 2.82 (1H), 2.82 (1H), 2.82 (1H), 2.82 (1H), 1.98 (1H), 1.59 (1H), 1.59 (1H), 1.59 (1H), 1.59 (1H), 1.52 (1H), 1.52 (1H), 1.52 (1H), 1.52 (1H). 13C NMR (126 MHz, CDCL3) δ 174.5, 164.8, 159.1, 145.8, 139.5, 138.2, 134.2, 130.3, 129.9, 127.9, 125.5, 122.9, 121.9, 117.6, 114.9, 54.1, 49.7, 44.4, 29.6, 29.3, 25.9, 24.7. HRMS (ESI+) m/z: [M+H]+ calcd for C26H27N3O2, 414.2176; found 414.2176.

**ASO47**. 1H NMR (500 MHz, CDCL3) δ 8.29 (1H), 8.12 (1H), 7.72 (1H), 7.55 (1H), 7.44 (1H), 5.31 (1H), 4.01 (1H), 4.01 (1H), 3.58 (1H), 3.58 (1H), 2.54 (1H), 2.54 (1H), 2.54 (1H), 1.40 (1H), 1.40 (1H), 1.40 (1H), 1.40 (1H), 1.40 (1H), 1.40 (1H), 1.40 (1H), 1.40 (1H), 1.40 (1H). 13C NMR (126 MHz, CDCL3) δ 156.9, 155.8, 154.3, 148.5, 125.8, 125.2, 121.6, 118.1, 115.6, 106.6, 79.6, 67.0, 40.5, 31.2, 22.8. HRMS (ESI+) m/z: [M+H]+ calcd for C17H22N2O3, 303.1703; found 303.1703.

**ASO48**. 1H NMR (500 MHz, DMSO-D6) δ 8.31 (t, J = 9.5 Hz, 1H), 7.94 (dt, J = 8.4, 2.3 Hz, 1H), 7.82 (dd, J = 8.2, 5.1 Hz, 1H), 7.63 – 7.56 (m, 2H), 7.58 – 7.51 (m, 1H), 7.46 (td, J = 7.7, 3.2 Hz, 1H), 6.93 (d, J = 8.4 Hz, 1H), 6.79 (d, J = 2.6 Hz, 1H), 6.69 (td, J = 7.8, 2.6 Hz, 1H), 6.21 (p, J = 6.2 Hz, 1H), 4.56 – 4.43 (m, 1H), 4.39 (d, J = 17.0 Hz, 1H), 3.57 (dt, J = 19.3, 6.1 Hz, 2H), 2.66 (t, J = 6.0 Hz, 1H), 2.57 (t, J = 6.0 Hz, 1H), 2.30 (t, J = 7.3 Hz, 2H), 1.67 (t, J = 5.7 Hz, 3H), 1.55 – 1.43 (m, J = 8.1, 7.7 Hz, 2H), 1.22 (s, 0H), 0.85 (td, J = 7.4, 5.3 Hz, 3H). 13C NMR (151 MHz, DMSO-D6) δ 171.37, 171.29, 156.17, 156.13, 139.02, 138.96, 135.30, 135.01, 134.00, 133.97, 130.28, 129.79, 129.57, 129.34, 129.29, 128.31, 127.34, 127.03, 126.88, 126.28, 126.14, 123.73, 123.56, 114.31, 113.74, 113.72, 72.67, 72.59, 47.02, 44.07, 43.22, 35.20, 34.82, 28.44, 27.63, 23.70, 18.62, 18.59, 14.37, 14.33, 14.14. HRMS (m/z): [M+H]+ calcd. for C25H27NO2, 374.2114; found, 374.2096;

**ASO49**. 1H NMR (500 MHz, DMSO-D6) δ 8.31 (t, J = 9.5 Hz, 1H), 7.94 (dt, J = 8.4, 2.3 Hz, 1H), 7.82 (dd, J = 8.2, 5.1 Hz, 1H), 7.63 – 7.56 (m, 2H), 7.58 – 7.51 (m, 1H), 7.46 (td, J = 7.7, 3.2 Hz, 1H), 6.93 (d, J = 8.4 Hz, 1H), 6.79 (d, J = 2.6 Hz, 1H), 6.69 (td, J = 7.8, 2.6 Hz, 1H), 6.21 (p, J = 6.2 Hz, 1H), 4.56 – 4.43 (m, 1H), 4.39 (d, J = 17.0 Hz, 1H), 3.57 (dt, J = 19.3, 6.1 Hz, 2H), 2.66 (t, J = 6.0 Hz, 1H), 2.57 (t, J = 6.0 Hz, 1H), 2.30 (t, J = 7.3 Hz, 2H), 1.67 (t, J = 5.7 Hz, 3H), 1.55 – 1.43 (m, J = 8.1, 7.7 Hz, 2H), 1.22 (s, 0H), 0.85 (td, J = 7.4, 5.3 Hz, 3H). 13C NMR (151 MHz, DMSO-D6) δ 171.37, 171.29, 156.18, 156.14, 139.02, 138.96, 135.30, 135.01, 134.00, 133.98, 130.28, 129.91, 129.77, 129.34, 128.32, 128.30, 127.35, 127.04, 126.87, 126.28, 126.14, 123.75, 123.73, 123.57, 123.49, 114.32, 113.74, 113.69, 72.69, 72.61, 47.03, 44.08, 43.23, 40.57, 39.68, 35.21, 34.82, 28.44, 27.63, 23.71, 23.68, 18.62, 18.58, 14.36, 14.33. HRMS (m/z): [M]+ calcd. for C25H27NO2, 374.2114; found, 374.2096;

### NMR Spectra and High-Resolution Mass Spectrometry of Key Compounds

#### ASO1 (BMT-174819)

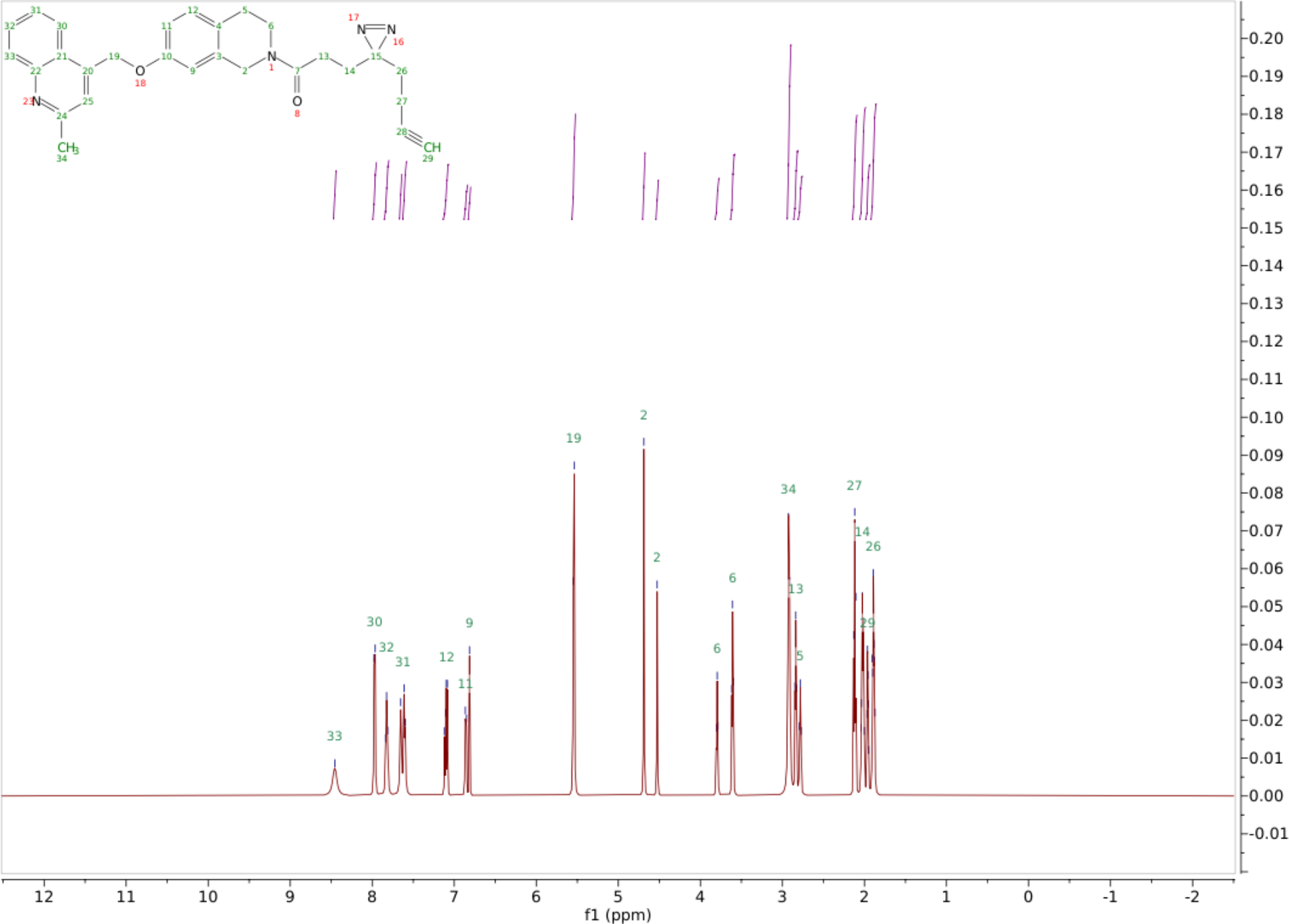
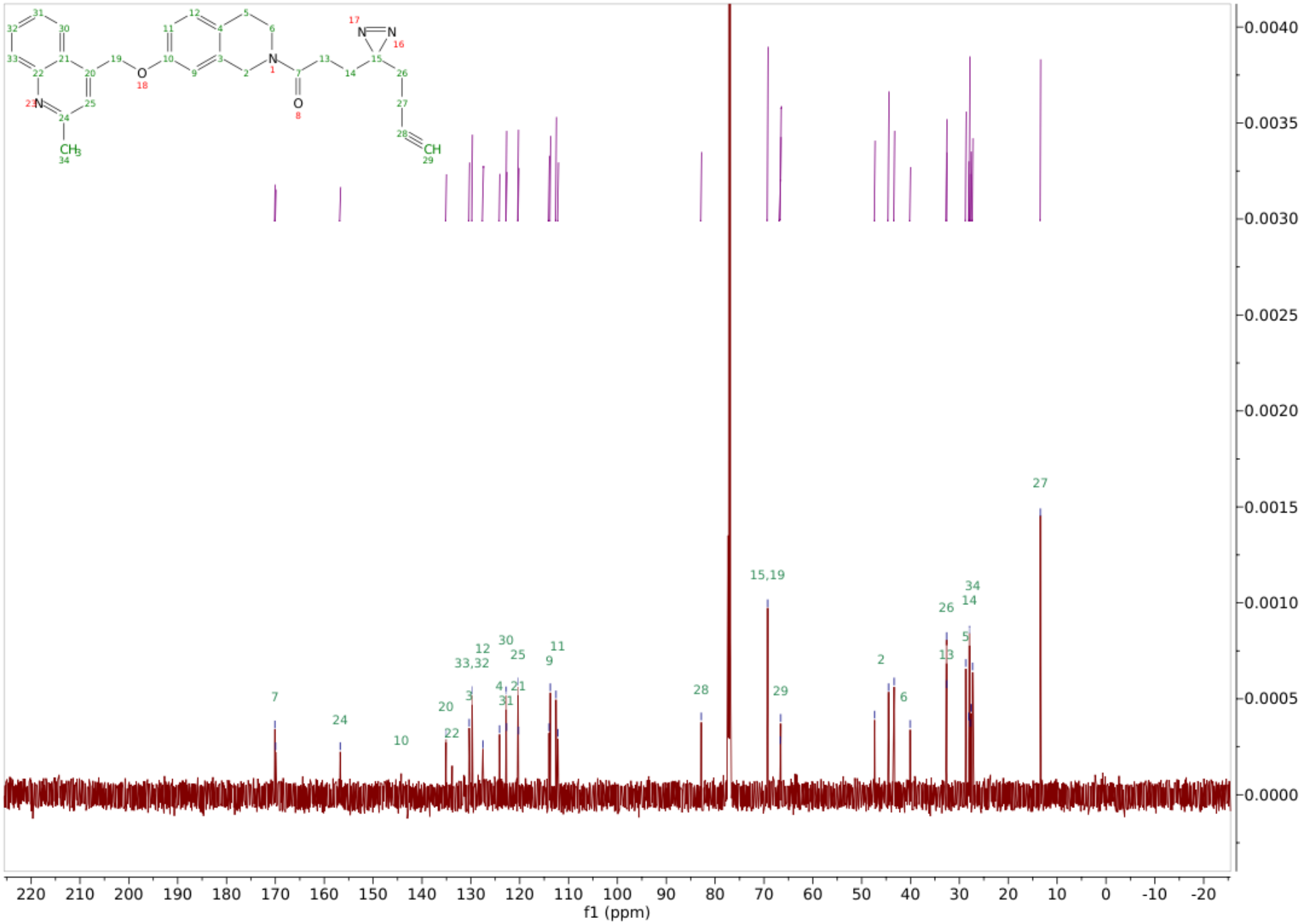
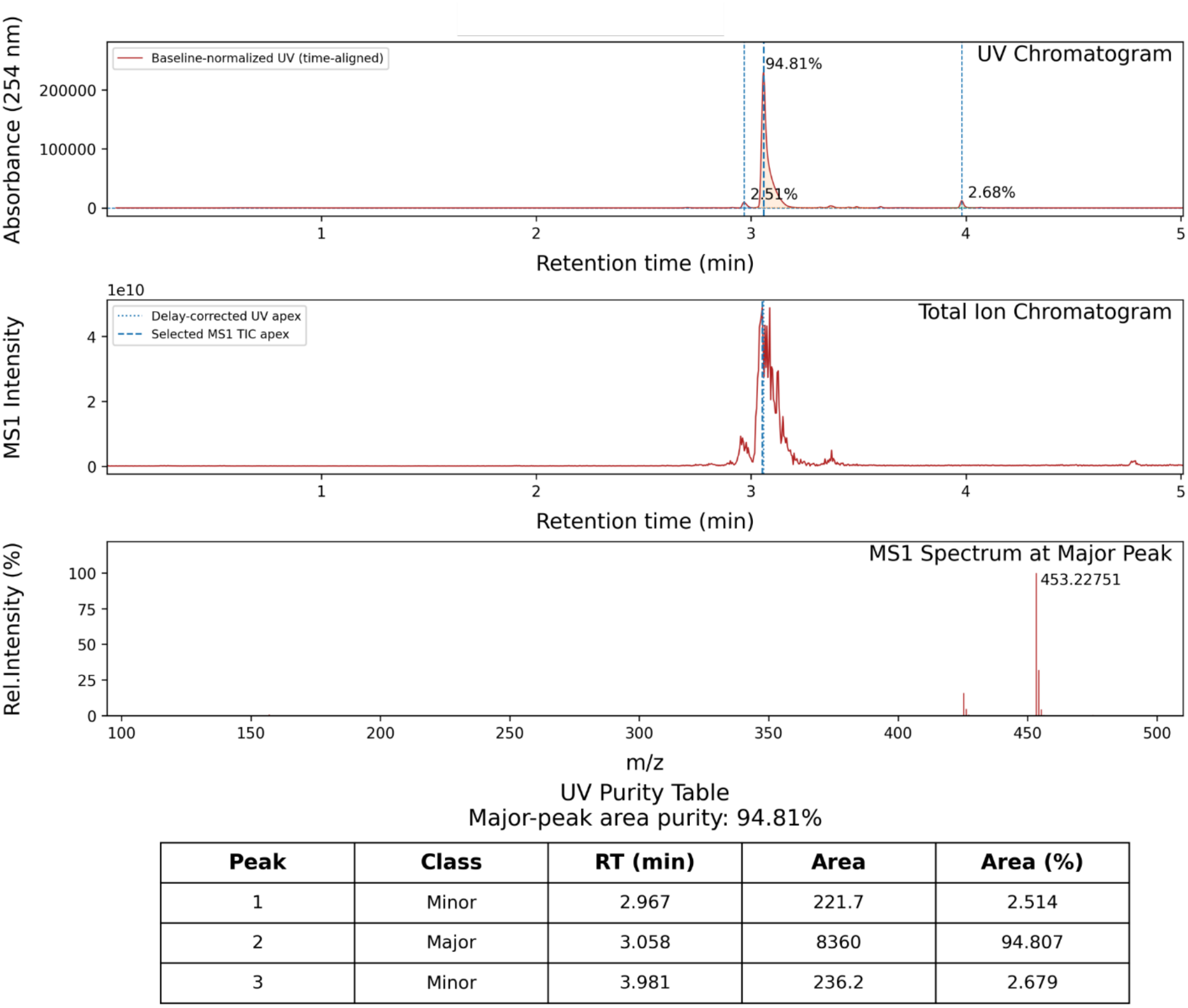

#### ASO2

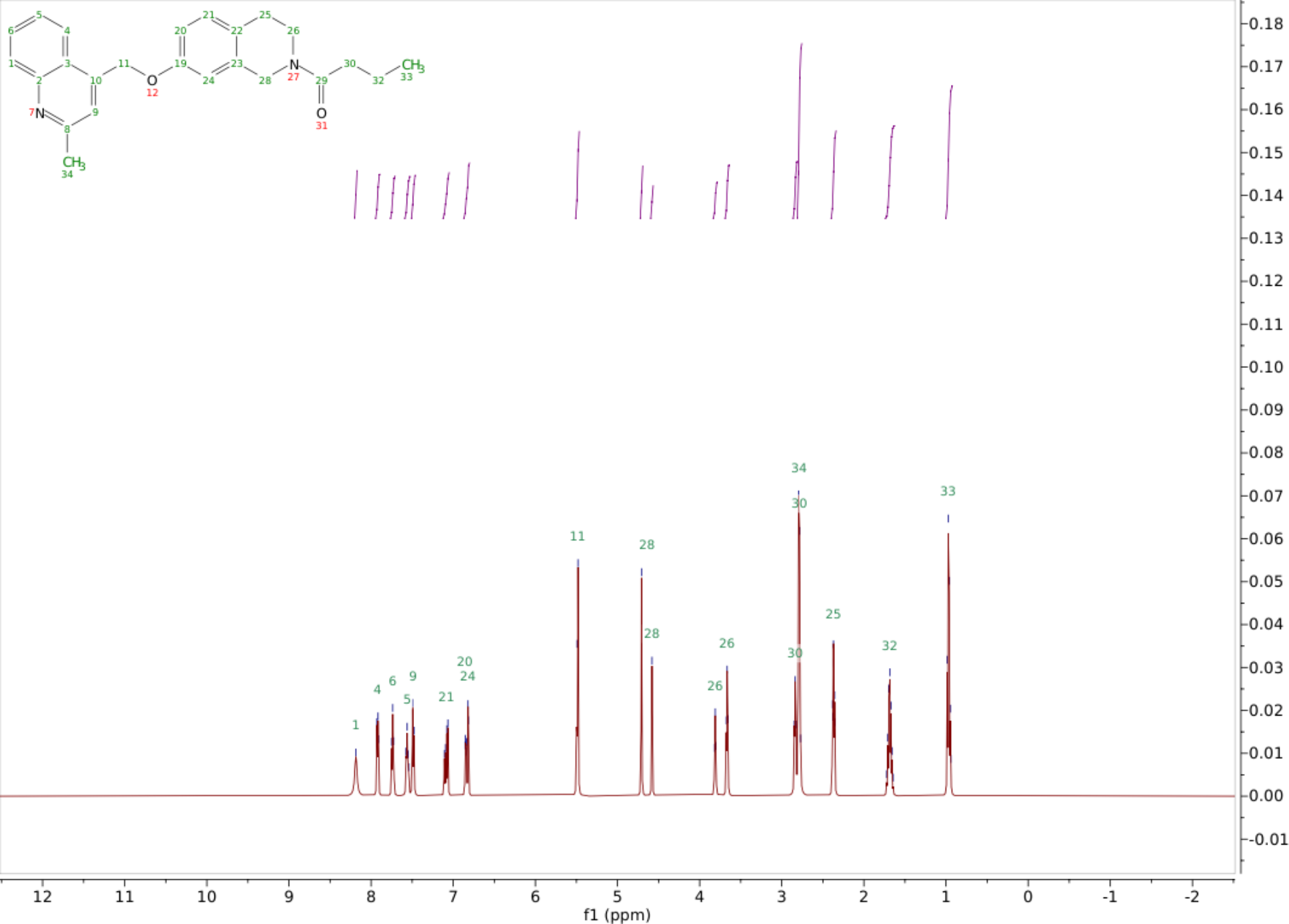
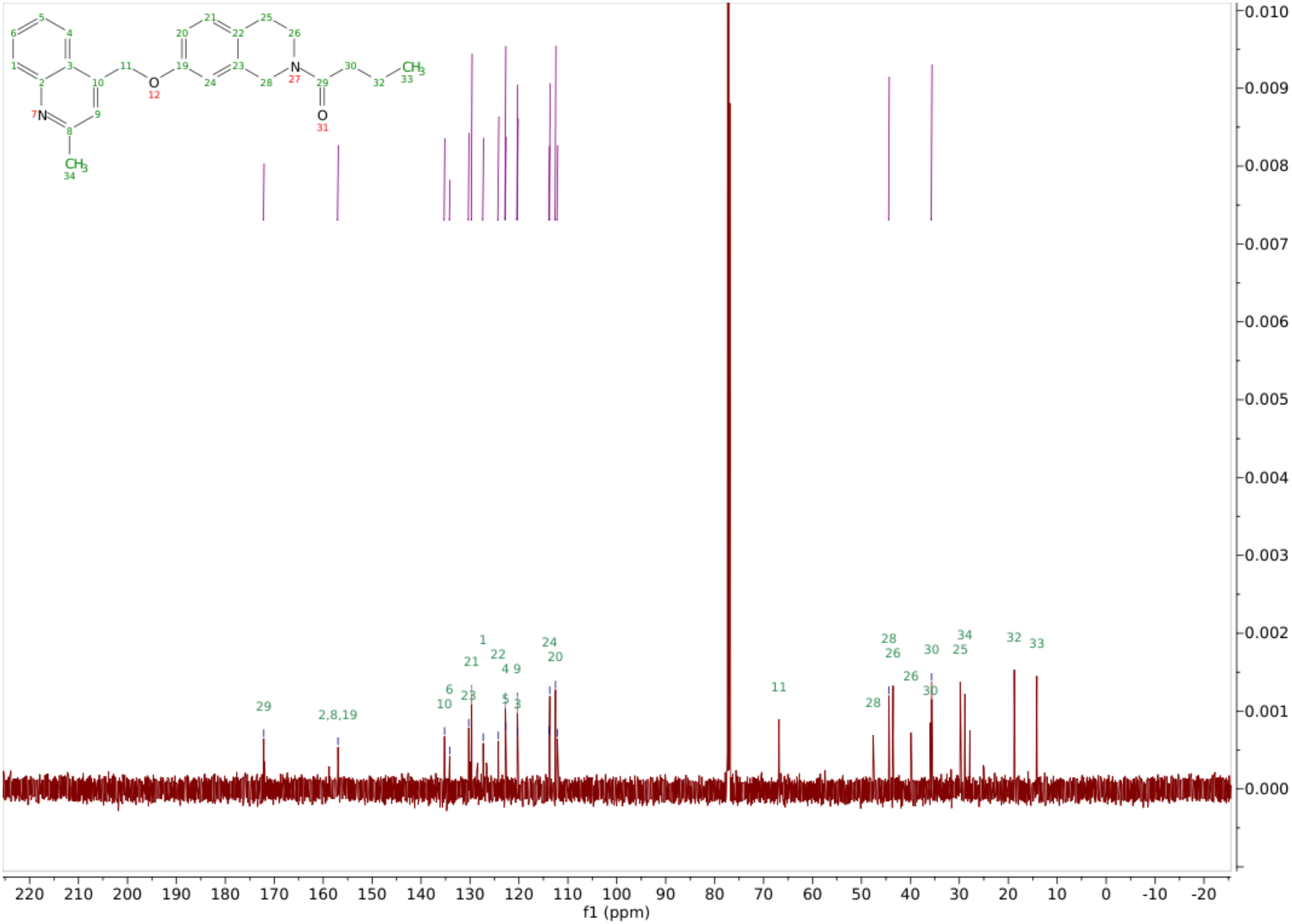
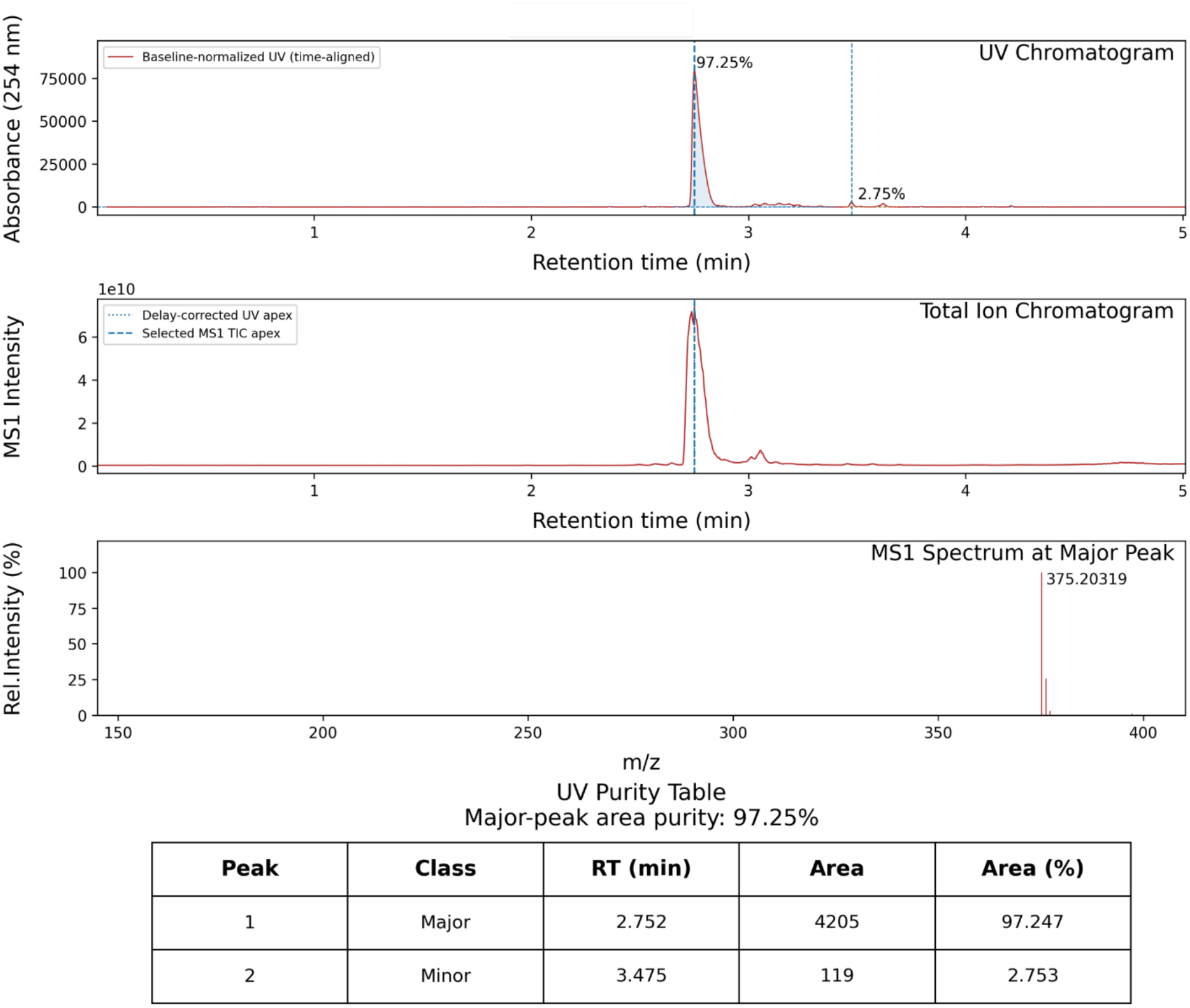

#### ASO3

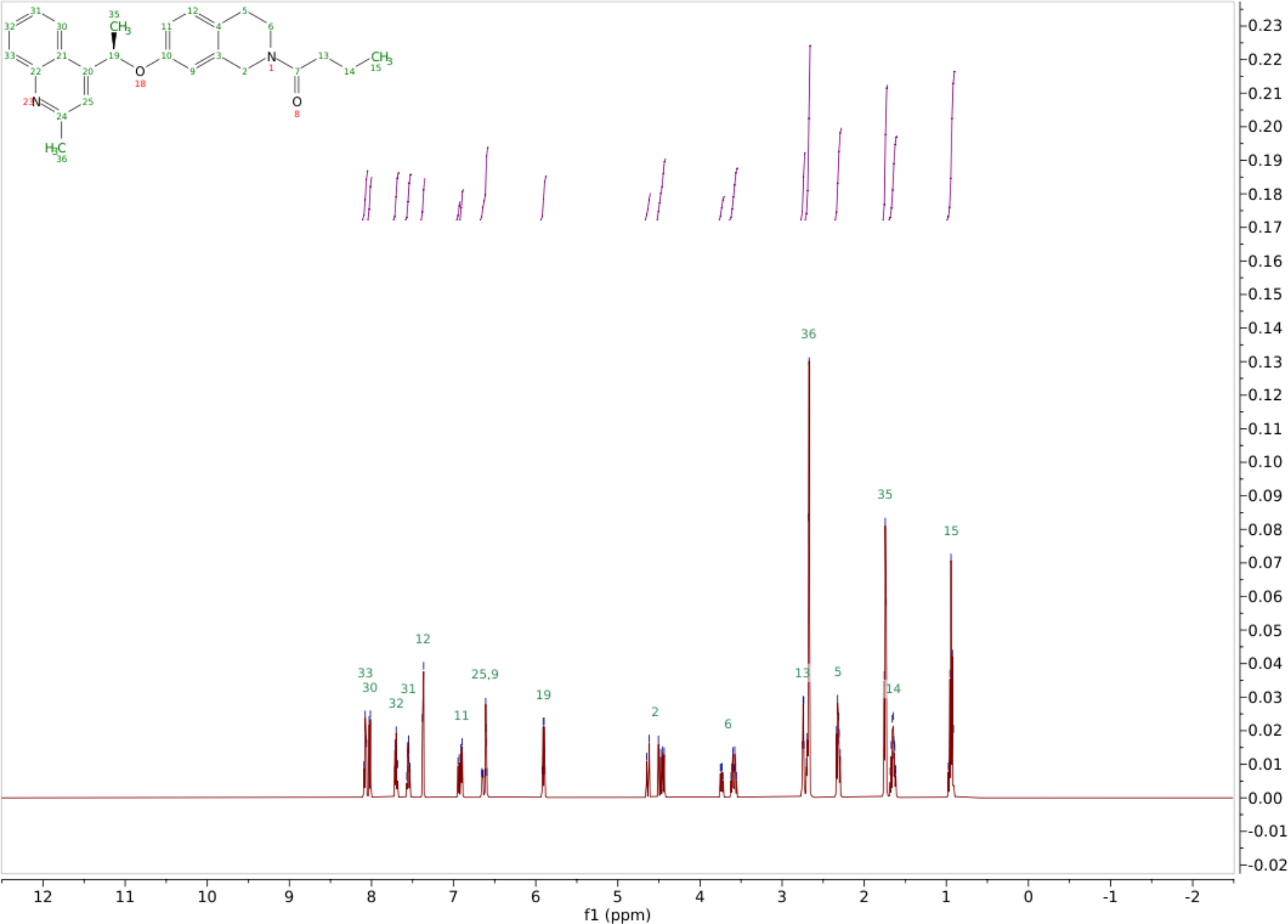
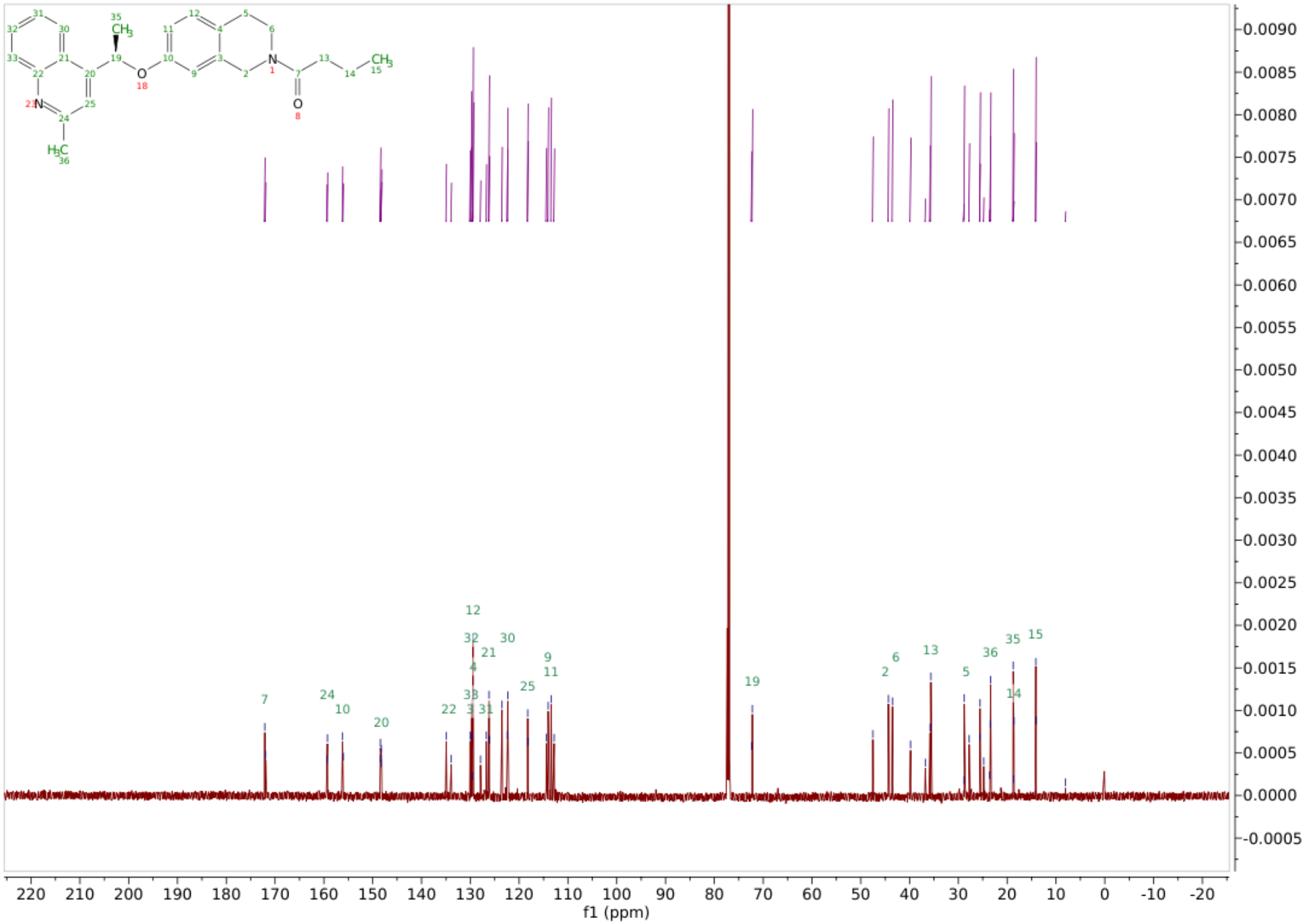
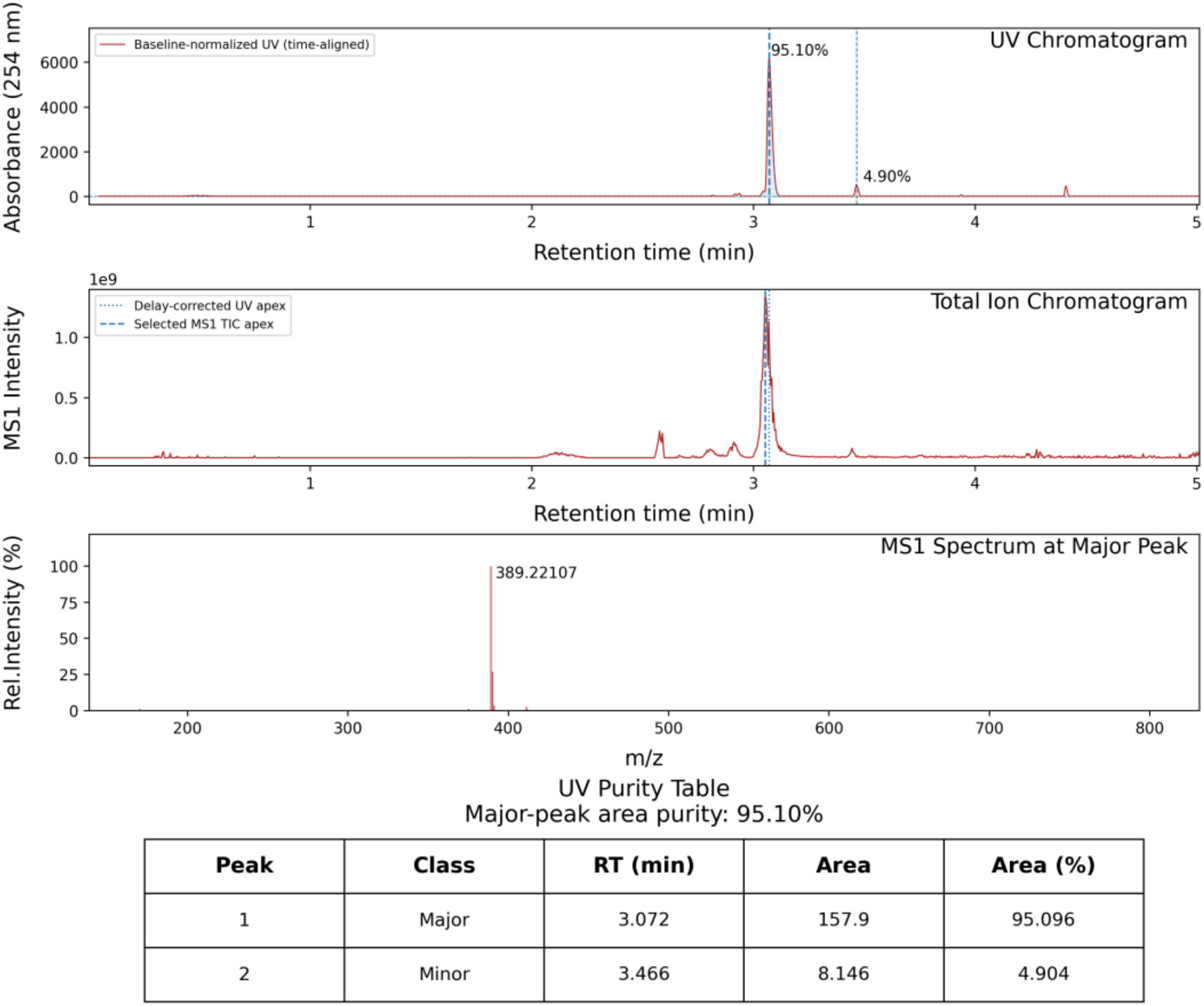

#### ASO48 (WOX-1-82)

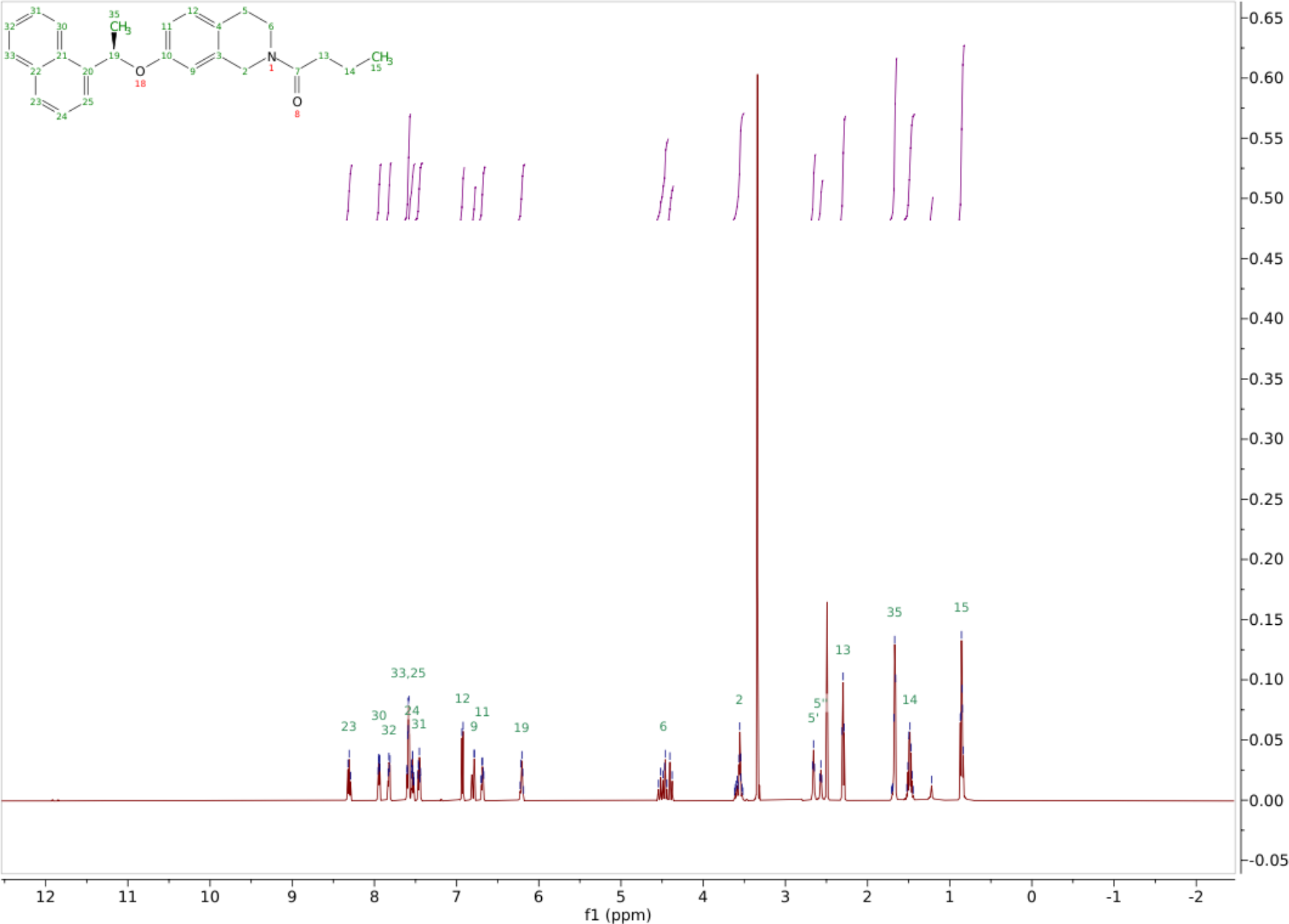
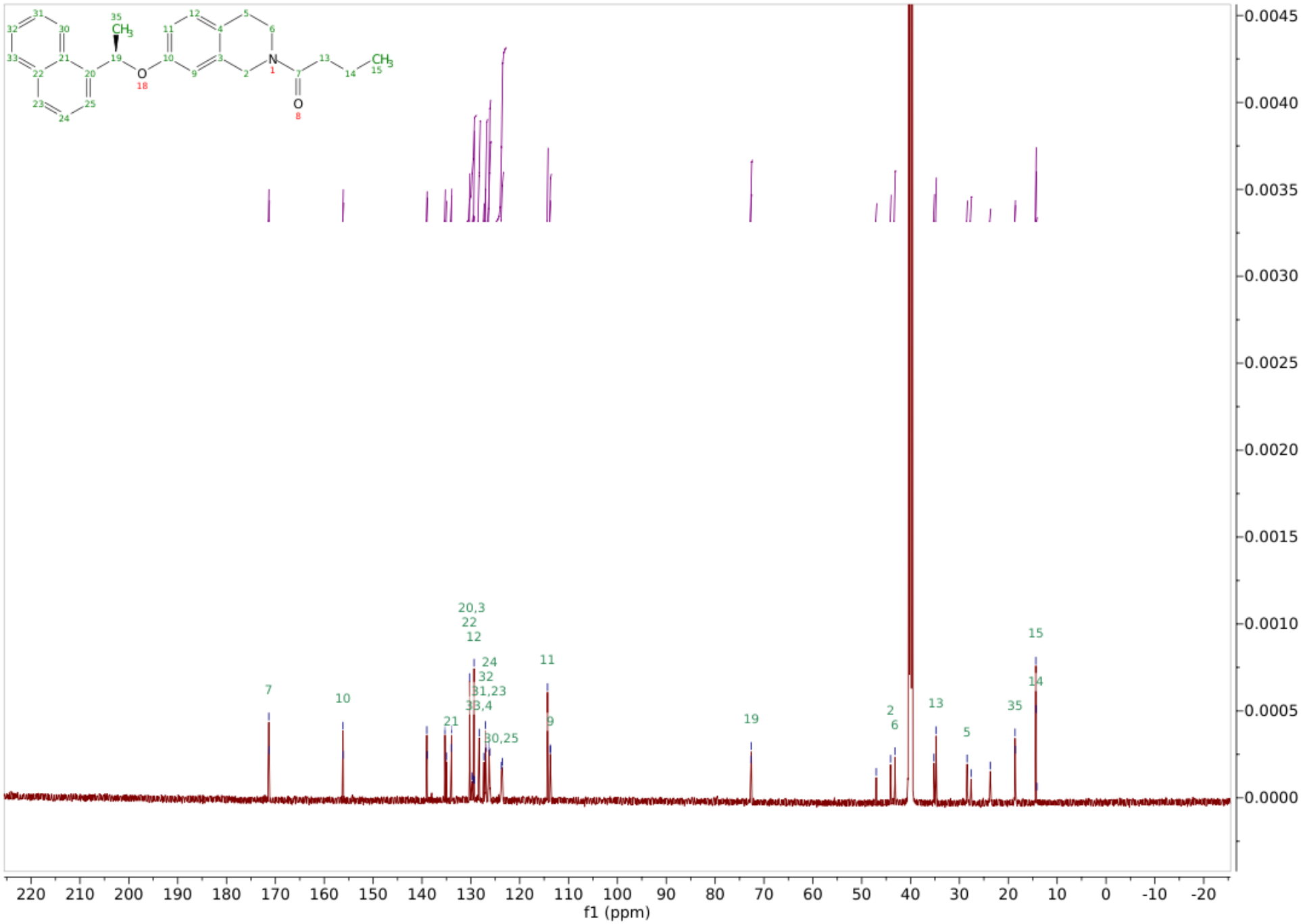
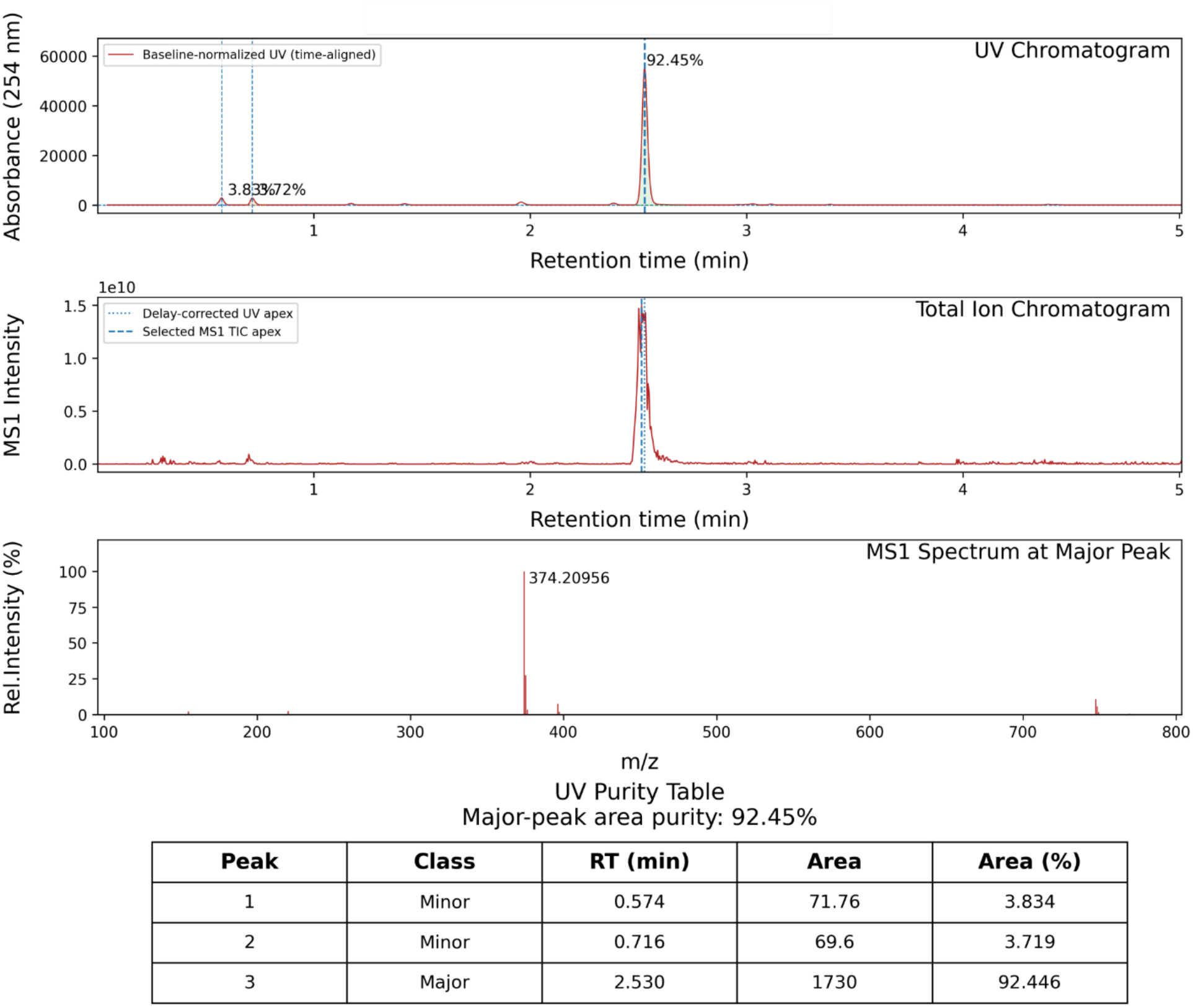

#### ASO49 (WOX-1-85)

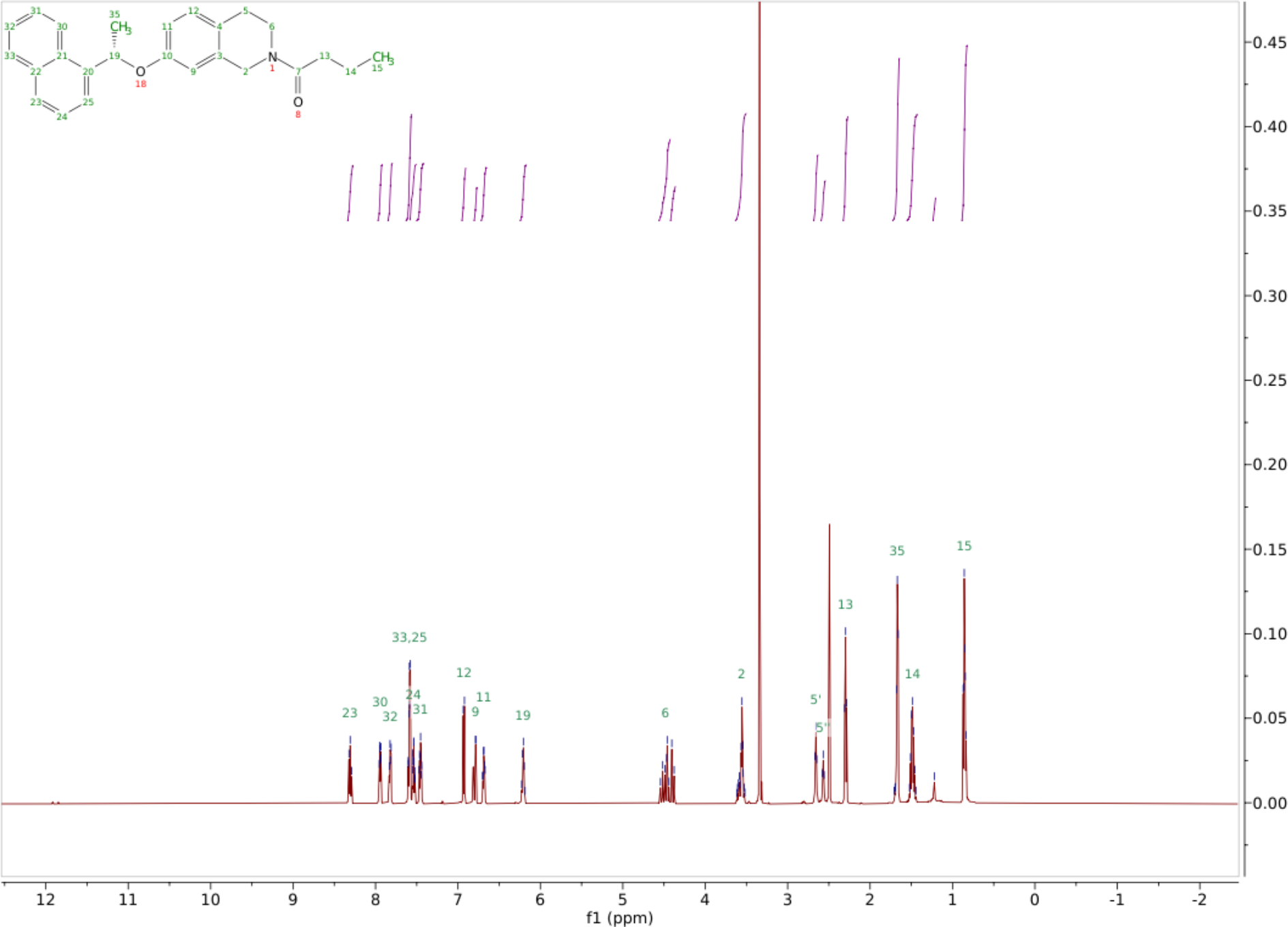
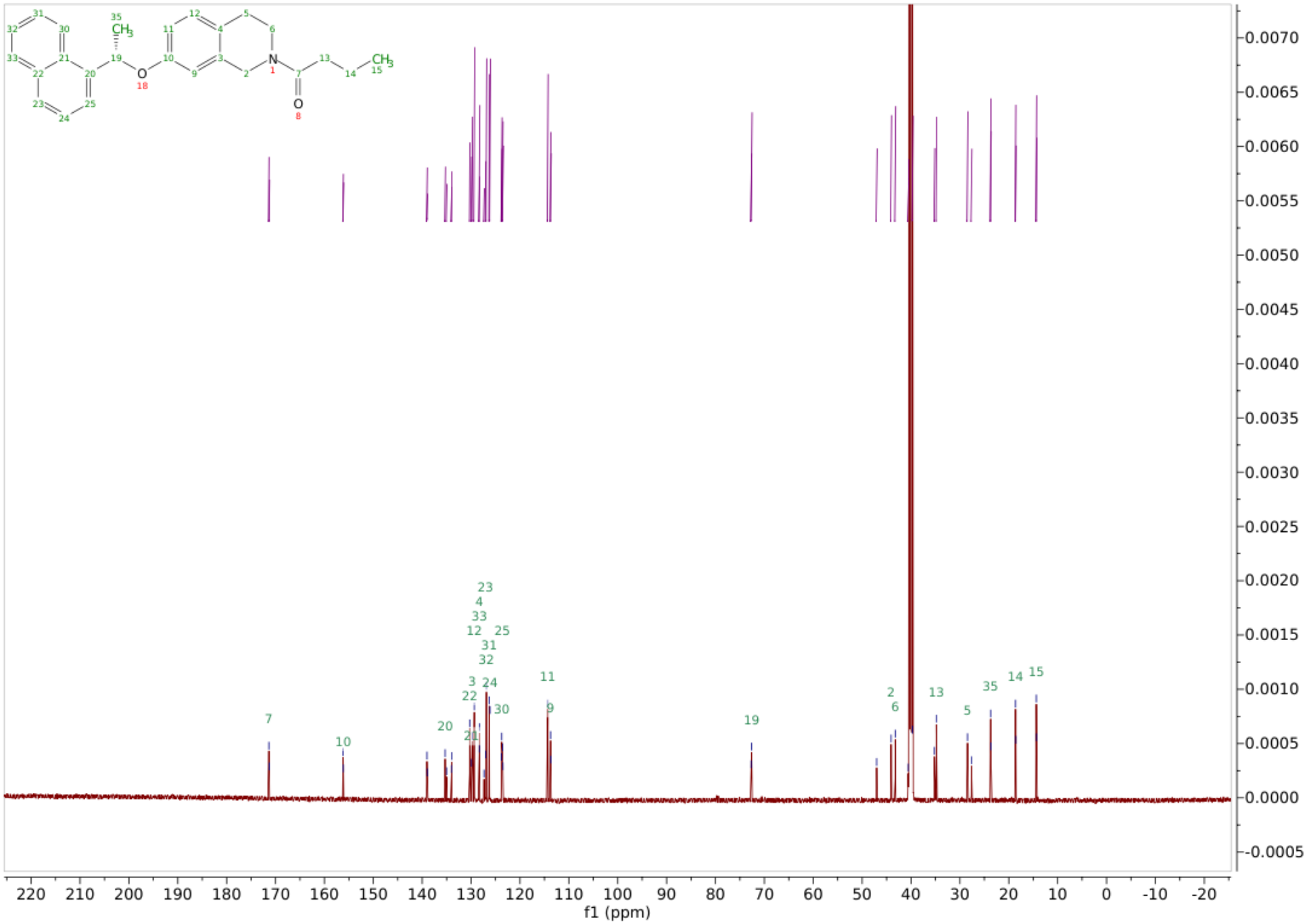
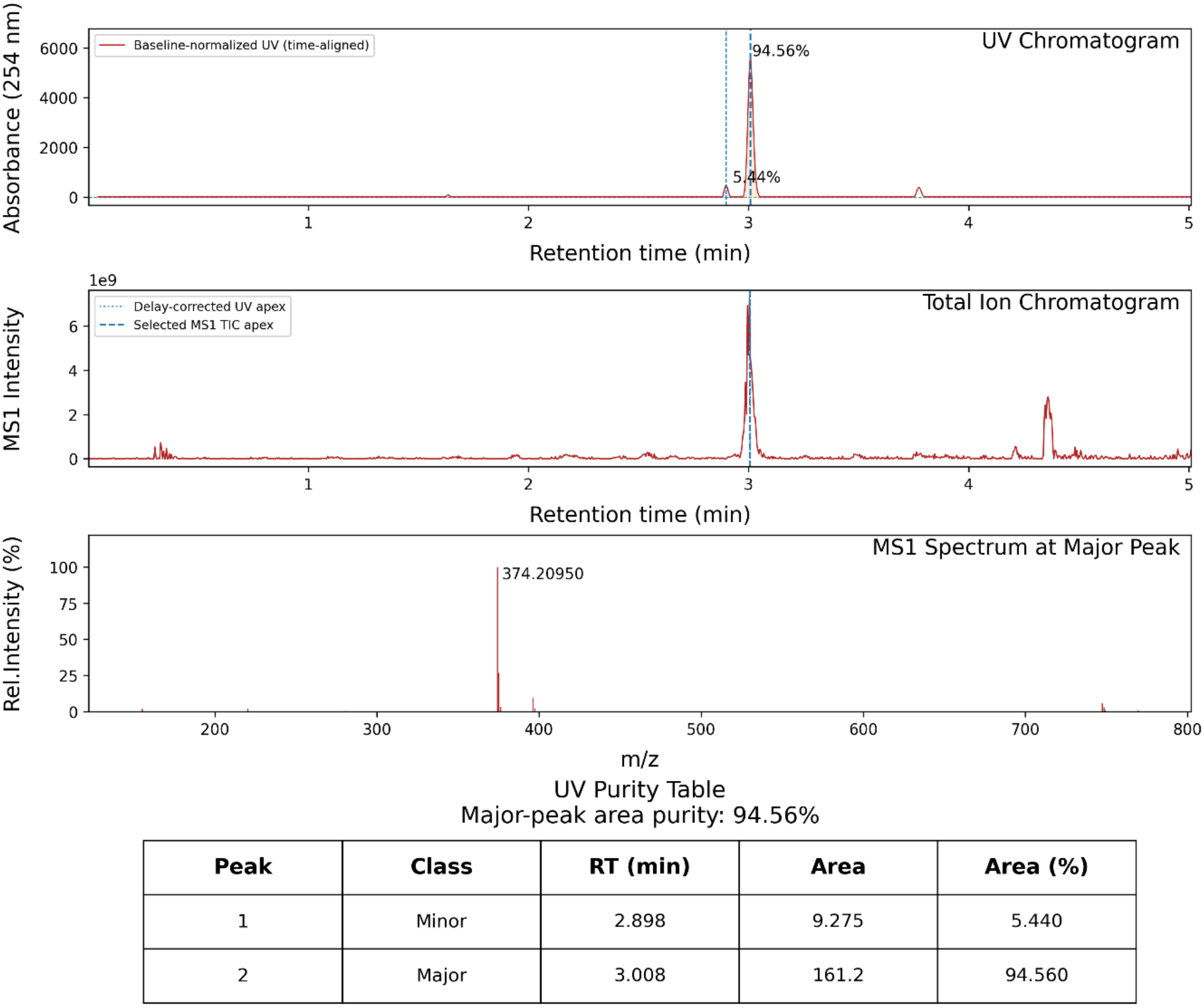

## Supplementary Tables

**Supplementary Table 1: OXA1L allelic-state distributions across cancer types and sequencing-based quantification of the 4S and 5S alleles.** The workbook contains three worksheets. **(1) TCGA cancer type:** Distribution of *OXA1L* allelic states across TCGA cancer types, reporting the fraction and number of samples assigned to each allelic state. **(2) Disease type:** Distribution of *OXA1L* allelic states across histologically defined disease categories, reporting the corresponding sample fractions and counts. Allelic states are represented by the number of copies assigned to each allele (4S+5S). **(3) Sequencing read counts:** Read-level quantification of the *OXA1L* S419 polymorphic repeat in tumor and matched normal samples, including reads supporting the 4S (WT) and 5S (ALT) alleles, total informative reads, and the 5S allele fraction. Additional columns report reads excluded or classified during sequence analysis, including reads that do not span the polymorphic locus, ambiguous repeat assignments, alternative repeat lengths, low mapping quality, duplicate reads, secondary or supplementary alignments, unmapped reads, total reads examined, and BAM file access errors.

**Supplementary Table 2: Population frequencies, genetic annotations, and structural interactions of OXA1L variants.** The workbook contains four worksheets. (1) OXA1L variants: Comprehensive annotations of genetic variants in OXA1L obtained from the Genome Aggregation Database (gnomAD v4), including genomic coordinates, variant identifiers, reference and alternative alleles, transcript-specific consequences, population allele frequencies, allele counts, homozygote counts, variant quality filters, computational pathogenicity predictions, and available ClinVar classifications. (2) OXA1L druggable variants: Subset of OXA1L variants located within the predicted druggable cleft at the OXA1L–mitoribosome interface, restricted to variants with population allele frequencies greater than 0.1%. (3) Molecular dynamics: Quantitative comparisons of the 4S and 5S OXA1L structural ensembles, including differences in hydrogen-bond occupancy (5S − 4S) between OXA1L and mitoribosomal residues and allele-dependent changes in interfacial distances (5S − 4S). Positive and negative hydrogen-bond occupancy differences indicate interactions favored in the 5S and 4S ensembles, respectively, whereas positive and negative distance differences indicate increased and decreased inter-residue separation in the 5S ensemble. (4) MD Differential HBond Geometry: Quantitative comparisons of hydrogen-bond geometry between the 4S and 5S OXA1L molecular dynamics ensembles, including allele-dependent differences in hydrogen-bond distances and angles at the OXA1L–mitoribosome interface. These analyses support the structural comparisons presented in Fig. 1f and Extended Data Fig. 1. Genomic coordinates are reported relative to the GRCh38 human reference genome.

**Supplementary Table 3: Structure–activity relationships, allele-selective activity, and cellular sensitivity of OXA1L-targeting compounds.** The workbook contains three worksheets. (1) Structure–activity relationships (SAR): Chemical structures and corresponding half-maximal inhibitory concentrations (IC₅₀) of ASO compounds, providing a comparative assessment of potency across the chemical series. (2) ASO2 cell line sensitivity: Half-maximal growth inhibitory concentrations (GC₅₀) of ASO2 across a panel of cancer cell lines, together with OXA1L allelic status and associated molecular characteristics used to evaluate relationships between compound sensitivity and OXA1L genotype. (3) ASO compound selectivity: Comparative cellular activity of ASO1–ASO4 across cancer cell line panels, providing an assessment of differences in compound potency and selectivity across distinct OXA1L allelic backgrounds.

**Supplementary Table 4: Chemoproteomic identification of OXA1L-targeting compounds and genomic characterization of acquired resistance.** The workbook contains six worksheets. (1) Comparative photolabeling: Quantitative mass spectrometry analysis of proteins enriched by the active photoreactive probe ASO1 relative to four inactive FFF probes in H460 cells (*OXA1L* 5S allele fraction = 0.77), using three biological replicates. (2) ASO1 concentration-dependent photolabeling: Quantitative mass spectrometry analysis of ASO1-labeled protein targets across concentrations ranging from 100 nM to 3 µM in H460 cells, using three biological replicates. (3) Competitive photolabeling: Quantitative mass spectrometry analysis of ASO1 (1 µM) photolabeling in the presence of active or inactive nonphotoreactive ASO analogues (10 or 25 µM) in H460 cells, using three biological replicates to assess target engagement and competitive displacement. (4) Resistance-associated somatic missense mutations: Curated set of somatic missense mutations identified by whole-genome sequencing (WGS) across 10 independently derived ASO1-resistant H460 clones relative to parental cells, including genomic coordinates, predicted functional consequences, and the number of resistant clones harboring each mutation. (5) Unfiltered resistance-associated mutations: Complete set of candidate somatic mutations identified by WGS across the 10 ASO1-resistant clones relative to parental cells, prior to filtering and prioritization. (6) Recurrent copy-number alterations in resistant clones: Genomic regions exhibiting recurrent copy-number alterations across ASO1-resistant H460 clones, identified by WGS relative to parental cells, including genomic coordinates and the distribution of alterations across resistant clones. (7) OXA1L allelic enrichment in resistant clones: Quantification of OXA1L 4S- and 5S-supporting sequencing reads from WGS alignments of nine ASO2-resistant H460 clones relative to parental H460 cells, including allele counts, 5S allele fractions, log₂ relative 4S enrichment, Fisher’s exact test P values, 95% confidence intervals, and Benjamini–Hochberg-adjusted P values. (8) OXA1L complementation construct sequences: Complete nucleotide sequences of the OXA1L 4S, 5S, V104A, R407R, 4SfSX, and 5SfSX complementation constructs used in functional studies, including synonymous modifications introduced to confer resistance to CRISPR–Cas9 targeting.

**Supplementary Table 5: Multi-omics characterization of OXA1L allelic states and proteomic and transcriptomic responses to ASO2 treatment.** The workbook contains ten worksheets. (1) Basal proteomic profiling: Comparative analysis of basal protein abundance across a panel of ten cancer cell lines expressing the 4S or 5S *OXA1L* allele, including correlations between protein abundance and ASO2 potency. (2) Basal transcriptomic profiling: Comparative analysis of basal gene expression across the same ten-cell-line panel, including correlations between transcript abundance and ASO2 potency. (3) Basal genomic profiling: Comparative analysis of genomic alterations across the ten-cell-line panel, including associations between genomic features, *OXA1L* allelic status, and ASO2 potency. (4) ASO2-induced proteomic changes in PC3 cells: Quantitative proteomic analysis of PC3 cells (*OXA1L* 4S/4S) following treatment with 100 nM ASO2 relative to DMSO controls, using three biological replicates. (5) ASO2-induced proteomic changes in H460 cells: Quantitative proteomic analysis of H460 cells following treatment with 100 nM ASO2 relative to DMSO controls, using three biological replicates. (6) ASO2-induced transcriptomic changes in PC3 cells: Differential gene expression analysis of PC3 cells (*OXA1L* 4S/4S) following treatment with 100 nM ASO2 relative to DMSO controls, using three biological replicates. (7) ASO2-induced transcriptomic changes in H460 cells: Differential gene expression analysis of H460 cells following treatment with 100 nM ASO2 relative to DMSO controls, using three biological replicates. (8) Dose-dependent proteomic responses to ASO2 and chloramphenicol: Quantitative proteomic analysis of H460 *OXA1L*-knockout cells complemented with either the 4S or 5S isoform following treatment with increasing concentrations of ASO2 or chloramphenicol. Data include protein abundance measurements and log₂ fold changes relative to the corresponding DMSO controls. (9) Dose-dependent changes in oxidative phosphorylation proteins: Analysis of proteins associated with oxidative phosphorylation (OXPHOS) complexes following ASO2 or chloramphenicol treatment in H460 *OXA1L*-knockout cells complemented with 4S or 5S OXA1L, including concentration-dependent changes in protein abundance and log₂ fold changes relative to DMSO controls. (10) Dose-dependent changes in OXA1L peptide abundance: Quantitative mass spectrometry analysis of OXA1L-derived peptides following ASO2 treatment in H460 *OXA1L*-knockout cells complemented with either 4S or 5S OXA1L, including concentration-dependent changes in peptide abundance and log₂ fold changes relative to DMSO controls.

**Supplementary Table 6: Multiple reaction monitoring transitions and data for stable isotope tracing of glutamine, uridine, and glucose metabolism.** The workbook contains six worksheets. (1) Multiple reaction monitoring (MRM) transitions used for LC–MS/MS quantification of metabolites and their isotopologues following labeling with ¹⁵N-glutamine. (2) MRM transitions used to quantify incorporation of isotopic labels from [2-¹³C,1,3-¹⁵N₂]uridine into downstream metabolites, enabling analysis of uridine utilization and pyrimidine salvage. (3) MRM transitions used to quantify ¹³C incorporation from uniformly labeled glucose into downstream metabolites. The worksheets provide the analytical transitions and associated mass spectrometry parameters used for targeted metabolite quantification and isotopic enrichment measurements. (4) ^15^N-glutamine isotope tracing: Relative isotopic abundance and labeling of nitrogen-containing metabolites following ^15^N-glutamine supplementation in cell lines expressing 4S or 5S OXA1L in the presence or absence of exogenous uridine. (5) ^13^C/^15^N isotope tracing: Relative isotopic abundance and labeling of pyrimidine metabolites following ^13^C/^15^N labeling in cell lines expressing 4S or 5S OXA1L. (6) Deoxyribonucleotide abundance: Individual replicate measurements of dATP, dGTP, dCTP, and dTTP abundance across *OXA1L* 4S- and 5S-expressing cell lines following treatment with ASO2 or vehicle control.

**Supplementary Table 7: Kaplan–Meier analysis of overall survival following anticancer treatment stratified by *OXA1L* allelic imbalance.** The workbook contains seven worksheets. (1) Drug family definitions: Classification of individual therapeutic agents into mechanistically defined drug families used for survival analyses, including compounds assigned to multiple families based on their pharmacological activities. (2) Drug family survival statistics: Kaplan–Meier log-rank comparisons of overall survival between patients with *OXA1L* 4S- and 5S-enriched tumors following treatment with individual drug families, including patient numbers, death events, log-rank P values, Benjamini–Hochberg-adjusted q values, and hazard ratios with 95% confidence intervals estimated using unadjusted Cox proportional hazards models. (3) Individual compound survival statistics: Corresponding Kaplan–Meier log-rank comparisons and Cox proportional hazards estimates for individual therapeutic compounds, including agents excluded from statistical testing because of insufficient patient numbers. (4) Uridine/cytidine drug family: Patient-level clinical, treatment, survival, and *OXA1L* allelic data underlying Kaplan–Meier analyses of uridine- and cytidine-related antimetabolites. (5) Platinum drug family: Corresponding patient-level data for platinum-based chemotherapeutic agents. (6) Methylating drug family: Corresponding patient-level data for triazene and methylating agents. (7) Taxanes drug family: Corresponding patient-level data for taxane-based chemotherapeutic agents. Notes: Hazard ratios (HRs) were estimated using unadjusted Cox proportional hazards models, with *OXA1L* 4S-enriched tumors as the reference group. HR > 1 indicates greater mortality hazard in patients with 5S-enriched tumors, whereas HR < 1 indicates greater mortality hazard in patients with 4S-enriched tumors. Statistical significance was assessed using two-sided log-rank tests, with Benjamini–Hochberg correction for multiple comparisons. Kaplan–Meier comparisons required at least five patients in each allelic group. Analyses not meeting eligibility criteria are indicated as FALSE, with corresponding statistics omitted. Missing HRs or confidence intervals indicate that reliable Cox model estimates could not be obtained. *OXA1L* allelic enrichment was defined by the difference in 5S allele fraction between matched tumor and normal samples (ΔAF), with ΔAF ≤ −0.10 classified as 4S-enriched, ΔAF ≥ 0.10 as 5S-enriched, and intermediate values classified as balanced.

## Notes

https://github.com/hanigan-lab/OXA1L-Collateral-Allelic-Imbalance_2026

https://www.ncbi.nlm.nih.gov/bioproject/?term=(PRJNA722279)

https://www.ncbi.nlm.nih.gov/bioproject/?term=(PRJNA847958)

https://massive.ucsd.edu/ProteoSAFe/dataset.jsp?task=4cc66a2b6ce342e798186dd97dade625

### Competing Interest Statement

T.H. is an inventor on a patent application related to allele-selective OXA1L inhibitors and their potential therapeutic applications. The remaining authors declare no competing interests.

